# QEFMeta: quantum evidence fusion for metagenomics, with guaranteed bounds and a circuit realisation

**DOI:** 10.64898/2026.12.20.775674

**Authors:** Tung Dang, Artem Lysenko, Tatsuhiko Tsunoda

**Author notes:** (A. Lysenko); (T. Tsunoda). https://mesm.bs.s.u-tokyo.ac.jp/Research_Eng.html (T. Tsunoda).

## Abstract

Metagenomic profilers assign many reads only to a genus or family, the lowest common ancestor (LCA) of the matching genomes, yet report species abundances without intervals. We propose QEFMeta (quantum evidence fusion for metagenomics), which treats each LCA assignment as a focal element in Dempster–Shafer theory and reports a belief–plausibility interval for each clade’s abundance. The interval provably contains the composition of the sequenced reads when every assignment contains the read’s true taxon; otherwise, its error is at most the mass of incorrect assignments. With one genus withheld from the reference, the intervals covered the whole profile in 0.98 of simulated replicates, whereas probabilistic intervals covered none. Between two classifiers’ whole profiles, the only admissible phase of quantum evidence theory reduces to Shafer discounting, and no profile-level rule gave narrower intervals than the sharper classifier. Encoded as quantum states over taxonomic leaves, however, nested assignments of one read overlap, and mass can then be moved by interference from the coarser to the finer assignment with the guarantee preserved. On 20 CAMI II benchmark samples profiled with Kraken 2 and Kaiju, intervals covered 0.90 of marine taxa, compared with 0.48 for the bootstrap. Over all marine reads, read-level fusion gave intervals 12.6 times narrower than Kraken 2, with errors within the bound; on reads that neither classifier misassigned, they were nine times narrower, without containment violations. In a simulated quantum circuit, the interference was detected from a few hundred measurement shots, and under device noise the intervals can become wider but remain valid.

## 1. Introduction

Shotgun metagenomic profilers classify sequencing reads against reference genomes. When a read matches several genomes equally well, it is assigned to their lowest common ancestor (LCA), often a genus or family instead of a species [1, 2]. To estimate species abundance, profilers then either redistribute these higher-level assignments using a model [3] or discard them. In both cases, the reported profile no longer distinguishes taxa supported by the assignments from taxa merely compatible with them. The problem is most serious for environmental samples, where incomplete databases cause reads from missing genomes to be assigned to related taxa. Uncertainty caused by such gaps in the reference cannot be captured by resampling reads. In the marine samples of the second Critical Assessment of Metagenome Interpretation (CAMI II) [4], for example, the reference contains the source strains of only 82.4% of reads (Section 5.1), and bootstrap intervals over reads had a per-taxon coverage of only 0.482, that is, they contained the true abundance of fewer than half of the taxa. In the strain-madness samples, whose source strains are all absent from the reference, their per-taxon coverage was 0.056 (Table 3, bootstrap row).

We propose quantum evidence fusion for metagenomics (QEFMeta), a method based on the correspondence between an LCA assignment and a focal element in Dempster–Shafer theory: both specify a set of candidate taxa without expressing a preference among its members [5, 6]. The read assignments of one classifier therefore define a mass function, whose belief and plausibility give lower and upper bounds on the relative abundance of each clade among the sequenced reads, provided that every assignment contains the true taxon of its read. This guarantee, proved in Section 3, does not require a probabilistic model of the data and holds at any sequencing depth. The width of each interval shows how much taxonomic uncertainty the classifier leaves unresolved. QEFMeta uses only the read assignments that standard classifiers such as Kraken 2 already report, and its cost is linear in the number of reads and in the size of the taxonomy (Algorithm 1). In synthetic communities with one genus withheld from the reference, the intervals, widened by a binomial sampling term, contained the whole profile in 98% of replicates, whereas the probabilistic intervals contained it in none. On the CAMI II marine samples, their per-taxon coverage was 0.900 (Table 3).

Classifiers that search different sequence representations, such as nucleotide *k*-mers and translated proteins, can resolve the same read at different taxonomic depths. Combining their assignments is an evidence fusion problem; the fused assignments may yield narrower abundance intervals than either classifier alone. Quantum evidence theory introduces a phase parameter that controls interference between evidence sources [7]. We examine how the effect of this parameter depends on the level at which fusion is performed. When two whole profiles are fused, the only phases that preserve the guarantee for every pair of profiles amount to discounting. Consequently, no such profile-level rule, quantum-inspired or not, can produce intervals narrower than those of the more informative source. At the read level, however, the two assignments of a read can be encoded as states over the leaves of the taxonomic tree, and the states of nested assignments then overlap. With this encoding, mass can be moved from the coarser assignment to the finer one without losing the guarantee, provided that both assignments contain the read’s true taxon. If some assignments exclude the true taxon, the true abundance of a clade can fall outside its interval by at most the total mass on those assignments. The same construction extends to a joint frame of taxa and gene families, in which statements about which gene families are present in which taxa can be made only at the read level.

We also implement the phase as a rotation in a simulated quantum circuit whose register indexes the leaves of the taxonomic tree, not the labels of the classifiers. We check that the circuit produces the intended interference with a coherence witness estimated from a few hundred measurement shots. By decoding each shot into the assignment of the corresponding read, we show that under device noise the intervals can become wider but still contain any composition that the noise-free intervals contain. All circuit quantities have closed-form classical expressions; we therefore claim no quantum computational speed-up.

The main contributions of this study are as follows.

- We formulate LCA classification as a Dempster multivalued mapping. This formulation gives a belief–plausibility interval for each clade, together with a containment guarantee and an error budget for incorrect assignments (Section 3).
- We show that the effect of the phase depends on the level at which it is applied. Between whole profiles, it can only discount evidence, whereas read by read, it can give intervals narrower than those of the sharper of the two classifiers (Section 4).
- We implement the read-level phase in a simulated quantum circuit, verify its coherence with a witness and prove that decoding preserves containment under device noise (Section 4.5).
- We evaluate these claims on synthetic communities and on 20 CAMI II samples profiled with Kraken 2 [1] and Kaiju [2], using databases rebuilt to match the challenge taxonomy (Sections 5 and 6).

In our experiments, over all reads of the ten marine samples, read-level fusion gave intervals 12.6 times narrower than those of Kraken 2, the sharper classifier, and all containment violations were within the measured error budget. On the 46.9% of reads that neither classifier misassigned, the intervals were nine times narrower, with no containment violation at any clade.

Figure 1 summarises the approach. Section 2 reviews belief functions on structured frames, quantum evidence theory, the level of fusion and uncertainty in metagenomic profiling. Section 3 defines the evidential profile and its guarantee, and Section 4 examines the effect of the phase at each level of fusion, from whole profiles to single reads, and its implementation as a circuit. Section 5 describes the data and the competing methods, Section 6 reports the results, and Section 7 concludes.

**Figure 1:**
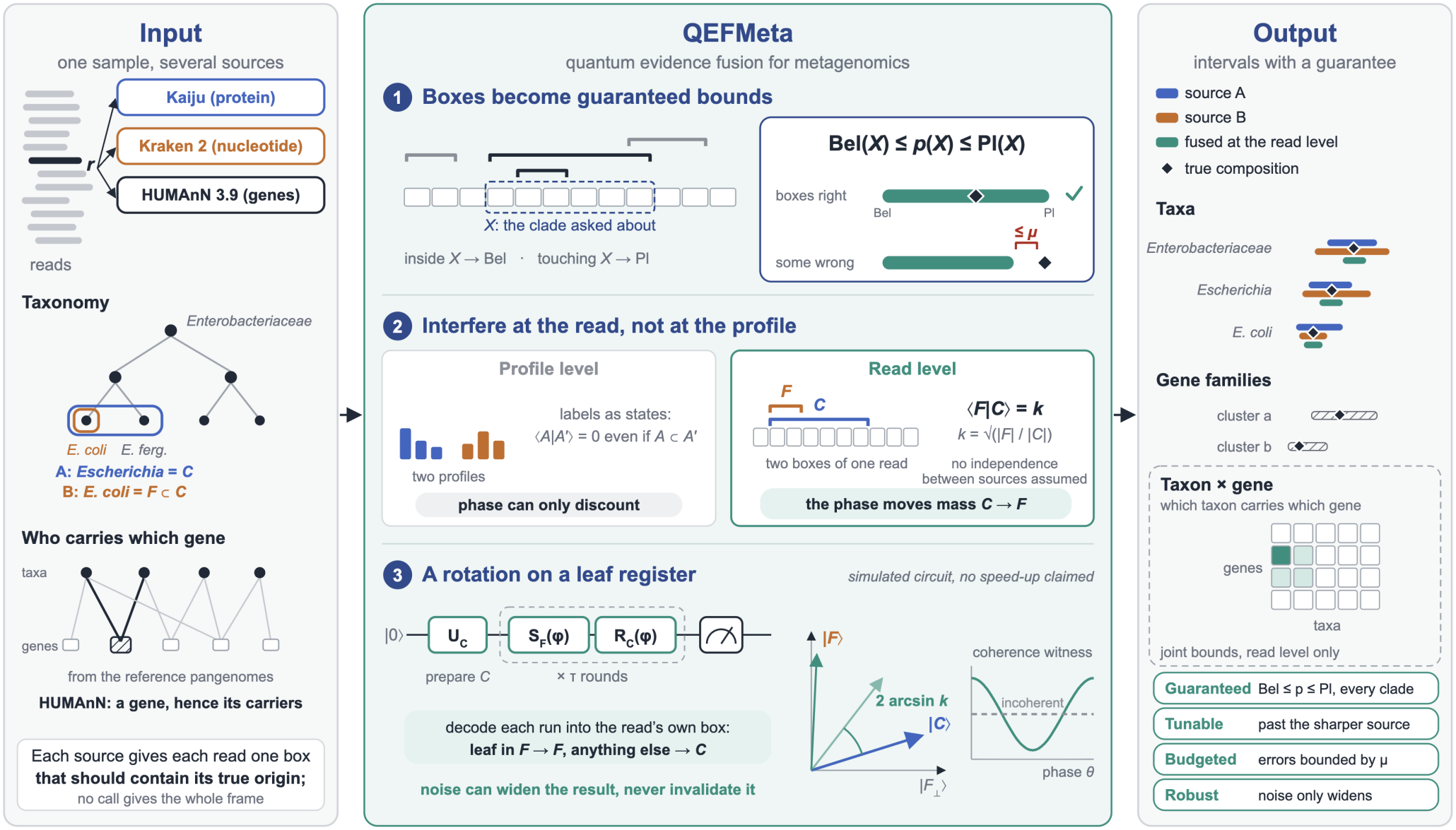
QEFMeta at a glance. Each source gives each read *r* a box, a clade that should contain the read’s true origin, or the whole frame when the source makes no call; a gene call names the taxa in which the gene is present. Sources *A* and *B* here give the coarse box *C* and the fine box *F* ⊂ *C*. **(1)** Boxes inside a clade *X* count towards Bel(*X*) and boxes that intersect it count towards Pl(*X*). The true share *p*(*X*) lies between the two when every box is right, and otherwise lies outside by at most µ, the mass on boxes that do not contain their read’s origin. **(2)** Encoded as states over leaves, two boxes of one read overlap by 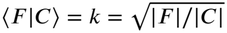, and a phase can therefore move mass from *C* to *F* . Encoded as labels, nested clades are orthogonal ( ⟨*A*|*A*′⟩ = 0), and between whole profiles the only admissible phase is discounting. **(3)** A simulated circuit prepares *C* (*U*_*C*_) and applies *τ* rounds of phase shifts about *F* and *C* (*S*_*F*_ (φ), *R*_*C*_(φ)), each rotating the state by 2 arcsin *k* from |*C*⟩ towards |*F*⟩ ( |*F*_⊥_⟩ spans the other leaves). The coherence witness oscillates with the relative phase *θ* of a single step and is flat for an incoherent mixture. When each run is decoded into the read’s own box, the result can be widened by noise but remains valid.

## 2 Related work

### Belief functions on structured frames

Belief-function inference over a hierarchy of hypotheses goes back to Gordon and Shortliffe [8], who approximated Dempster’s rule on such frames. Shafer and Logan [9] later gave an exact procedure in near-linear time, and Shenoy and Shafer [10] stated general conditions for local computation of this kind, which laminar frames satisfy. Dempster’s rule assumes independent sources and, as Zadeh [11] showed, gives counterintuitive results under strong conflict. Yager [12] assigned the conflicting mass to the whole frame instead, and Denœux [13] derived the cautious conjunctive rule for sources that share evidence, such as two classifiers run on one sequencing library. The principle that a combination should not commit to more than the pooled evidence supports appears as the least commitment principle [14], in conjunctive combination [15] and in Walley’s natural extension [16]. Remark 1 gives the form used here, containment of a realised composition, which can be checked against ground truth. None of these works has a phase parameter.

### Quantum evidence theory and its circuits

Quantum evidence theory adds a phase to belief functions. Gao and Deng [17] encoded a basic probability assignment as a superposition over basis states indexed by the power set. Deng et al. [7] represented a mass function by the quantum states whose squared amplitudes lie in its credal set and combined two sources by adding amplitudes, which yields an interference term with an adjustable phase (Section 4.2). The phase has been learned from labelled data [18] or set from the uncertainty of the sources [19], and Dong et al. [20] proposed an axiomatic conflict index with a fusion rule based on it. Generalised quantum evidence theory [21] and Dempster–Shafer probabilities on lattices of subspaces [22] extend the framework further.

These constructions have been implemented as circuits that obtain belief functions from ancilla measurements [23] or combine sources with a variational linear solver [24]. In the most complete treatment that we know of, Zhou et al. [25] covered credal fusion, product spaces and the generalised Bayesian theorem with gate counts, and concluded that the encoding does not in general save qubits and that its value is largely semantic. We share this view and follow their gate accounting. Their circuits index basis states by frame elements and combine two sources by a tensor product, whereas our circuit (Section 4.5) indexes taxonomic leaves and combines the two assignments of each read.

### Level of fusion

Whether a phase preserves containment of the realised composition has not, to our knowledge, been studied. In belief-function theory this criterion exists, but there is no phase. In quantum evidence theory, there is a phase, but belief is recovered by optimising over the credal set [7], and there is no external composition against which the phase could be checked. In both frameworks, the inputs are two mass functions, and a mass function does not record which assignment of one source is paired with which assignment of the other. In metagenomics, this information is available at the level of the read, and Section 4.4 defines the operator at that level.

### Uncertainty in metagenomic profiling

Metagenomic classifiers produce one assignment per read, yet most profilers report point abundances without intervals. Existing methods address reassignment and sampling: Bracken redistributes reads assigned above the species level with a Bayesian model [3], and bootstrap intervals are obtained by resampling reads. Section 6.2 compares these with Dirichlet posteriors and multiple imputation. Benchmarks, including the evaluation of Kraken 2 across reference databases [1] and the CAMI challenges [4], compare point estimates with known compositions and do not assess per-taxon bounds. To our knowledge, belief functions have not been applied to metagenomic profiling.

## 3. Evidential taxonomic profiling

In this section, we consider what can be said about the composition of a sample when many reads are assigned only to a genus or a higher clade. We show that the assignments of a single classifier already define a belief function whose intervals contain the true composition of the reads, provided that each assignment contains the read’s true taxon.

### Notation

We use the belief-function notation of Shafer [6]. On a finite frame Ω, a mass function *m* : 2^Ω^ →[0, 1] has *m*(∅) = 0 and total mass one, and subsets with positive mass are its focal elements. Belief and plausibility are Bel(*A*) = ∑_*B*⊆*A*_ *m*(*B*) and Pl(*A*) =∑_*B*∩*A*≠∅_ *m*(*B*), and the credal set *P*(*m*) = {*p* : Bel(*A*) ≤ *p*(*A*) ≤ Pl(*A*) ∀*A*} collects the distributions compatible with *m*. We use the semantics of Dempster [5]: *m* is induced by a multivalued mapping from a probability space of observations into 2^Ω^, and Bel and Pl are the lower and upper probabilities it induces [26]. Here the observations are reads and the mapping is the classifier.

### 3.1. The frame and the profile

Fix a versioned taxonomy and a target rank. Let *T* be the rooted tree formed by restricting the taxonomy to the taxa observed in the study and all of their ancestors. Let Ω denote the leaf set of *T*, with *n* = |Ω|, and write Γ(*v*) for the set of descendant leaves of a node *v*. The induced collection F = {Γ(*v*)} is laminar: for any two elements, one contains the other or they are disjoint. Hence F has at most 2*n* − 1 members, in contrast to the 2^*n*^ subsets of an unstructured frame. We contract every unary chain and sum the corresponding masses, because two nodes with the same leaf set would otherwise both receive mass in Eq. (1); Appendix A.1 gives the construction and the depth-first ordering of the leaves.

Let *R* be the set of reads in a sample, let *τ* be the unknown function mapping each read to its true source taxon, and let α be the classifier’s assignment.

#### Definition 1

(evidential profile). *The evidential profile of a sample is the mass function*

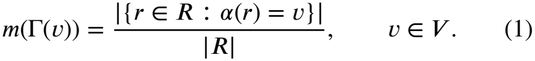

Each read thus contributes 1/ |*R*| to the clade it was assigned to: a single taxon, a higher clade, or the root Ω if it was not classified. No read is discarded and no mass is reallocated. The profile still depends on choices made before this step, namely the classifier’s confidence threshold (zero here; the intervals depend on it, Section 6.3), the versioned taxonomy and the reference database. Given a classifier run and a frame, however, Eq. (1) introduces no further parameter.

### 3.2. The guarantee

The guarantee rests on one property of LCA classifiers.

#### Definition 2

(LCA property). α *satisfies the LCA property with respect to τ if τ*(*r*) ∈ Γ(α(*r*)) *for every read r*.

This is the design contract of lowest-common-ancestor assignment, and it is expected to hold when the source genome is in the reference database. Under this property, the belief of a clade counts only reads that must come from it, and its plausibility counts every read that may come from it. The true proportion therefore lies between the two.

#### Proposition 1

(containment). *Write p*(*A*) *for the proportion of reads in R whose true source taxon lies in A. If* α *satisfies the LCA property, then for every A* ∈ F,

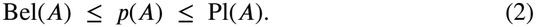

*Proof*. If Γ(α(*r*)) ⊆ *A* then *τ*(*r*) ∈ Γ(α(*r*)) ⊆ *A*, and hence every read counted by Bel(*A*) is counted by *p*(*A*). If *τ*(*r*) ∈ *A* then *τ*(*r*) ∈ Γ(α(*r*)) ∩ *A*; hence Γ(α(*r*)) meets *A* and *r* is counted by Pl(*A*).

The argument is elementary and follows from the lower and upper probabilities of Dempster [5] and the characterisation of random sets by measurable selections [26]. The novelty is the identification: the guarantee is implicit in Kraken 2, and in any LCA classifier, but has not been extracted before. The width Pl(*A*) − Bel(*A*) of a clade is the fraction of reads assigned to its ancestors, that is, reads placed in a larger clade without being resolved to it. Both endpoints are computed in *O*(*n*) by tree traversal (Appendix A.3).

Proposition 1 is deterministic and concerns the composition of the sequenced reads, not that of the underlying community. Sampling error from finite sequencing depth is therefore treated separately. We widen the endpoints by a binomial half-width at level 1 − *δ*,

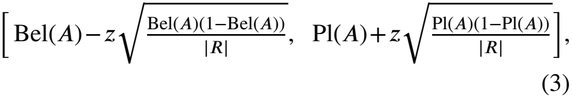

which gives a composite interval that is deterministic in its assignment component and probabilistic in its sampling component. Section 6 states which of the two compositions each containment figure refers to. Converting read proportions to organism abundances requires genome-length and copy-number corrections, applied to both endpoints.

In practice, LCA classifiers do not always satisfy the property. Against complete databases, Kraken 2 violates it for 0.016%–0.207% of reads, mainly *E. coli* reads assigned to *Shigella*. By Proposition 6 in Section 4.4, the resulting error is at most the mass of assignments in the wrong lineage, and Appendix A.2 discusses an interval widened for a given violation rate. We report the raw [Bel, Pl] of Proposition 1 throughout, with Bracken’s estimate as the point estimate; Appendix A.3 states the condition under which that estimate lies inside the interval and what we checked. In Section 4 we ask whether adding a second classifier gives narrower intervals without losing the guarantee.

## 4. Quantum interference in metagenomic evidence fusion

Two classifiers applied to one sequencing library assign the same reads, and their outputs are therefore not distinct evidence (Section 5.1). Dempster’s rule treats them as distinct and broke containment in 87.0% of trials, whereas Yager’s and the cautious rules preserved it (Section 6.3). Proposition 1 places the realised composition in both sources’ credal sets and thus in their intersection, which gives a criterion against which any fusion rule can be tested.

### Remark 1

(admissibility criterion). *F* preserves containment if *P*(*m*_1_) ∩ *P*(*m*_2_) ⊆ *P*(*F* (*m*_1_, *m*_2_)). This accords with least commitment [14], conjunctive pooling [15], and Walley’s requirement that fusion not exceed the natural extension of pooled assessments [16].

Quantum evidence theory adds probability amplitudes instead of masses. The squared result contains an interference term whose phase controls how strongly shared support is reinforced [7]. This section addresses three questions: (i) whether the phase can narrow the fused interval when two whole profiles are combined, (ii) whether it can do so when the two assignments of each read are combined, and (iii) whether a quantum circuit can implement it without loss of the guarantee. For (i), we show that an admissible phase only discounts evidence (Sections 4.1–4.3). For (ii), the interval becomes narrower, and containment is preserved when both assignments contain the read’s true taxon (Section 4.4). For (iii), decoding each measurement into one of the read’s two assignments preserves containment under any device noise (Section 4.5).

### 4.1. The quantum interference term

Masses are non-negative and additive. They can weight two sources but cannot express reinforcement or cancellation. Amplitudes have a magnitude and a phase, and adding them before squaring produces a cross term that has no counterpart in mass formalisms. We encode *m*_*j*_ by 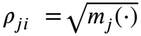, and the only additional modelling choice is then the phase difference *θ*_1*i*_ − *θ*_2*i*_ (Appendix B.1). Two inputs with amplitudes *ρ*_1*i*_, *ρ*_2*i*_ and phases *θ*_1*i*_, *θ*_2*i*_ combine as

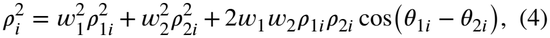

where the third term is the interference term.

Because a classifier reports one clade per read, *i* indexes focal elements and 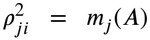. The numerator vanishes wherever both sources assign zero mass, and the fused function therefore stays in F, where Bel and Pl are defined; with 18 leaves, only 20 of the 2^18^ subsets are clades. Deng et al. [7] let the amplitudes range over the credal set, which requires an optimisation for each proposition. Proposition 1 instead fixes one realised composition, and we use the masses directly. With 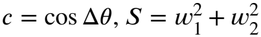 and *T* = 2*w*_1_*w*_2_, this gives the operator analysed in the rest of this section,

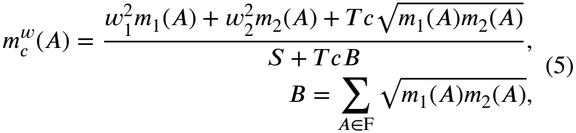

where *B* is the Bhattacharyya coefficient [27], equal to one when the two sources agree everywhere. At *c* = 0 the operator is the weighted evidential average. Using one point of the credal set, instead of optimising over it, removes the guarantee that every phase is safe, and the admissible phases must therefore be derived (Section 4.2).

Each *m*_*j*_(*A*) is an aggregate: the fraction of reads that source *j* assigns to clade *A*. Both profiles are computed over the same reads, but the sums do not record which assignment of source 2 belongs with which assignment of source 1 on each read. The interference term therefore couples two summaries from which this pairing has been removed. Section 6.3 shows that the pairing matters. When it is randomly permuted with both profiles held fixed, Eq. (5) and the quantum conflict index of Dong et al. [20] are unchanged, whereas read-level conflict rises from 0.0006 to 0.8353 and the pair-level interval becomes 247 to 497 times wider (Figure 3). Section 4.4 therefore works at the level at which the pairing still exists.

### 4.2. The admissible region of quantum interference

We determine which phases preserve containment when two whole profiles are fused. Allowing the phase to depend on the focal element extends Eq. (5) to

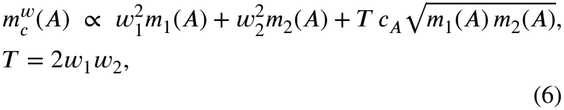

indexed by a schedule *c* : *A* ↦ *c*_*A*_ ∈ [−1, 1]. The uniform choice *c*_*A*_ ≡ *c* recovers Eq. (5). Let 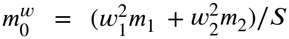 be the weighted average at *c* ≡ 0. At *c* =1 the numerator becomes 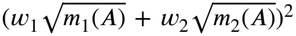, and before normalisation the family therefore interpolates linearly between the weighted arithmetic mean and the order-1/2 (Hellinger-type) mean associated with *B*. The form is classical; the quantum construction identifies *c* as the cosine of a physical phase, which Section 4.5 implements. The family is idempotent: identical sources give *B* = 1 and are returned unchanged at every uniform phase [7], and shared evidence is therefore not counted twice, as it is under Dempster’s rule. A positive phase moves mass towards focal elements on which the sources agree more than on average, and does not inflate all masses (Appendix B.3).

#### Lemma 1

(linearity; standard). Bel *and* Pl *are linear in m. Therefore, if m*_1_ *and m*_2_ *satisfy Proposition 1 for p, then so does any convex combination of them, and for any weighting*,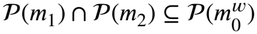

This follows directly from the definitions [6, 16]; we use it below and in Section 4.4. The next result shows that, across all pairs of valid sources, a safe schedule can have a non-zero phase only on the whole frame Ω, where it acts as Shafer discounting. It holds on non-degenerate frames (Definition 5 in Appendix B.2), which include every frame in this paper.

#### Proposition 2

(admissible phase schedules). *On a non-degenerate laminar frame and for any weighting* (*w*_1_, *w*_2_), *the family (6) satisfies Proposition 1 for every pair of sources that satisfies it iff c*_*A*_ = 0 *for every proper clade A and c*_Ω_ ≥ 0. *In that case the admissible members are exactly*

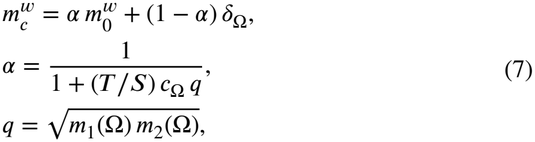

*i*.*e*., *Shafer discounting [6] of the weighted average at rate* 1 − α.

*A proof is provided in Appendix B*.*2*.

Interference on the vacuous proposition Ω is therefore Shafer discounting under another name, with *c*_Ω_ the reliability assigned to the sources and Eq. (7) the conversion. A safe schedule thus has one effective degree of freedom, and searching over schedules gives nothing beyond tuning a single scalar. For the uniform phase of Eq. (5), the result is sharper.

#### Corollary 1

(rigidity). *On a non-degenerate laminar frame, and for every weighting, a uniform phase c preserves containment for every pair of sources that satisfies it if and only if c* = 0.

*A proof is provided in Appendix B*.*2*.

Corollary 1 concerns all valid pairs at once. For a given pair, the admissible phases form an interval with a closed form. 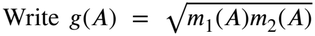 and, for each proper clade *X, G*(*X*) = ∑_*A*⊆*X*_ *g*(*A*) and *H*(*X*) = ∑_*A*∩*X*≠∅_ *g*(*A*).

#### Proposition 3

(the admissible interval of a pair). *Fix a pair and a weighting, and a uniform phase c* ∈ [−1, 1] *with S* + *T cB* > 0. (i) *The fused function satisfies Proposition 1 exactly when, for every proper clade X*,

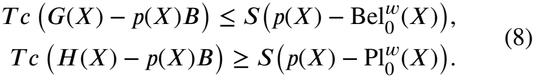

*Each constraint is a half-line in c, and the admissible phases therefore form an interval* [*c*_lo_, *c*_hi_] *whose endpoints are the extreme ratios of the two sides, and it contains* 0 *whenever both sources satisfy containment*.

(ii) *If both sources satisfy the LCA property, replacing p*(*X*) *by L*(*X*) = max_*i*_ Bel_*i*_(*X*) *in the first constraint and by U*(*X*) = min_*i*_ Pl_*i*_(*X*) *in the second gives a sub-interval* [*ĉ*_lo_, *ĉ*_hi_] ∋ 0 *that is computable from the two sources alone*.

*A proof is provided in Appendix B*.*2*.

The endpoints of [*c*_lo_, *c*_hi_] depend on where the shared evidence of the two sources lies in the taxonomy, not only on their global similarity *B*, and the clade at which an endpoint is attained identifies where the sources conflict most. Part (ii) needs only the two profiles and therefore gives an admissible range of phases for samples without ground truth. Supplementary Material Section S2.2 converts this range into an angular window, and Appendix B.2 treats sources that share no proper clade, for which every constructive phase is admissible (Corollary 4).

Deng et al. [7] take |Δ*θ*| = 0, which in their parameterisation gives maximal mutual support; the classical evidential average corresponds to *π*/2. Because their framework recovers belief by optimising over the credal set, there is no external composition to violate, and maximal support is a deliberate fusion choice. With a realised composition and a laminar frame, *π*/2, their classical reference, is the only uniform phase that is valid for all pairs, and Proposition 3 bounds how far a given pair may deviate from it.

### 4.3. Width limits of profile-level fusion

An admissible phase may still fail to narrow the interval. We give two limits that can be computed from the input profiles before any sweep. On a joint frame of taxa and gene families, the first limit is absolute.

#### Remark 2.

Each profile in (6) assigns mass only to focal elements already present in the sources, because its numerator is zero wherever both *m*_1_ and *m*_2_ are zero. On a joint taxonomic and functional frame (Taxon × Gene), the inputs are cylinders over one coordinate (*X* × Ω_gene_ or Ω_taxon_ × *Y*). Both sources therefore assign zero mass to any specific rectangle *X* × *Y*, and 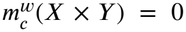 for all phases *c*. Statements such as “this read comes from taxon *X* and contains gene *Y*” are therefore outside the support of any profile-level fusion and can be obtained only by coupling at the level of reads (Section 4.4).

On a single laminar axis, the same property is useful, because fused mass is assigned only to clades (Section 4.1), and the remaining limit is quantitative: how far the phase can move the interval endpoints.

#### Proposition 4

(width law). *At equal weights, let* 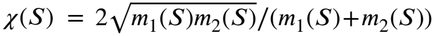 *be the agreement on focal element S and, for a proposition set 𝒜 on a laminar frame, n*(*S*) = #{*A* ∈ 𝒜 : *A* ⊊ *S*}. *The mean interval width of the family is*

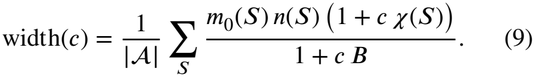

*It is monotone in c wherever* 1 + *cB* > 0, *and decreasing if and only if* 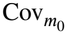(*n*, χ) < 0. *For c* ∈ [0, 1] *it falls below the narrower of the two source widths W*_min_ ≤ *W*_max_ *only if W*_max_/*W*_min_ < 1 + 2*B, and therefore never when one source is more than three times wider than the other*.

*A proof is provided in Appendix B*.*3*.

Proposition 4 needs neither ground truth nor a sweep and gives two screens. If one source is at least 1+2*B* times wider than the other, which always holds when it is more than three times wider, no constructive phase improves on the sharper source. For the remaining pairs, the sign of 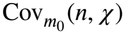 gives the direction in which the width decreases, and the monotonicity of the width in *c* provides a check on an implementation. The two propositions are used in reverse order: Proposition 4 is used to decide whether tuning the phase can narrow the interval, and Proposition 3 to decide how far the phase may go. Both are needed, because a narrower interval is not necessarily a valid one; Supplementary Material Section S2.3 gives pairs for which the width screen is favourable but the admissible margin is zero. Between whole profiles, therefore, a phase that is safe for all pairs reduces to discounting, and for a given pair its gain in width is limited by Proposition 4.

### 4.4. Quantum interference at the level of the read

Profile-level operators can move mass to the finer of two nested clades, but they cannot tell on which reads the refinement applies, because aggregation has removed the pairing (Section 4.1). The operator below couples the two assignments of each read before aggregation. It requires (i) discrete observations, not summaries; (ii) one bounding box per observation from each source, on a common frame; and (iii) a conservative fallback when the boxes disagree. Metagenomic profiling meets all three, as does any hierarchical classification with several classifiers applied to the same observations. Tools that use different taxonomies, such as Kraken 2 on NCBI and MetaPhlAn on GTDB, share neither leaves nor tree, and their outputs must first be mapped to a common frame. We present the construction on a laminar frame, where the fallback is canonical; it extends to a power set.

#### The classical endpoint

The simplest operator that meets these requirements has no phase.

##### Lemma 2

(read-level fusion). *Let α*_1_, …, *α*_*k*_ *assign the same read set, each satisfying the LCA property. Then* Γ(*r*) = ⋂_*j*_ Γ(α_*j*_(*r*)) *satisfies the LCA property, and Proposition 1 applies to the induced profile*.

*Proof*. *τ*(*r*) ∈ Γ(*α*_*j*_(*r*)) for all *j*, and it therefore lies in the (non-empty) intersection.

On a laminar frame, the intersection of two nested clades is the deeper one, and the operator runs in *O*( |*R*|). The proof only intersects sets, and dependence between the sources therefore reduces precision but not validity. The classical alternative is clade-wise interval intersection, *L* = max_*i*_ Bel_*i*_ and *U* = min_*i*_ Pl_*i*_ (Appendix A.4). Because it returns bounds instead of a mass function, no phase can be applied to it, and its guarantee requires both sources to satisfy the LCA property. Read-level intersection is all-or-nothing: it accepts every refinement, and a wrong refinement breaks containment where it applies. The phase below interpolates between this endpoint and the average of the two boxes.

#### The operator

Let read *r* have source boxes *A*(*r*) and *B*(*r*). Set

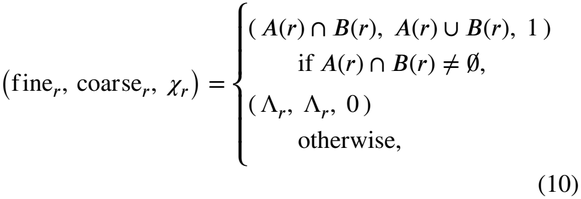

with Λ_*r*_ the smallest frame element containing *A*(*r*) ⋃ *B*(*r*), and fuse

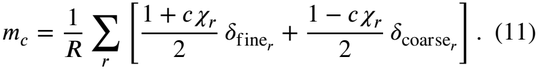

In the first case, the two boxes nest and the read’s mass is split between the finer and the coarser box. In the second, a conflicting read is reassigned to the lowest common ancestor of its two boxes. At *c* = 0 the result is the average of the two profiles, except on conflicting reads, and at *c* = 1 it is the read-level intersection of Lemma 2. Containment then holds along the whole path if one classifier satisfies the LCA property and the other is correct wherever it refines.

##### Proposition 5

(containment along the phase). *Suppose source 1 satisfies the LCA property of Definition 2, and that on every read where source 2’s box strictly refines source 1’s, it also contains the read’s true taxon. Then m*_*c*_ *satisfies Proposition 1 for every c* ∈ [−1, 1].

*A proof is provided in Appendix B*.*3*.

The hypothesis matters mainly at *c* = 1. If an over-confident classifier refines some reads wrongly, the coarse endpoint *c* = −1 remains valid, and the error at intermediate phases is bounded by Proposition 6 below. The phase therefore allows a gradual retreat from the sharpest rule, which a set intersection does not.

Real classifiers miss the true taxon on a few percent of reads, and we therefore also bound how much containment can fail. For a genome that is not in the reference, the most specific correct assignment may be an internal node. Let *p*_low_(*X*) be the fraction of reads whose truth lies within *X*, and *p*_high_(*X*) this fraction plus the reads whose truth lies strictly above *X*. For a read with truth *t*, a box *S* is in the wrong lineage if it is neither at, above nor below *t*.

##### Proposition 6

(error budget). *Suppose a profile is obtained by averaging per-read mass functions on clades, and let* µ *be the total mass assigned to boxes in the wrong lineage for their respective reads. Then every clade X satisfies*

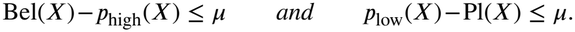

*A proof is provided in Appendix B*.*3*.

A box below an internal truth is an overcommitted call but does not contribute to *µ* or cause a violation; the same holds for an unclassified read, whose box is the root. Setting *µ* = 0 recovers Proposition 5. The bound replaces an all-or-nothing guarantee with a measurable error budget. Because it holds for any operator that processes reads individually, it allows the operators of Section 6.3 to be compared on data for which no method covers the whole profile.

##### Corollary 2

(conservative resolution of conflicts). *When c* = 0, *read-level fusion agrees with the profile average on each read unless the two boxes conflict. In that case, it assigns the read’s mass to their lowest common ancestor. Thus µ*_read_(0) ≤ *µ*_avg_, *and at c* = 0 *read-level fusion yields a width at least as large as that of the average*.

##### Algorithm 1

Pair-level interference fusion on a laminar frame

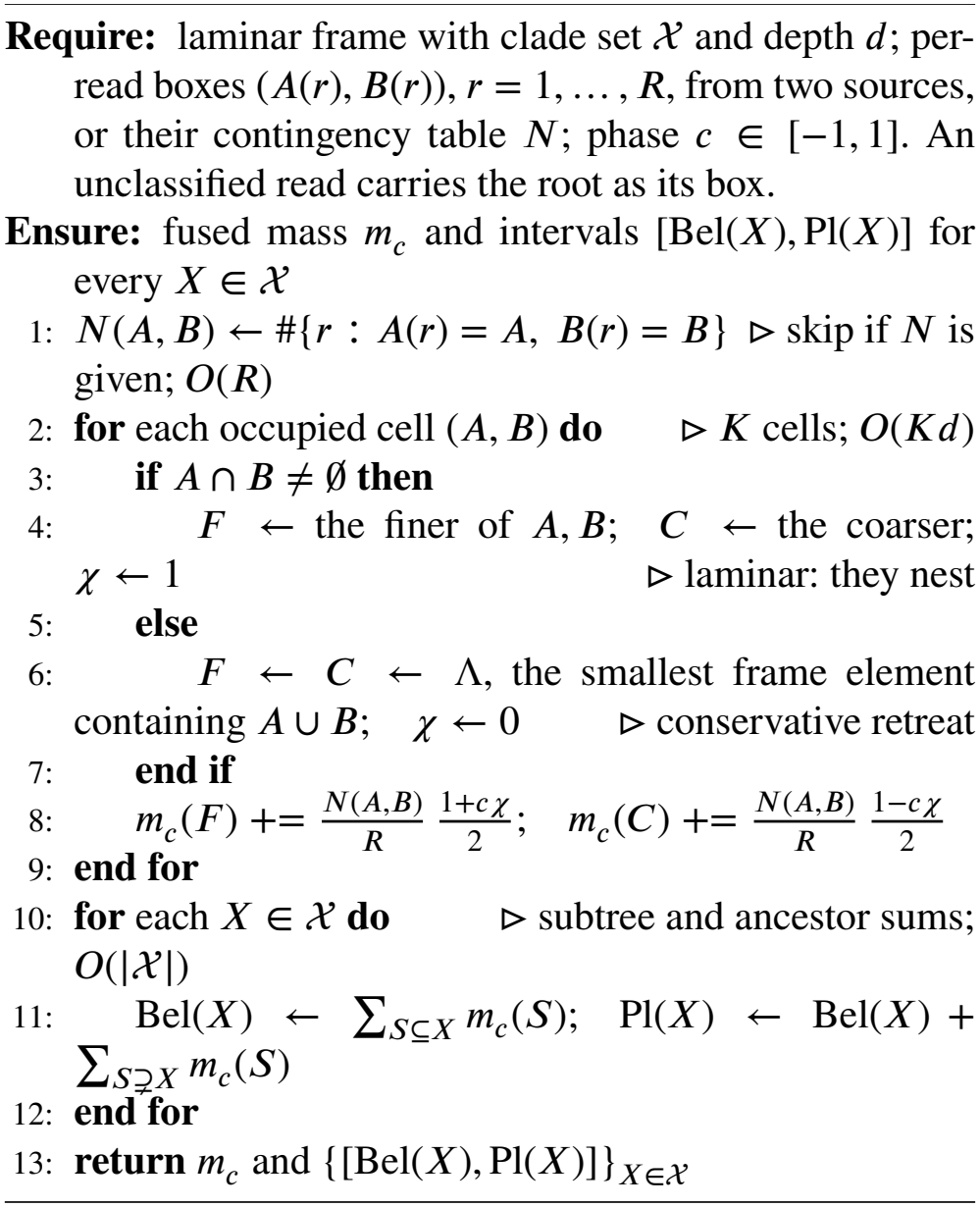

In practice, Eq. (10) uses each read only through its pair (*A*(*r*), *B*(*r*)), and fusion therefore needs only the contingency table *N*(*A, B*) = #{*r* : *A*(*r*) = *A, B*(*r*) = *B*}, not the reads themselves. Sites can exchange this table instead of per-read data.

Algorithm 1 runs in *O*(*R* + *Kd* + |*X*|), linear in the numbers of reads, occupied cells and clades. It neither optimises nor enumerates propositions, because on a laminar frame propositions are clades and belief is a subtree sum [9]. The quantum average combination rule of Deng et al. [7] instead optimises over credal sets for each proposition before applying Dempster’s rule, at a cost of *O*(*n*^3.5^*L*) ⋅ *O*(2^*n*^) + *O*(2^*N*^) for an *n*-element frame.

The phase *c* is an input to Algorithm 1. Under the hypothesis of Proposition 5, every *c* ∈ [−1, 1] is admissible and *c* = 1 is the sharpest. Unlike the profile-level range of Proposition 3(ii), this hypothesis cannot be checked without knowing the origin of each read, and the pair-level operator therefore has no truth-free certificate. In practice, *c* could be set from the violation rate of the refining classifier measured on mock communities. Algorithm 2 in Appendix B.4 implements any chosen *c* on a circuit.

### 4.5. Implementation on a quantum circuit

Calling the read-level phase interference makes two claims that the algebra alone does not establish: that the effect can be distinguished by measurement from a classical mixture of the two boxes, and that implementing it on a device leaves the guarantee intact. We address both with a register indexed by taxonomic leaves instead of clade labels.

In the amplitude encoding of quantum mass functions [7, 19], each focal element is a separate basis state,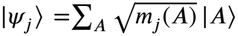. Multiplexing the two states with one control qubit, applying *R*_*Z*_(*θ*) to the control and recombining the branches with a Hadamard gives, after post-selection on the control,

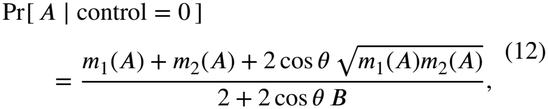

which is the profile-level family of Eq. (5) with a physical phase. By Corollary 1, this construction is limited to discounting on any device. The reason is that distinct clades are orthogonal states, ⟨*A*|*A*^′^⟩ = 0, whether they are nested or disjoint, and the masses are preserved but the set relations used by Eq. (10) are lost. Indexing the register by leaves restores them. If |*F*_*A*_⟩ is the uniform superposition over the leaves of *A*, then

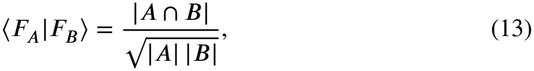

and the overlap is non-zero exactly when the boxes intersect; it equals 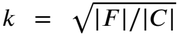 when a fine box *F* lies inside a coarse box *C*. With the depth-first indexing of Appendix A.1, each clade is a contiguous range of leaf indices that an interval comparator can mark. The element-qubit encodings of Zhou et al. [23, 25] also index individual elements but combine the two states by a tensor product, which treats the sources as distinct evidence; Section 6.4 compares the two choices.

#### One coherent step and a coherence witness

Interfering |*F*_fine_⟩ and |*F*_coarse_⟩ on the leaf register with one control qubit, as in Eq. (12), succeeds with probability 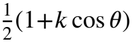. Conditional on success, the fine box has weight

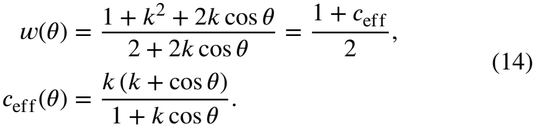

Here *θ* is the circuit phase, and *c* remains the evidential parameter. With Hadamards on either side of *R*_*Z*_(*θ*), the circuit is a Ramsey interferometer whose two arms correspond to the two boxes of one read [28]. One coherent step implements Eq. (11) with *c* = *c*_eff_, which equals *k* at *θ* = 0. Measuring |*F*_coarse_⟩ alone gives the fine box weight *k*^2^, and an incoherent mixture of the two states gives (1 + *k*^2^)/2 at every *θ*, whereas a coherent step at *θ* = 0 gives (1 + *k*)/2. Coherence can therefore be tested on the device from the fringe traced in *θ*.

##### Proposition 7

(coherence witness). *Let ρ be an arbitrary joint state of the control qubit and leaf register before R*_*Z*_(*θ*), *and write its blocks in the control basis as ρ*_*ij*_ = ⟨*i* | *ρ* | *j*⟩ . *Let P*_*F*_ *project onto the leaves in the fine box. The joint probability is then*

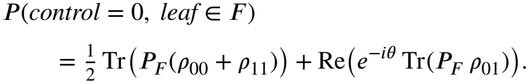

*The amplitude of the phase-dependent term is* |Tr(*P*_*F*_ *ρ*_01_)| ≤ ‖*ρ*_01_‖_1_ . *This amplitude vanishes whenever there is no coherence between the two branches (ρ*_01_ = 0*), regardless of the state within either branch. For the ideal circuit, it is k*/2.

*A proof is provided in Appendix B*.*4*.

A measured fringe shows that the two branches are coherent and bounds the coherence from below; no incoherent preparation produces it [29]. The witness tests the device; it does not exclude a classical computation of the fusion rule. In the ideal circuit, the joint probabilities at *θ* = 0 and *θ* = *π* differ by exactly *k*, which also checks that the intended boxes were prepared, and fewer than 200 shots per setting resolve this difference (Appendix B.4).

#### Amplification to the sharpest valid rule

Because |*F*_fine_⟩ lies inside the support of |*F*_coarse_⟩, the two states span an invariant plane in which 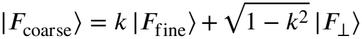 Each round of amplitude amplification rotates the state by 2 arcsin *k* in this plane, which gives

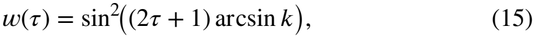

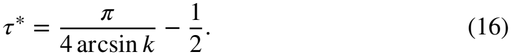

At *τ* = *τ*^*^ the weight is *w* = 1, and the operator is Eq. (11) at *c* = 1, the read-level intersection of Lemma 2. Rounding *τ*^*^ to an integer under- or overshoots the fine axis (for 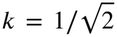, half the mass remains on the coarse box), and adjusting the phase of each round removes this error. With *J* = ⌈*τ*^*^⌉ rounds and phases chosen as in Appendix B.4, the weight reaches *w* = 1 exactly for every *k* [30], and any *w* ∈ [*k*^2^, 1] can be reached [31]. Taking *w* = (1 + *c*)/2, the circuit therefore implements Eq. (11) for every *c* ≥ 2*k*^2^ − 1, which is the pair-level family and not only its endpoint. The phases follow exactly from *k* by a 2 × 2 calculation, and Supplementary Material Section S2.5 gives a data-oblivious alternative that uses the same phases for all pairs.

#### Decoding under device noise

Each run of the circuit returns a leaf, and the guarantee depends on how that leaf is converted into evidence.

##### Definition 3

(box decoding). *For a strictly nested read r with boxes F*_*r*_ ⊂ *C*_*r*_, *the runs of the circuit for that pair are used to assign either F*_*r*_ *or C*_*r*_. *If the circuit includes a control qubit, runs in which the control returns* 1 *are discarded. Among the retained runs, an outcome that is a leaf in F*_*r*_ *counts toward F*_*r*_. *All other outcomes count toward C*_*r*_, *including leaves outside C*_*r*_ *and unused register states*.

With this decoding, device noise can only move a read from its fine box to its coarse box, which widens the interval without removing the true composition.

##### Proposition 8

(noise-robust validity). *Suppose every strictly nested read is box-decoded, regardless of the channel, phase errors, schedule, or number of runs*.

i. *For every clade X and every realisation of the runs*, Bel(*X*) ≤ Bel_1_(*X*) *and* Pl(*X*) ≥ Pl_1_(*X*), *where* Bel_1_ *and* Pl_1_ *are given by Eq. (11) at c* = 1. *Thus, the decoded intervals contain every composition contained in the c* = 1 *intervals. This requires no assumptions about the sources*.
ii. *If the hypothesis of Proposition 5 holds, the decoded profile satisfies Proposition 1 for every realisation*.
iii. *If read r is assigned F*_*r*_ *with probability w*_*r*_, *then the expected values of* Bel(*X*) *and* Pl(*X*) *each differ from their respective c* = 1 *values by at most R*^−1^ ∑_*r*_(1 − *w*_*r*_).

*A proof is provided in Appendix B*.*4*.

Validity therefore rests on the classical decoding rule, which can be audited; the device affects only how close the result comes to Bel_1_ and Pl_1_. Because validity holds for any number of runs, the run count controls only the variance, and a few runs per cell suffice. Taking the measured leaf at face value, even when it lies outside the coarse box, does not preserve these inequalities, and mass can then be assigned to clades that contain no true taxon (Section 6.4).

Not every read needs the device. Only pairs with overlap 0 < *k* < 1 move mass with the phase; coincident and disjoint pairs put their whole mass on one box at every phase and can be added classically without changing *m*_*c*_. The workload therefore grows with the number of strictly nested cells and not with the size of the frame, and the register requires only *q* = ⌈ log_2_ *L*⌉ qubits for *L* leaves (Proposition 9 and Algorithm 2 in Appendix B.4).

Every quantity the circuit produces has a classical closed form, evaluated in constant time per pair, and we claim no quantum computational speed-up. The interference term is that of quantum evidence theory [7, 19, 21, 23]; what is new is where it is placed. The circuit adds a physical realisation with three properties that can be checked. On a leaf register, it implements the read-level intersection with standard primitives, which the label encoding cannot. Its coherence is detected by a witness with a few hundred shots. Under box decoding, a composition contained in the noise-free result is contained in the decoded result, whatever the imperfections of the device.

## 5. Experimental design

### 5.1. The data

A classification benchmark provides a label set, score vectors and true labels, and evaluation can start at the fusion rule. Shotgun metagenomics provides none of these, and below we describe what we built in their place (Supplementary Material Table S5 compares the two settings).

#### Reads, clades and the frame

A sample is a set of 150 bp reads from a microbial community, and a taxonomic classifier assigns each read to a node of the NCBI taxonomy. Kraken 2 [1] assigns the lowest common ancestor of the reference genomes that share the read’s *k*-mers, and a read that matches several species is therefore placed at their genus or higher. Kaiju [2] uses protein matches instead but returns the same output, one clade per read, which is all that the operators below require. The taxonomy is the laminar frame of Section 3.1, and the assigned clade is the read’s focal element. Two properties of these data shape the experiments. First, assignments are conservative: the clade is expected to contain the true taxon when the source genome is in the reference (Proposition 1). Second, two classifiers run on the same sample give a pair of clades for each read; their outputs are two views of the same reads, and rules that assume independent bodies of evidence, including Dempster’s, are not justified. In the synthetic communities we control the reference, and we can therefore make both sources valid by construction and destroy the pairing with both profiles held fixed. CAMI II adds two different classifiers, hundreds of clades and a reference that is incomplete for reasons we did not choose.

#### Synthetic communities

The panel contains 29 RefSeq assemblies from 10 genera. Every community contains the same 11 genomes from 6 genera, with lognormal(0, 1) abundances; the other 18 genomes serve only as database confounders (Supplementary Material Section S3.2). Reads are simulated at 150 bp with 0.5% substitution error, and the source genome of each read is recorded, as Proposition 1 requires; public datasets provide only abundance tables. Removing unary internal nodes contracts the 57-node NCBI subtree to 29 nodes without changing its 18 leaves or leaf-level scores. Reads fall on only ten leaves, because *Salmonella enterica* is an internal node with a confounder below it, and Section 5.3 uses these ten leaves for per-taxon measures.

The uncertainty benchmark (Benchmark 1) uses 30 communities at three depths (2 × 10^3^, 2 × 10^4^ and 2 × 10^5^ reads), with 20 seeds per depth. The fusion benchmark (Benchmark 2) uses 30 communities of 6 × 10^4^ reads. To simulate a missing reference, we remove one genus (*Bacteroides, Escherichia* or *Bifidobacterium*) from the database but keep its reads. Assignments of these reads to a higher clade preserve the premise of Proposition 1; assignments to a relative violate it. For fusion, we classify the same reads with Kraken 2 against `db_varA` and `db_varB`. Both contain all 11 community genomes but non-overlapping sets of confounders, and each therefore resolves some reads to species that the other assigns to a higher clade. The two agree on about 95% of reads (Figure 3, *π* = 0), and only the remaining reads are affected by fusion. We also pair Kraken 2 with HUMAnN 3.9 on UniRef gene families; Supplementary Material Section S3.6 gives the setup and explains why it lacks absolute ground truth.

#### CAMI II

From each of 20 CAMI II samples [4] (10 marine and 10 strain-madness), we drew 10^6^ of 33 million read pairs and recorded the source genome of each read. The reference contains the strains of 82.4% of marine reads and of none of the strain-madness reads, of which 90.0% come from new strains and 8.7% from new genera. After reduction, the coverage frame has 453–601 clades for marine and 49–52 for strain-madness samples. It contains the clades on the lineage of at least one truth taxon, the only clades at which *p*^−^ and *p*^+^ are informative. The width and budget measurements of Section 6.3 do not require the truth at a clade and use a wider frame, which contains all ancestors of both sources’ boxes (on average 6,352 clades for marine and 4,379 for strain-madness samples).

Unlike the synthetic benchmark, the second source is a different classifier: Kaiju [2] uses protein matches and Kraken 2 nucleotide *k*-mers, and the two can therefore disagree regardless of how their databases were built. Both use CAMI’s NCBI taxonomy snapshot of 8 January 2019, because boxes from different trees cannot be compared. In one marine sample, 26 of the 126 taxa above 0.1% abundance, accounting for 16% of its reads, have no genome at or below their rank in either database (Appendix D.1). Supplementary Material Sections S3.2 and S3.3 describe the database builds and the pairing of sources. We score every CAMI II operator on all reads that at least one source classifies, and a read that a source leaves unclassified contributes its mass to the root. Scoring each source only on the reads it classifies would reward abstention instead of accuracy.

#### Ground truth on CAMI II

The truth is the challenge’s own per-read mapping, which gives each read’s source genome and its taxon in the 2019 snapshot and involves no realignment by us. Unlike the synthetic truth, it does not give each taxon a single proportion, because the taxon of a read from a new strain is known only up to an ancestor. The truth is therefore an interval: *p*^−^(*X*) is the mass of reads whose source lies inside clade *X*, and *p*^+^(*X*) adds the reads whose source lies strictly above it (the *p*_low_ and *p*_high_ of Proposition 6). A method contains *X* when Bel(*X*) ≤ *p*^−^(*X*) and Pl(*X*) ≥ *p*^+^(*X*), and a violation is measured to the nearer endpoint. This is the stricter of the two possible readings: the reported interval must bracket all that is undetermined in the truth, and a method cannot gain coverage from this slack. Because CAMI II has no counterpart of *π*_*k*_, Eq. (3) does not apply, and all CAMI II measurements refer to the realised composition and use this criterion.

### 5.2. Methods compared

Table C.1 in Appendix C.1 lists each method by its input, the central distinction of this paper. Benchmark 1 compares the evidential interval and its composite variant with five probabilistic baselines: a read-level bootstrap, Dirichlet posteriors on Kraken and Bracken counts, and multiple imputation under two priors. Benchmark 2 compares five profile-level fusion rules, which use only the two marginal mass functions, with our pair-level operator, which uses the clade that each source assigns to each read. On CAMI II, we also compare the phase with two adjustable profile-level alternatives, a weighted mixture of the profiles and Shafer discounting of either source.

In Benchmark 1 we test which uncertainty statements are valid for a single profile. In Benchmark 2 we ask which fusion rule gives the narrowest valid interval among rules that return a mass function and therefore admit a phase. Clade-wise interval intersection uses the same inputs but returns no mass function, and we report its trade-off separately. Within each benchmark, all methods use the same reads, reference and, for the profile-level rules, the same two marginals as the pair-level operator, and differences between methods therefore do not arise from the data.

### 5.3. Performance measures

For taxon *k*, let *p*_*k*_ be the realised fraction of reads from *k* and *π*_*k*_ its simulated abundance. Proposition 1 bounds *p*, not *π*, and Eq. (3) adds sampling error. Each method reports an interval *I*_*k*_ = [ℓ_*k*_, *u*_*k*_] for each of the *K* taxa with positive true abundance, and each table states which composition is used for scoring.

#### Validity

We estimate coverage over communities and seeds:

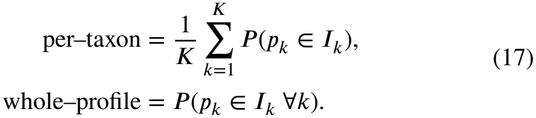

Per-taxon coverage targets 95%. Whole-profile coverage is the primary measure, because it tests the simultaneous coverage that Proposition 1 guarantees. In Benchmark 2, we instead require Bel(*A*) ≤ *p*(*A*) ≤ Pl(*A*) for every clade *A* in the frame.

On CAMI II, both measures of Eq. (17) are evaluated against the interval truth [*p*^−^, *p*^+^] of Section 5.1, and a clade counts as covered when Bel ≤ *p*^−^ and Pl ≥ *p*^+^. With hundreds of clades and a few percent of reads misclassified, whole-profile coverage is then zero for every method, including ours, and the number of violated clades mostly depends on how many ancestors a misplaced read has. We therefore report the wrong-lineage mass *µ* (Proposition 6), which applies to any read-by-read operator and bounds all clade violations at once, together with the largest observed violation, and we check the bound on every clade of every profile.

#### Sharpness

Wider intervals cover more, and we therefore report sharpness alongside coverage. In Benchmark 1, we report the mean width 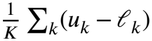 and the interval score [32], averaged over taxa:

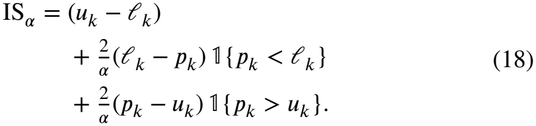

We examine sensitivity at α ∈ {0.20, 0.10, 0.05, 0.01} and use α = 0.05.

In Benchmark 2, width is the mean of Pl(*A*) − Bel(*A*) over the clades of the frame. We report the width of each operator relative to the sharper source, as a median and range across communities. A community counts as a win only if the operator is narrower than that source and covers the full profile. Because wins require ground truth to identify, we report them alongside whole-profile coverage, the fraction of communities in which the operator covers the full profile.

On CAMI II, a narrow interval can still be wrong. For each lineage present at 0.1% or more, we therefore report the rank of the deepest clade whose interval covers the truth and is narrower than *τ* (*depth* in Table 5); requiring coverage prevents narrow but incorrect intervals from counting. We sweep *τ* instead of choosing a cut-off after seeing the results.

#### The phase

For the pair-level operator, *c*^*^ is the width-minimising phase that preserves containment on the community, or 0 if no non-zero phase does. It is checked against the truth and is therefore an oracle upper bound, whereas *c* = 0, *c* = 1 and the admissible range of Proposition 3(ii) use no truth.

#### Inference and circuits

To test whether the gain from fusion depends on the width ratio of the two sources before fusion, we apply a Cochran–Armitage trend test to the win rate across four width-ratio strata. These strata were not fixed in advance, and the test is exploratory (Appendix C.3). For the circuits, we measure deviations from the closed forms of Section 4.5: the overlap *k*, estimated from the post-selection rate; the fused weight *w*(*c*); the coherence witness *P*_0_ −*P*_*π*_ = *k* of Proposition 7, which separates a coherent circuit from a mixture of its two branches; and the two-qubit gate count and depth after transpilation.

## 6. Results

Each result below tests a statement of Section 3 or Section 4. Table 1 lists these statements in plain words, with the subsections, tables and figures in which each is tested, and the text refers to them by the names in its first column.

**Table 1.**
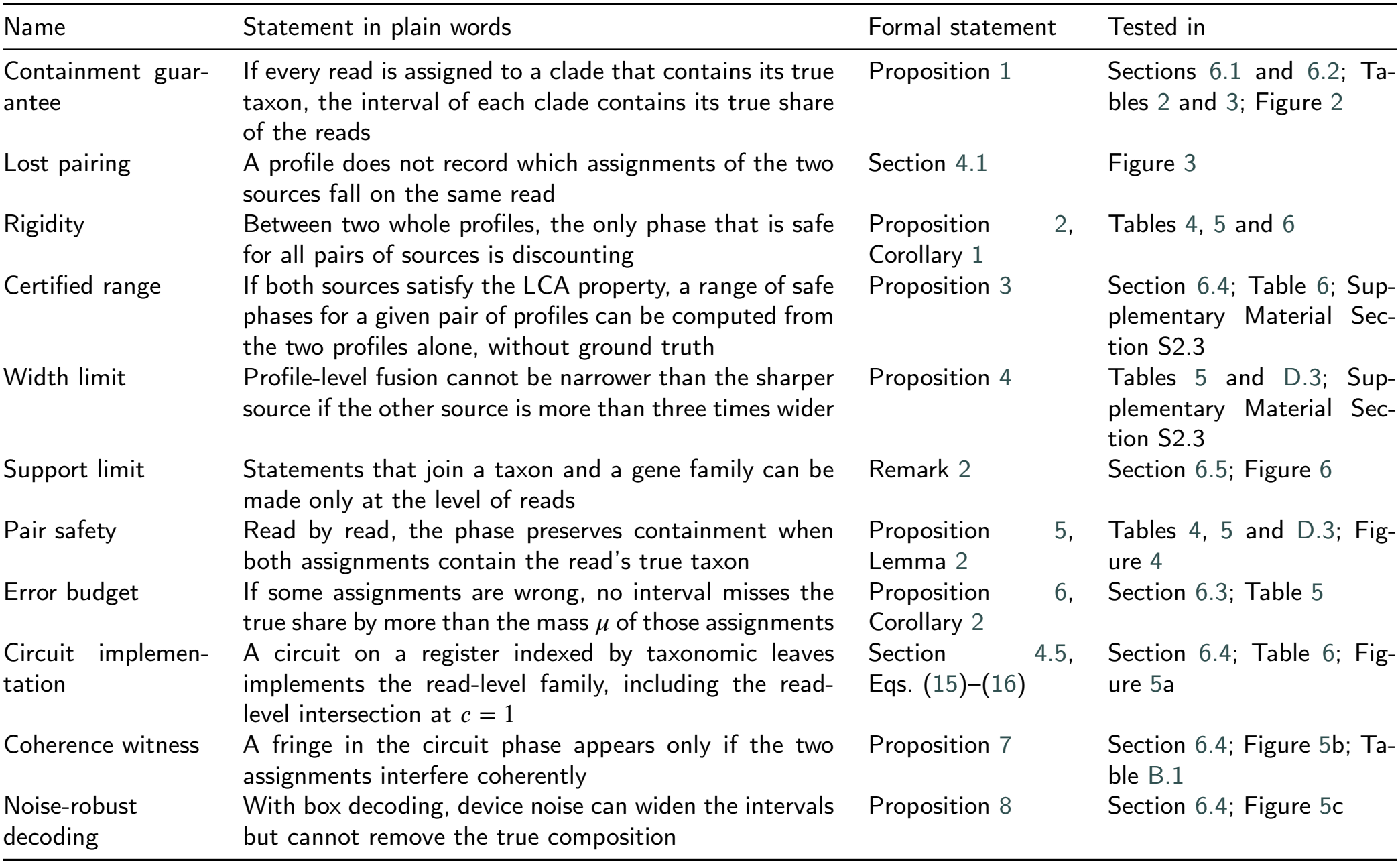
The theoretical statements tested in this section, in plain words, with the formal statement and the place where each is tested. The text refers to each statement by the name in the first column. Tables numbered with a letter are in the appendix.

| Name | Statement in plain words | Formal statement | Tested in |
|---|---|---|---|
| Containment guar-antee | If every read is assigned to a clade that contains its true taxon, the interval of each clade contains its true share of the reads | Proposition 1 | Sections 6.1 and 6.2; Ta-bles 2 and 3; Figure 2 |
| Lost pairing | A profile does not record which assignments of the two sources fall on the same read | Section 4.1 | Figure 3 |
| Rigidity | Between two whole profiles, the only phase that is safe for all pairs of sources is discounting | Proposition 2, Corollary 1 | Tables 4, 5 and 6 |
| Certified range | If both sources satisfy the LCA property, a range of safe phases for a given pair of profiles can be computed from the two profiles alone, without ground truth | Proposition 3 | Section 6.4; Table 6; Sup-plementary Material Sec-tion S2.3 |
| Width limit | Profile-level fusion cannot be narrower than the sharper source if the other source is more than three times wider | Proposition 4 | Tables 5 and D.3; Sup-plementary Material Sec-tion S2.3 |
| Support limit | Statements that join a taxon and a gene family can be made only at the level of reads | Remark 2 | Section 6.5; Figure 6 |
| Pair safety | Read by read, the phase preserves containment when both assignments contain the read's true taxon | Proposition 5, Lemma 2 | Tables 4, 5 and D.3; Fig-ure 4 |
| Error budget | If some assignments are wrong, no interval misses the true share by more than the mass *μ* of those assignments | Proposition 6, Corollary 2 | Section 6.3; Table 5 |
| Circuit implemen-tation | A circuit on a register indexed by taxonomic leaves implements the read-level family, including the read-level intersection at *c* = 1 | Section 4.5, Eqs. (15)–(16) | Section 6.4; Table 6; Fig-ure 5a |
| Coherence witness | A fringe in the circuit phase appears only if the two assignments interfere coherently | Proposition 7 | Section 6.4; Figure 5b; Ta-ble B.1 |
| Noise-robust decoding | With box decoding, device noise can widen the intervals but cannot remove the true composition | Proposition 8 | Section 6.4; Figure 5c |

### 6.1. Validity of the evidential interval

We first test the containment guarantee (Proposition 1). Because it is deterministic, it can be checked exhaustively. On a ragged nine-node frame with five leaves, enumerating all five-read assignments consistent with the LCA property yields 1,419,857 patterns and 12,778,713 clade checks, with no violations. Without the LCA restriction, 86.6% of patterns violate containment (95% CI [86.6, 86.7], two million draws). Intervals are nontrivial (mean width 0.3922; only 29.4% of reads resolve to their true leaf), and the check is therefore not the degenerate [0, 1] case.

The guarantee concerns the realised composition, and the population composition behaves differently. Over 400 trials per depth, realised containment was 1.0000 at depths from 2 × 10^2^ to 2 × 10^5^ reads, while population containment rose from 0.8675 to 0.9925, 0.9975, and 1.0000. Mean width stayed at about 0.267, and the gap therefore reflects sampling noise, not the width of the interval. For this reason, Section 6.2 scores against the population composition and adds the sampling term of Eq. (3).

With Kraken 2 on twelve 6 × 10^4^-read communities, the LCA property failed on 0.0185% of reads with a complete reference and on 2.00% when *Escherichia* was withheld. At the first rate, containment held in 11 of 12 communities. The only failure was one clade (*Escherichia fergusonii*), exceeded by 5 × 10^−5^, where reads cross to *Shigella* (Section 6.3), consistent with the violation rate. Withholding a genus increased LCA failures by two orders of magnitude, and containment degraded accordingly. Section 6.2 compares seven methods under the same withheld genera. Frame checks (reduction, sibling order) are in Supplementary Material Section S4.1.

### 6.2. Comparison with current uncertainty estimates

Uncertainty statements for taxonomic profiles can be constructed in several non-equivalent ways, each quantifying a different aspect of uncertainty. This subsection tests whether the containment guarantee gives valid intervals in practice, compared with the estimates in current use. We compare seven approaches on a common dataset: the evidential interval and its composite variant; a read-level bootstrap; Dirichlet posterior intervals based on Kraken counts and on Bracken counts; and multiple imputation under two priors. Table 2 summarises results across 30 synthetic communities processed with Kraken 2 and Bracken, at three sequencing depths and twenty random seeds.

**Table 2.** The realised composition, averaged over three sequencing depths (2×10^3^, 2×10^4^, 2×10^5^ reads) on 30 synthetic communities × 20 seeds. Coverage per-taxon, 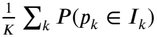, and coverage of the whole-profile, *P* (*p*_*k*_ ∈ *I*_*k*_ ∀*k*). Width and interval score are given as mean ± one standard deviation across the 30 communities; the two coverage columns are probabilities, for which a standard deviation would restate the value rather than add to it. Here *p*_*k*_ is the true abundance of taxon *k* and *I*_*k*_ the interval reported for it, and the two coverage columns differ only in the position of the quantifier.

|  | Complete reference |  |  |  | *Bacteroides* withheld |  |  |  |
| Method | per-taxon | **whole-profile** | width | IS | per-taxon | **whole-profile** | width | IS |
|---|---|---|---|---|---|---|---|---|
| **Bel–Pl (assignment)** | 0.978 | **0.843** | 0.0176<br>±0.0042 | 0.033<br>±0.081 | 0.962 | **0.682** | 0.1863<br>±0.0305 | 0.207<br>±0.068 |
| **Bel–Pl ⊕ binomial** (Eq. 3) | 0.994 | **0.984** | 0.0282<br>±0.0043 | 0.042<br>±0.076 | 0.994 | **0.984** | 0.1988<br>±0.0307 | 0.218<br>±0.064 |
| Bootstrap over reads | 0.831 | **0.004** | 0.0100<br>±0.0001 | 0.220<br>±0.094 | 0.705 | **0.000** | 0.0082<br>±0.0002 | 0.785<br>±0.157 |
| Dirichlet posterior (Kraken) | 0.270 | **0.004** | 0.0117<br>±0.0003 | 0.495<br>±0.107 | 0.082 | **0.000** | 0.0116<br>±0.0005 | 1.648<br>±0.232 |
| Dirichlet posterior (Bracken) | 0.977 | **0.828**<sup>†</sup> | 0.0103<br>±0.0001 | 0.026<br>±0.082 | 0.180 | **0.000** | 0.0103<br>±0.0004 | 1.251<br>±0.243 |
| Multiple imputation (Bracken) | 0.775 | **0.008** | 0.0103<br>±0.0001 | 0.160<br>±0.084 | 0.171 | **0.000** | 0.0090<br>±0.0001 | 1.275<br>±0.248 |
| Multiple imputation (uniform) | 0.802 | **0.013** | 0.0102<br>±0.0001 | 0.206<br>±0.096 | 0.229 | **0.000** | 0.0097<br>±0.0001 | 0.875<br>±0.176 |

Larger is better for the two coverage columns; smaller is better for width and interval score.
<sup>†</sup>Whole-profile coverage changes by more than 0.25 across the three depths, and the trend is hidden in the average: Dirichlet posterior (Bracken) moves 0.992 to 0.523 from 2×10<sup>3</sup> to 2×10<sup>5</sup> reads.

**Table 3.** The same seven methods on CAMI II, ten marine and ten strain-madness samples at 10^6^ reads each, scored against the realised composition. Columns as in Table 2; whole-profile counts samples rather than giving a probability, since there are ten of each. *K* is the number of truth taxa above 0.1%: 126 to 169 on marine and 11 to 18 on strain-madness, against 10 in Table 2.

|  | marine (*K* = 126–169) |  |  |  | strain-madness (*K* = 11–18) |  |  |  |
| Method | per-taxon | whole-profile | width | IS | per–taxon | whole-profile | width | IS |
|---|---|---|---|---|---|---|---|---|
| **Bel–Pl (assignment)** | 0.900 | 0/10 | 0.2036 | 0.212 | 0.851 | 0/10 | 0.1143 | 0.558 |
| **Bel–Pl ⊕ binomial** | 0.925 | 0/10 | 0.2045 | 0.213 | 0.859 | 0/10 | 0.1152 | 0.556 |
| Bootstrap over reads | 0.482 | 0/10 | 2.1×10<sup>−4</sup> | 0.066 | 0.056 | 0/10 | 6.0×10<sup>−4</sup> | 1.393 |
| Dirichlet posterior (Kraken) | 0.015 | 0/10 | 2.8×10<sup>−4</sup> | 0.114 | 0.006 | 0/10 | 7.2×10<sup>−4</sup> | 1.268 |
| Dirichlet posterior (Bracken) | 0.000 | 0/10 | 0.5×10<sup>−4</sup> | 0.185 | 0.000 | 0/10 | 1.5×10<sup>−4</sup> | 0.801 |
| Multiple imputation (Bracken) | 0.009 | 0/10 | 2.4×10<sup>−4</sup> | 0.155 | 0.084 | 0/10 | 6.0×10<sup>−4</sup> | 0.629 |
| Multiple imputation (uniform) | 0.017 | 0/10 | 2.9×10<sup>−4</sup> | 0.107 | 0.030 | 0/10 | 7.9×10<sup>−4</sup> | 0.959 |

Whole-profile is zero everywhere, for two different reasons. On marine *K* is large enough that 0.90<sup>148</sup> is 2×10<sup>−7</sup>, and the criterion is therefore saturated and cannot rank methods. On strain-madness *K* is close to the simulated frame and 0.85<sup>14</sup> is 0.10, and zero of ten therefore reflects the roughly two taxa per sample that the sources assign to the wrong lineage.

Figure 2 disaggregates the averages in Table 2 by sequencing depth. Curves connect the three depths, showing how methods respond to more data. The five probabilistic procedures shrink by about an order of magnitude from 2 × 10^3^ to 2 × 10^5^ reads, consistent with 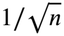 scaling. The evidential interval (Bel–Pl) contracts only by about a factor of two, because its width is set mainly by ambiguous read assignments, not by sampling; deeper sequencing does not resolve an ambiguous read. With a complete reference, the narrower probabilistic intervals are adequate, and the Dirichlet posterior on Bracken counts lies close to the upper-left frontier. When a genus is withheld, the same contraction is harmful. The probabilistic curves move to the left (narrower intervals) but stay near zero coverage, and more data therefore give more precise statements that are not more often correct. The evidential curves instead move to the right and keep high coverage (Figure 2b). Figure 2a shows the only condition in which the evidential interval behaves like the probabilistic methods, for the reason given below.

**Figure 2:**
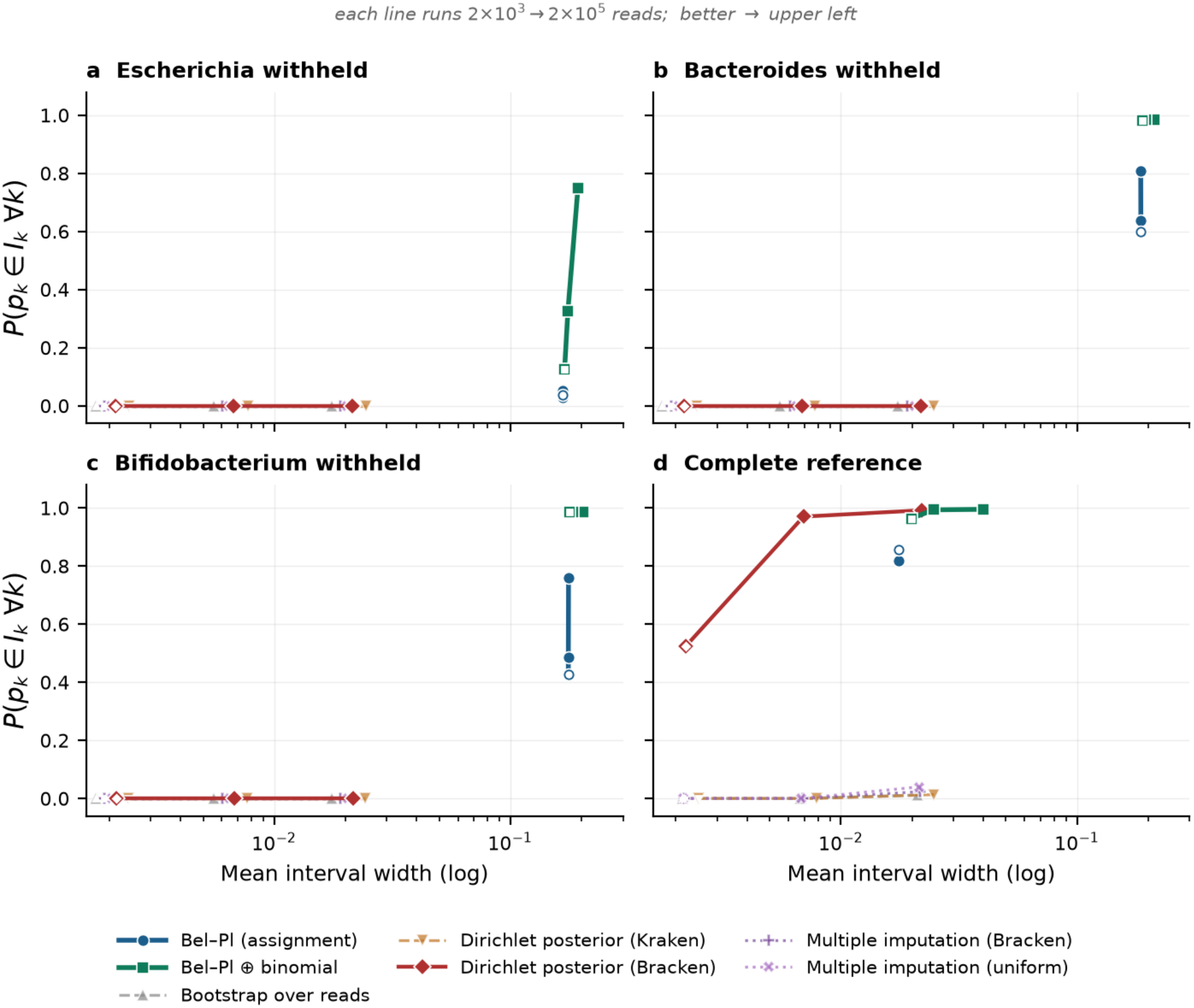
Whole-profile coverage *P* (*p*_*k*_ ∈ *I*_*k*_ ∀*k*) against mean interval width, for the seven methods of Table 2 and all four reference conditions. Each line runs over the three sequencing depths, 2×10^3^ to 2×10^5^ reads, and the length of a line therefore shows how a method responds to more data.

**Figure 3:**
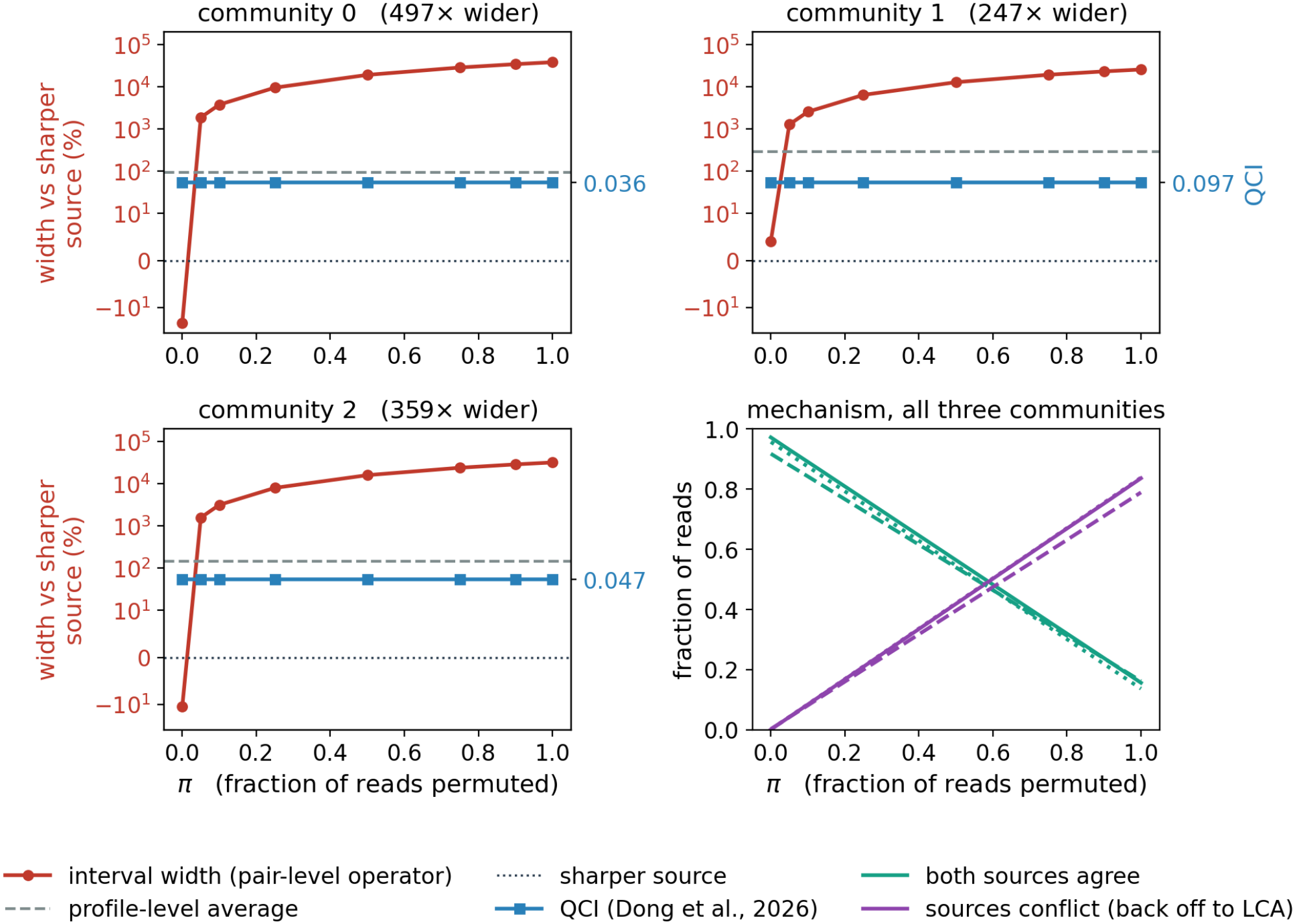
Effect of breaking the read-to-read pairing in three 60,000-read communities. Both marginals are held fixed, and any added uncertainty therefore comes only from the loss of pairing. A fraction *π* of read correspondences is randomly permuted (*π* = 0 is empirical pairing). Pair-level interval width (left axis; symmetric log; normalised to the sharper source) increases by 247–497×, exceeding the profile-level mean width before *π* = 0.05. By contrast, the quantum conflict index of Dong et al. [20] (right axis; deviations within ±10% of baseline) is essentially unchanged. Permutation turns concordant assignments into discordant ones, which Eq. (10) propagates to the lowest common ancestor; all three communities follow similar trajectories.

With a complete reference, the Dirichlet posterior on Bracken counts attained whole-profile coverage *P* (*p*_*k*_ ∈ *I*_*k*_ ∀*k*) = 0.828 with width 0.0103, and the composite evidential interval 0.984 with width 0.0282. The Dirichlet interval was therefore about three times narrower, with moderately lower joint coverage. Neither the bootstrap nor the Dirichlet posterior on raw Kraken counts gave meaningful whole-profile coverage (both about 0.004), because they mainly capture variation due to sequencing depth, which is not the dominant source of error.

With *Bacteroides* withheld, the two classes of interval behaved differently. The evidential interval widened about sevenfold (from 0.0282 to 0.1988) and kept whole-profile coverage at 0.984. The widths of the probabilistic intervals were almost the same as with the complete reference (for example, 0.0103 for the Dirichlet posterior on Bracken counts), but their whole-profile coverage fell to zero. They remain narrow because their models have no component for taxa absent from the reference. A missing genus calls for a wider interval, and only the evidential intervals widened. The same pattern held for the other withheld genera (Supplementary Material Table S6), with one informative exception: with *Escherichia* withheld, evidential coverage also fell to 0.400. Reads from a withheld *Bacteroides* genome are assigned upwards to the parent clade, which preserves the LCA property, whereas reads from a withheld *Escherichia* genome are assigned sideways to *Shigella*, which violates it. Containment therefore held where its premise held and failed where it did not, as the containment guarantee states.

Finally, the per-taxon average 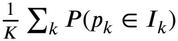 must be distinguished from the joint statement *P* (*p*_*k*_ ∈ *I*_*k*_ ∀*k*). The per-taxon average preserved the ordering of methods but can hide severe failure: with *Bacteroides* withheld, the bootstrap covered 0.705 of taxa on average but never an entire profile.

Likewise, the interval score favoured the Dirichlet posterior on Bracken counts with a complete reference (0.026 against 0.042), although its whole-profile coverage fell to 0.523 at the largest depth. This discrepancy persisted for α ∈ {0.20, 0.10, 0.05, 0.01}, which indicates that the score measures per-taxon behaviour, whereas the target here is joint coverage.

Table 3 compares the same seven methods on CAMI II, where the reference is incomplete because of the database contents, not because we removed a genus. The differences were larger than in simulation. Coverage here uses the interval truth of Section 5.1, and a method must therefore bracket what the truth leaves undetermined as well as what it fixes. On marine, Bel–Pl and its composite variant covered 0.900 and 0.925 of taxa, respectively, against 0.482 for the bootstrap and less than 0.02 for all three reassignment methods. The Dirichlet posterior on Bracken counts covered no taxa; its width of 5.0 × 10^−5^ was 4,092 times smaller than that of Bel–Pl, against 19 times in Table 2, a disparity about 200 times larger. On strain-madness, Bel–Pl covered 0.851 of taxa, against 0.056 for the bootstrap.

Increasing depth from 2 × 10^5^ to 10^6^ reads narrowed intervals by factors of 2.23 for the bootstrap and 2.24 for both Dirichlet–Kraken and uniform imputation, matching the 2.24-fold contraction predicted by 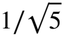. However, their coverage fell by 0.072, 0.024 and 0.030, respectively. The width of Bel–Pl was unchanged and its coverage rose by 0.008, because its width reflects unresolved reads and not sequencing depth. Appendix D.1 reports width and coverage for all seven methods.

Whole-profile coverage was zero for every method, for different reasons on the two datasets (note to Table 3). On marine, with 126–169 true taxa, the criterion is saturated; on strain-madness, with 11–18, it reflects the roughly two taxa per sample that the sources assign to the wrong lineage. We therefore compare per-taxon coverage here, and Section 6.3 uses the error budget (Proposition 6). As in simulation, the interval score favoured the Dirichlet posterior on Bracken counts (0.185 against 0.212 for Bel–Pl) despite zero coverage; the score was designed for centred probability intervals and measures per-taxon behaviour, not joint coverage.

### 6.3. Level of fusion under quantum interference

Two classifiers run on the same sequencing library are not independent evidence (Section 4). Under Dempster’s rule, which assumes independence, containment fell to 0.8521 and was violated in 87.0% of 100 trials (mean conflict 0.698). Self-fusion under Dempster’s rule shifted a profile by 0.0666, while the cautious rule changed it by only 2.2 × 10^−16^. Yager’s rule and the cautious rule preserved containment.

Among operators that preserve containment, the level of aggregation matters before any phase is introduced. Read-level intersection (Lemma 2) aligns per-read assignments; clade-wise interval intersection intersects intervals after that alignment is lost. When no read has disjoint boxes, the read-level interval lies inside the interval intersection at every clade (Remark 4). In 120 trials with classifiers constructed to have disjoint blind spots, both sources satisfied the LCA property, no read had conflicting boxes, and the read-level interval was strictly narrower in every trial (mean width 0.02579 against 0.07149, 2.8×). On the database pair of Table 4, the order reverses because of reads with conflicting boxes, which Eq. (10) reassigns to their lowest common ancestor (Supplementary Material Section S4.2).

**Table 4.** Two sources and eight fusion operators on 30 communities of 60,000 reads (*n* = 20: the first 20 of these communities), both marginals held fixed; whole-profile is the criterion of Table 2 with the quantifier over propositions rather than taxa, and width is the mean of Pl(*A*) − Bel(*A*) over the same propositions and *vs. sharper* the median width relative to the sharper of the two sources (coverage larger is better, width smaller). A community counts as a *win* only when the operator is both narrower than the sharper source and coverage-preserving there. The unnormalised conjunctive rule is therefore narrower on all 30 communities but wins on none.

|  |  | *n* = 20 communities |  |  |  | *n* = 30 communities |  |  |  |
| Operator | Level | **whole-profile** | width | vs. sharper | wins | **whole-profile** | width | vs. sharper | wins |
|---|---|---|---|---|---|---|---|---|---|
| Bel–Pl (Kraken ***A***) | source | 0.700 | 0.0069<br>±0.0055 | +227.12%<br>[+46, +1008] | 0/20 | 0.600 | 0.0091<br>±0.0071 | +273.37%<br>[+46, +1169] | 0/30 |
| Bel–Pl (Kraken ***B***) | source | 1.000 | 0.0016<br>±0.0003 | +0.00%<br>[+0, +0] |  | 1.000 | 0.0017<br>±0.0003 | +0.00%<br>[+0, +0] |  |
| *Profile-level operators, classical or previously published* |  |  |  |  |  |  |  |  |  |
| Profile aver-age | profile | 0.950 | 0.0043<br>±0.0029 | +113.56%<br>[+23, +504] | 0/20 | 0.867 | 0.0054<br>±0.0037 | +136.69%<br>[+23, +584] | 0/30 |
| Interference rule [7] | profile | 1.000 | 0.0043<br>±0.0029 | +113.56%<br>[+20, +504] | 0/20 | 1.000 | 0.0054<br>±0.0037 | +136.69%<br>[+20, +584] | 0/30 |
| Interference effects rule [19] | profile | 0.000 | 0.0235<br>±0.0172 | +1049.80%<br>[+326, +3248] | 0/20 | 0.000 | 0.0298<br>±0.0209 | +1254.77%<br>[+326, +3283] | 0/30 |
| Unnormalised conjunctive rule | profile | 0.000 | 0.0002<br>±0.0001 | -92.44%<br>[-98, -75] | 0/20 | 0.000 | 0.0002<br>±0.0002 | -91.04%<br>[-98, -74] | 0/30 |
| Quantum conflict fusion [20] | profile | 0.300 | 0.1298<br>±0.0059 | +8177.20%<br>[+5361, +11123] | 0/20 | 0.267 | 0.1293<br>±0.0061 | +7954.22%<br>[+5361, +11123] | 0/30 |
| *Observation-level operators, proposed in this work* |  |  |  |  |  |  |  |  |  |
| Pair-level, *c* = 0 (Eq. 11) | pair | 1.000 | 0.0043<br>±0.0030 | +118.36%<br>[+23, +525] | 0/20 | 1.000 | 0.0055<br>±0.0039 | +142.59%<br>[+23, +609] | 0/30 |
| **Pair-level,** *c* = *c*<sup>\*</sup> **(Eq. 11)** | pair | **1.000** | 0.0016<br>±0.0005 | -5.68%<br>[-23, +55] | **15/20** | **1.000** | 0.0017<br>±0.0005 | -2.56%<br>[-23, +55] | **17/30** |
| Pair-level, *c* = 1 (Lemma 2) | pair | 0.800 | 0.0015<br>±0.0005 | -6.68%<br>[-31, +16] | **14/20** | 0.867 | 0.0016<br>±0.0005 | -4.58%<br>[-31, +17] | **16/30** |

Source ***B*** is the sharper source on all 30 communities; its row is the reference and reads 0; the bracket under each median is the range over communities, and the pair-level operator at *c*<sup>\*</sup> is narrower than the reference on 17 of 30. Its mean width equals the reference to four decimals while its median is below it. *c*<sup>\*</sup> is selected with ground truth (Section 5.3); the truth-free settings are *c* = 0 and *c* = 1.

**Table 5.**
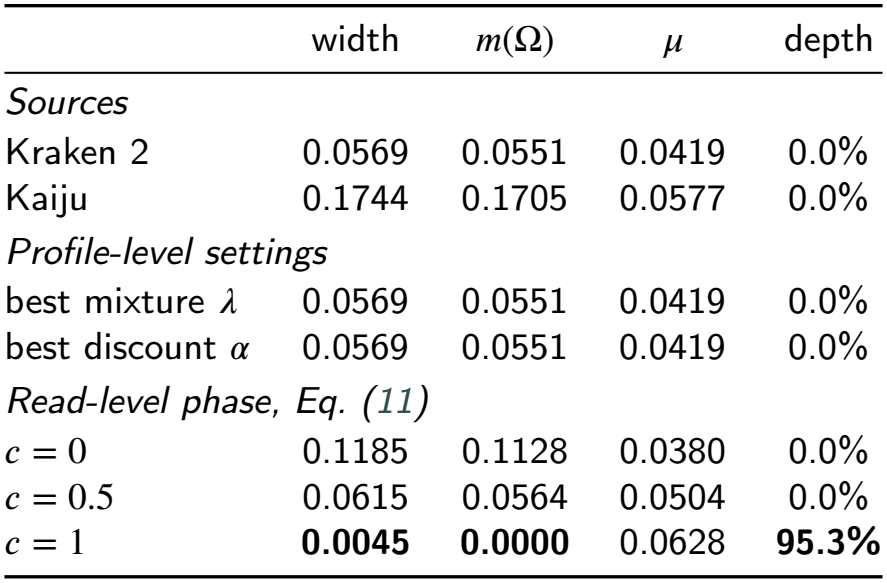
The same question on CAMI II: Kraken 2 against Kaiju, ten marine samples, 854,270 reads each and a frame of 6,352 clades, which contains all ancestors of both sources’ boxes and is therefore wider than the coverage frame of Section 5.1; every entry is a mean over samples. Width is the mean of Pl(*X*) − Bel(*X*) over the frame, of which *m*(Ω) is the part, common to every clade, due to reads left unclassified or reassigned to the root; *µ* is the wrong-lineage mass of Proposition 6, which bounds how far any clade’s interval can miss the realised composition; and *depth* is the share of lineages resolved to species or genus by an interval that is both narrower than 0.01 and not violated. The profile-level settings (mixture weight and discount level) are shown at their narrowest. The budget bound held for all clades, profiles and samples.

|  | width | *m*(Ω) | *μ* | depth |
|---|---|---|---|---|
| *Sources* |  |  |  |  |
| Kraken 2 | 0.0569 | 0.0551 | 0.0419 | 0.0% |
| Kaiju | 0.1744 | 0.1705 | 0.0577 | 0.0% |
| *Profile-level settings* |  |  |  |  |
| best mixture *λ* | 0.0569 | 0.0551 | 0.0419 | 0.0% |
| best discount *α* | 0.0569 | 0.0551 | 0.0419 | 0.0% |
| *Read-level phase, Eq. (11)* |  |  |  |  |
| *c* = 0 | 0.1185 | 0.1128 | 0.0380 | 0.0% |
| *c* = 0.5 | 0.0615 | 0.0564 | 0.0504 | 0.0% |
| *c* = 1 | **0.0045** | **0.0000** | 0.0628 | **95.3%** |

Table 4 tests the central claim of Section 4: between whole profiles a safe phase only discounts (rigidity, Corollary 1), whereas read by read it can give narrower intervals that preserve containment (pair safety, Proposition 5). All operators use the same 30 communities (60,000 reads) and the same two marginals, and the unfused sources are shown for reference. The sources are Kraken 2 on one read library with two databases that contain all community genomes but different confounding relatives, and a read may therefore resolve to species with one database but only to a higher clade with the other (Supplementary Material Section S3.2). The table contains the five profile-level rules that return a mass function, three of them published [7, 19, 20]; clade-wise interval intersection [33], which does not return one, is treated above. The three pair-level rows are Eq. (11) at *c* = 0, *c* = *c*^*^ and *c* = 1; at *c* = 1 it is the read-level intersection of Lemma 2.

No profile-level rule won on any community, as rigidity predicts. The result does not depend on a particular rule: the five rules include a classical average, two interference-based rules, an unnormalised conjunctive rule and a quantum conflict rule, and their widths span three orders of magnitude (from 0.000211 to 0.129253), but none is narrower than the sharper source while preserving coverage. Applied read by read, the phase won on 16 of the 30 communities without ground truth (*c* = 1) and on 17 with the oracle phase *c*^*^, consistent with pair safety. Among rules that return a mass function, the level at which the phase is applied therefore mattered more than the choice of rule.

Width must be read together with coverage. The unnormalised conjunctive rule gave the narrowest intervals (91% narrower than the sharper source) but whole-profile coverage of 0.000: its interval never contained the true mass for all propositions. The interference effects rule also had coverage 0.000, and quantum conflict fusion 0.267. A narrow interval can be invalid, and an operator therefore counts as a win only when it is narrower than the sharper source and preserves coverage on the same community (Section 5.3).

Table 5 repeats the comparison on CAMI II with two different classifiers, and the results were clearer than in simulation. Across 23 profile-level settings (11 mixture weights and six Shafer discount levels per source), the minimum width was 0.0569, equal to that of Kraken 2 to four decimal places. Read-level fusion was narrower from *c* = 0.6 and reached 0.0045 at *c* = 1, a 12.6-fold reduction. Figure 4 shows the reason. A mixture stays between its endpoints, and discounting widens the intervals by moving mass to Ω. Kaiju was 3.06 times as wide as Kraken 2 on average and at least 2.6 times as wide on every sample, which leaves little room for profile-level narrowing under the width limit (Proposition 4); by rigidity, discounting is the only admissible profile-level phase. None of the 23 settings was narrower than the sharper source on either dataset. The *m*(Ω) column shows that mass on the root accounted for 0.0551 of Kraken 2’s width of 0.0569. The mass of a read that a source leaves unclassified stays on the root and widens the interval of every clade. Profile-level mixtures average the two root masses, and discounting increases root mass; only read-level fusion removed it, entirely at *c* = 1.

**Figure 4:**
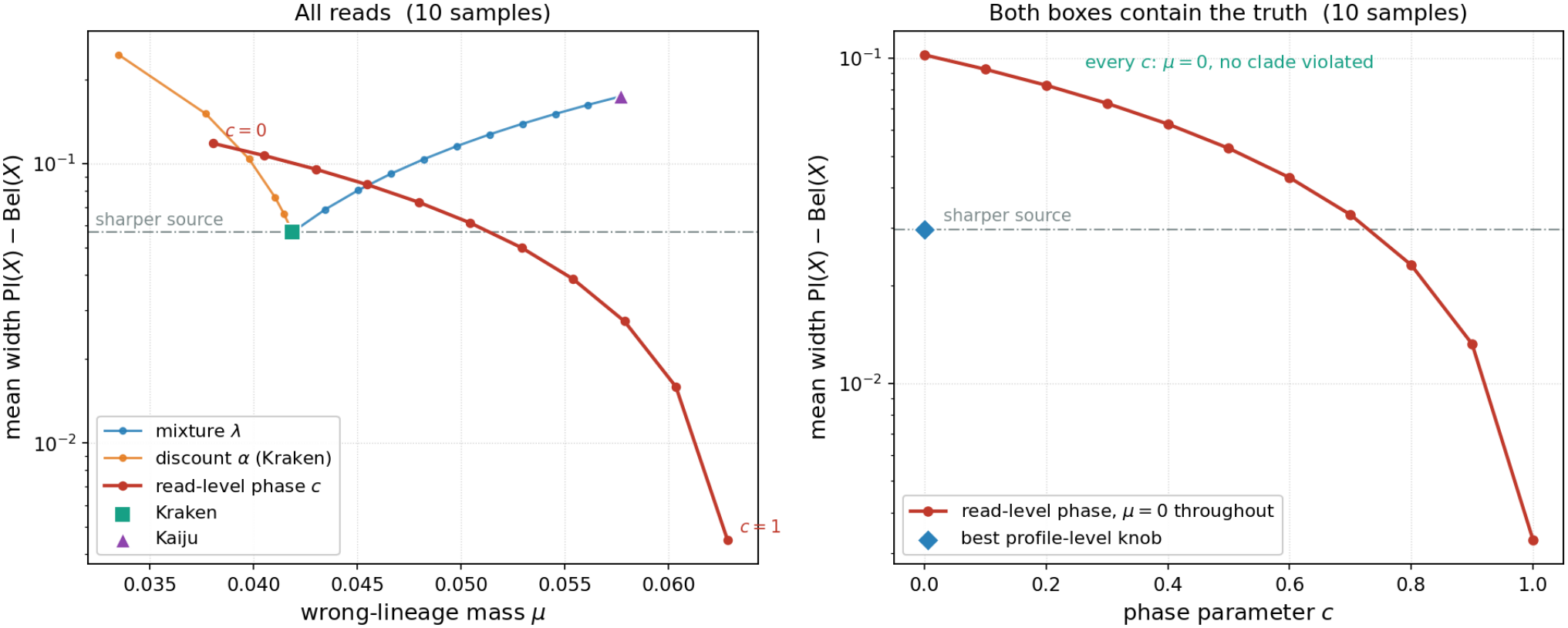
Each operator on the plane of wrong-lineage mass and width, ten marine samples. Left, all reads: the mixture runs from Kraken 2 to Kaiju and no further, and the discount runs only upwards; both are narrowest at the sharper source, whereas the read-level phase crosses that line and continues to a width more than ten times smaller. Right, reads on which both boxes contain the truth: here *µ* = 0 at every *c* and no clade is violated, and the phase narrows the interval ninefold without loss of validity.

Because whole-profile coverage was zero for every operator here and every method in Table 3, we compare operators by the error budget (Proposition 6). At *c* = 0, *µ* = 0.0380 was below both sources, because conflicting reads are reassigned to their lowest common ancestor instead of leaving half their mass on a box that excludes the truth (Corollary 2). At *c* = 1, *µ* = 0.0628 exceeded both sources, because each read places all its mass on one box. A larger *c* therefore gives narrower intervals and a larger wrong-lineage mass. The observed misses were well within the budget. Measuring a miss as the distance from the reported interval to the nearer endpoint of the interval truth, the worst clade at *c* = 1 missed by 0.0069 on average over samples, and the largest single-clade miss across all seven profiles and ten samples was 0.0188. Counting only clades with narrow, unviolated intervals, the phase at *c* = 1 resolved 95.3% of lineages to species or genus, whereas Kraken 2, Kaiju, their mixture and the phase at *c* = 0 or *c* = 0.5 resolved none at any of the three thresholds. On the 46.9% of reads on which both boxes contain the truth, the phase gave intervals one ninth as wide as those of Kraken 2, with *µ* = 0 and no clade violated, as pair safety predicts.

Two experiments in Appendix D.2 confirm the mechanism. Restricting the comparison to reads that both tools classify into nested boxes removes unclassified mass. All twenty-three profile-level settings still match the sharper source to six decimal places, while the phase reduces width by a factor of 4.7 with *µ* = 0 throughout. In strain-madness, reads nest more than twice as often, but the gains were smaller: a 1.4-fold reduction in width and 55.9% resolution to species or genus, because the intervals of the sources already miss the realised composition on about a third of the frame (31.3% for Kraken 2) before any operator is applied.

The final test concerns the lost pairing of Section 4.1: the information in the pairing can be measured by destroying it. In Figure 3, the read-to-read correspondence between the two sources is permuted for a fraction *π* of reads, with both marginals fixed, and every profile-level operator therefore receives identical inputs. Eq. (5) is invariant under this, and so is the quantum conflict index of Dong et al. [20], which does not change for any of the three communities even on a ±10% scale around baseline. The pair-level interval became 247 to 497 times wider, from at or below the sharper source to far above it, and was wider than the profile-level average once 5% of reads were permuted.

The same figure shows the mechanism: agreeing reads fell from about 0.95 of the total to 0.15, conflicting reads rose to about 0.84, and Eq. (10) reassigns conflicting reads to a lowest common ancestor. All three communities followed the same trajectory, which indicates a property of the construction. Because every marginal-only operator is unchanged when the pairing is permuted, this information is invisible at the profile level, and the distinction between the two levels is therefore substantive. Pairing alone is not sufficient: in community 1 at *π* = 0, with the pairing intact, the operator was still 4% wider than the sharper source.

### 6.4. Interference on a simulated quantum circuit

We test the three properties claimed for the circuit in Section 4.5: that it implements the read-level family, that its coherence can be detected (coherence witness, Proposition 7), and that the intervals remain valid under noise when box decoding is used (noise-robust decoding, Proposition 8). We also identify which ingredient of the circuit produces its gain. Every result is a simulation in Qiskit, by exact statevector or by Aer under an imposed noise model, on the frame of 29 nodes and 18 leaves with 5 register qubits and one control; implementation checks are in Supplementary Material Table S3.

The tensor product did not preserve containment on any of the 30 communities and sent on average 79% of the mass to the empty set. The cause is the independence assumption of the product, not the encoding: the product of nested clades is the finer clade, and no mass fell outside the clade family. At the narrowest phase *ĉ*_hi_ of the certified range (Proposition 3(ii)), the most favourable phase available without the truth, the label encoding still won on no community, as rigidity predicts. On 29 communities the certified range reduced to *c* = 0, where the operator is the plain average, and the circuit reproduced the closed form to within 1.1 × 10^−16^. On the remaining community the range was [−1, +1]; at its upper edge *ĉ*_hi_ = 1 (*θ*_*c*_ = 0) the profiles add in phase, but the encoding still did not win. The width of this row was 0.0052, close to the profile average in Table 4, and it retained containment on 26 of 30 communities, as did the pair-level rule at *c* = 1, but at three times its width. With the same leaf encoding but permuted pairing, the width rose to 0.5467, because the share of reads with conflicting boxes increased from 0.1% to 79% and their mass moved to their lowest common ancestors.

With pairing restored, the incoherent mixture and one coherent step realise Eq. (11) pairwise at *c*_eff_ = *k*^2^ and *k*, respectively, between the *c* = 0 and *c* = 1 endpoints. Across the 30 communities, the endpoint widths were 0.0055 and 0.0016, and the width was linear in *c* to within 4 × 10^−6^ over six points. Read-weighted *c*_eff_ values of 0.136 and 0.351 predicted widths of 0.0050 and 0.0042, against measured widths of 0.0051 and 0.0042. Both rows use the same states and reads, and coherence alone therefore narrowed the width by 0.0009 (17%), without changing the number of wins. Amplification removed the (1 + *k*)/2 limit and reproduced Eq. (11) at *c* = 1 in width, coverage and wins across all 30 communities. The common phase of Eq. (22) reached *w* = 1 to within 3.8 × 10^−14^ on all 23 pairs. Because *τ*^*^ is not an integer for any overlap in the frame, each pair needs all ⌈*τ*^*^⌉ rounds. Solving for the phases round by round reached every *c* ∈ {0, 0.5, 0.9, 1} on every pair to within 2.3 × 10^−14^ (Appendix B.4), and the circuit therefore realises the family and not only its endpoint. Calibration on ten held-out communities, without test truth, selected *c*_cal_ = 0.5 for coverage and 0.9 for wins. Neither improved on the default *c* = 1, which dominated 0.9 (Supplementary Material Section S2.6). The oracle *c*^*^ in Table 4 retained coverage on all 30 communities at the width of *c* = 1, which suggests that a better truth-free selector would be useful.

The coherence witness behaved as Proposition 7 predicts. For the coherent circuit, *P* (control = 0, leaf ∈ *F*) followed 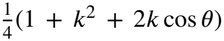 to 5.1 × 10^−15^ on all 23 distinct nested pairs. The difference between its values at *θ* = 0 and *θ* = *π* equalled 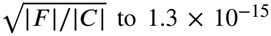, and the fringe therefore recovered the intended overlap. An incoherent preparation of the same states showed no dependence on *θ* (swing below 2.3 × 10^−16^). At every noise level the amplitude stayed below ‖*ρ*_01_‖_1_ computed from the density matrix, as the proposition requires, and the measured amplitude is therefore a valid lower bound on the coherence of the device.

Under depolarising noise, the decay of the amplitude depended on the gate count of the pair, not on *k*. For the 17 pairs requiring general state preparation (207–422 CZ gates at optimisation level 1 without a coupling map), the amplitude halved at rates *p* between 1.2 × 10^−3^ and 2.6 × 10^−3^. The product of the halving rate and the CZ count was 0.53 across the pairs (coefficient of variation 0.9%). The six dyadically aligned pairs need at most four CZ gates and retained 0.97 of their amplitude at *p* = 5×10^−3^. At most 194 shots per phase setting were enough to resolve the witness at five standard errors up to *p* = 10^−4^, and four times as many up to *p* = 3 × 10^−4^ (Table B.1).

With depolarising rates *p* on two-qubit gates and *p*/10 on one-qubit gates, the mean fine-box probability of the matched schedule was 1 without noise and fell to 0.948, 0.623 and 0.227 at *p* = 10^−4^, 10^−3^ and 5×10^−3^, respectively. Both circuits were transpiled at optimisation level 3 with a linear coupling map, for the simulations and the gate counts. Amplification gave narrower intervals than one coherent step up to *p* = 3 × 10^−4^ but wider intervals from *p*^*^ = 10^−3^, where the error added by the extra rounds needed for *w* = 1 outweighed the gain in width. The choice therefore depends on the device: amplification is preferable up to *p* = 3 × 10^−4^ and one coherent step from *p* = 10^−3^, and either remains valid under box decoding. By noise-robust decoding (Proposition 8(i)), coverage under box decoding cannot fall below that at *c* = 1, and the simulations agreed: minimum coverage was 26/30 across all sixty rate, run-count and schedule combinations, exactly matching *c* = 1, while width grew from 0.0016 to 0.0088. When the measured leaf was taken at face value, whole-profile containment was lost on all 30 communities by *p* = 10^−4^, although the result matched box decoding exactly at *p* = 0 (Figure 5c).

**Figure 5:**
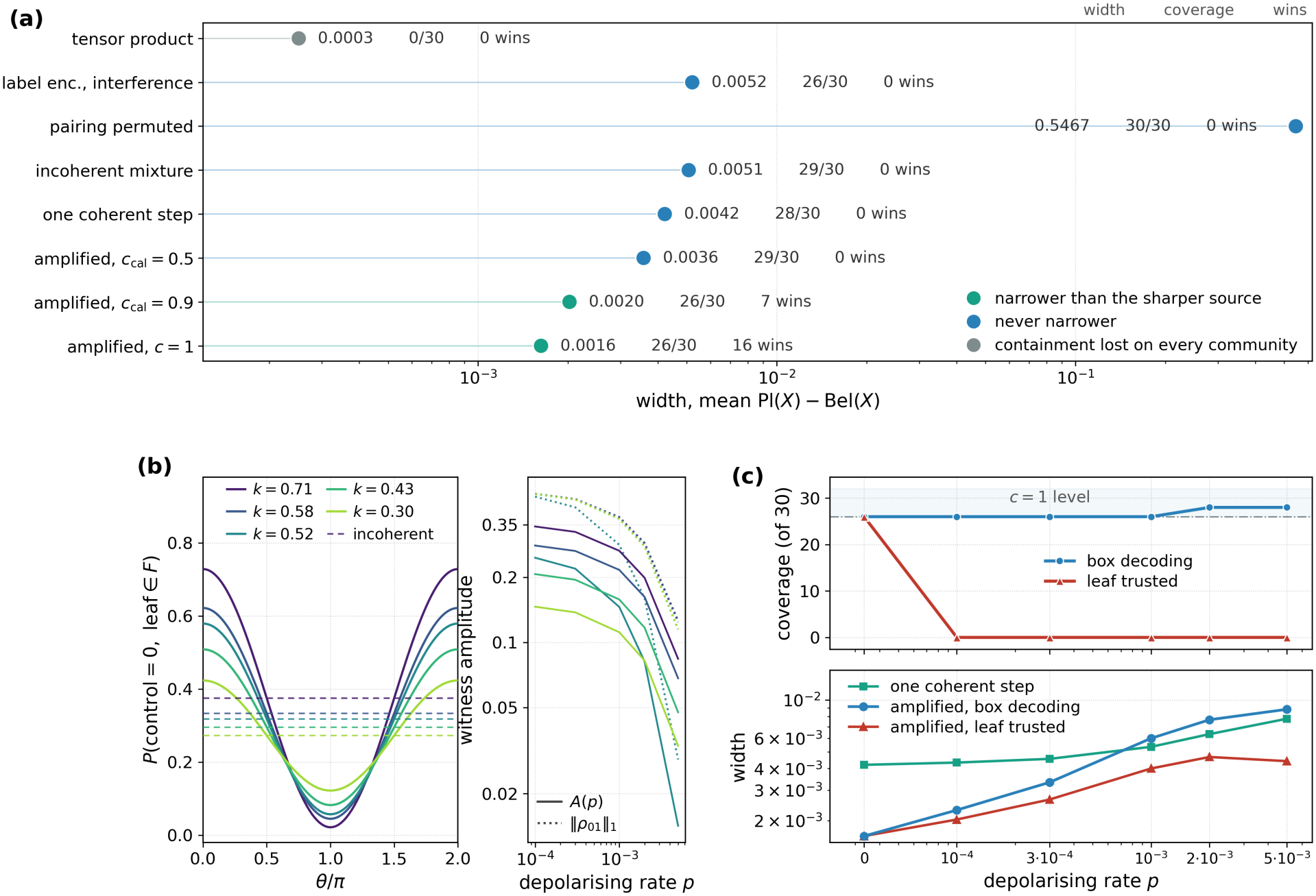
Frame interference on a simulated circuit (Qiskit statevector, and Aer under an imposed noise model in (b) and (c)), on the frame of 29 nodes and 18 leaves. (a) Width and whole-profile coverage for the rows of Table 6, in the measures of Table 4; grey marks the row that loses containment on every community, green the rows narrower than the sharper source. (b) The coherence witness of Proposition 7: *P* (control = 0, leaf ∈ *F*) against *θ*, coherent (solid) against an incoherent preparation of the same states (dashed), one pair per overlap *k*; the incoherent level (1 + *k*^2^)/4 differs per *k*. At right, its decay under depolarising noise against the bound ‖*ρ*_01_‖_1_. (c) Whole-profile coverage and width under depolarising noise; every curve is box-decoded (Definition 3) except leaf trusted, which is narrower only because it is not valid. The rate axis is categorical, with *p* = 0 at the left edge.

Coherent errors preserved the ordering: offsetting every phase of the matched schedule by up to 0.1 rad left coverage at 26/30 and increased width from 0.001625 to 0.001660. The offset lowered *w* below 1 approximately quadratically, which widened the interval, as Proposition 8(i) requires. Relative to an offset of ε = 0.01, 1−*w* grew by factors of 9.0 at ε = 0.03 and 97.8 at ε = 0.1, against quadratic predictions of 9 and 100. At ε = 0.1, the 0.44% drop in *w* widened the interval by only about 3.5 × 10^−5^, because strictly nested cells contain only 5.5% of reads. For variance control, 64 runs per cell were enough to bring the width within 10^−4^ of its expectation, compared with 170 nested reads per cell in the one-step rows after runs whose control returned 1 were discarded. The amplified circuit has no control qubit.

**Table 6.**
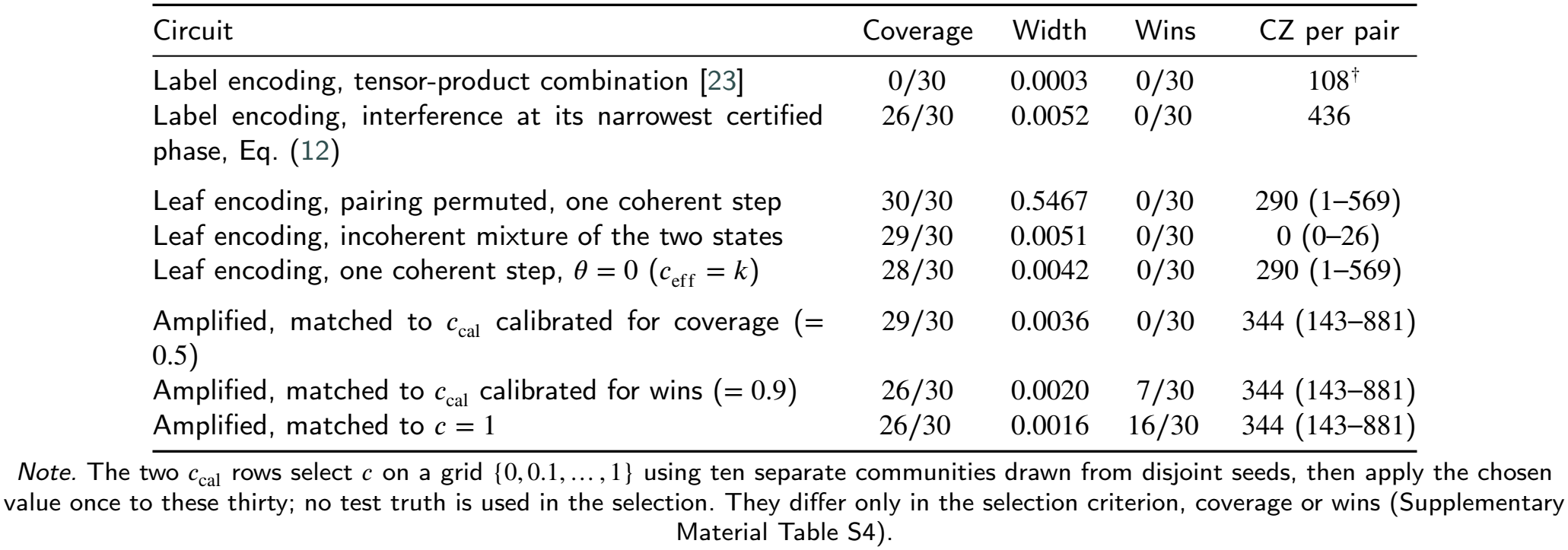
Where the gain of the circuit comes from. Each row adds one ingredient, on the 30 communities of Table 4: *coverage* counts the communities whose whole profile the interval contains, taken as the smallest over 20 decodings for rows decoded run by run; width is the mean of Pl(*X*) − Bel(*X*) over the frame; *wins* counts communities narrower than the sharper source with coverage kept. CZ counts are per strictly nested pair after transpilation at optimisation level 3 on a linear coupling map, the settings the width and noise simulations of this subsection also use; the coherence witness is simulated without a coupling map, where the same pairs need 207 to 422 CZ, median and range, except ^†^, one combination of the two whole profiles on 3*n* = 54 qubits, because the tensor product does not work pair by pair.

| Circuit | Coverage | Width | Wins | CZ per pair |
|---|---|---|---|---|
| Label encoding, tensor-product combination [23] | 0/30 | 0.0003 | 0/30 | 108<sup>†</sup> |
| Label encoding, interference at its narrowest certified phase, Eq. (12) | 26/30 | 0.0052 | 0/30 | 436 |
| Leaf encoding, pairing permuted, one coherent step | 30/30 | 0.5467 | 0/30 | 290 (1–569) |
| Leaf encoding, incoherent mixture of the two states | 29/30 | 0.0051 | 0/30 | 0 (0–26) |
| Leaf encoding, one coherent step, *θ* = 0 (*c*<sub>eff</sub> = *k*) | 28/30 | 0.0042 | 0/30 | 290 (1–569) |
| Amplified, matched to *c*<sub>cal</sub> calibrated for coverage (= 0.5) | 29/30 | 0.0036 | 0/30 | 344 (143–881) |
| Amplified, matched to *c*<sub>cal</sub> calibrated for wins (= 0.9) | 26/30 | 0.0020 | 7/30 | 344 (143–881) |
| Amplified, matched to *c* = 1 | 26/30 | 0.0016 | 16/30 | 344 (143–881) |

*Note.* The two *c*<sub>cal</sub> rows select *c* on a grid {0, 0.1, … , 1} using ten separate communities drawn from disjoint seeds, then apply the chosen value once to these thirty; no test truth is used in the selection. They differ only in the selection criterion, coverage or wins (Supplementary Material Table S4).

Gate counts were obtained from the simulated circuits, with range preparation (Supplementary Material Section S2.4), optimisation level 3 and a linear coupling map. Matched pairs used 143–881 CZ gates (median 344) at depths of 377–2387. Each pair prepares its coarse box 2*J* +1 times: the six dyadically aligned pairs used 143 CZ gates, and the ten that require three rounds used 881. One coherent step prepares both boxes under control only once; it used 1–569 CZ gates (median 290) and was cheaper on 22 of the 23 pairs. Amplification therefore requires more gates to reach *w* = 1 and the narrower width. By Proposition 9, only the 23 distinct box pairs underlying the 587 strictly nested cells need the device, and these cells contain 5.5% of reads (median 3.5% by community).

### 6.5. Extension to the functional axis

We test the support limit of profile-level fusion (Remark 2) on a joint frame. Section 6.3 concerned how far down the taxonomic tree two classifiers resolve a read. A central question in metagenomics, however, is which taxa contain which genes, a question posed on the product frame Taxon × Gene. Moving to this frame changes three things. First, each community has about 39,000 (clade, gene) propositions over 42 clades and 3,175 gene families, instead of a few dozen clades. Second, Kraken 2 constrains only the taxon and HUMAnN 3.9 mainly the gene, and their boxes can therefore intersect without either containing the other. Third, by Remark 2, profile-level fusion cannot recover specific joint propositions: neither source assigns mass to any specific *X* × *Y*, and 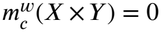 at every phase. The product of the marginals does assign joint mass, but it treats calls as independent across reads and pairs every call of one source with every call of the other. On the taxonomic frame of Table 6, the product sent 79.45% of the mass to the empty set. Read-level pairing, as in Section 4.4, must therefore be preserved to recover the joint propositions of interest.

The second change distinguishes the two operators in Section 4.4. On a single laminar axis, boxes intersect if and only if one contains the other, and Eq. (10) and frame interference therefore coincide. On the product frame, Kraken 2’s cylinder (*T*, Ω_gene_) and HUMAnN’s cylinder (Ω_tax_, *G*) intersect exactly at the leaf (*T, G*), but neither contains the other. Eq. (10) treats this as a conflict and reassigns the read to the lowest common ancestor, here the whole frame, which discards both calls. Frame interference instead has 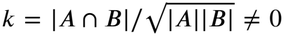 and projects onto (*T, G*). Only frame interference preserves the joint proposition.

Figure 6 shows the argument on the joint frame, with one cell per statement “gene family *Y* is present in clade *X*”. Kraken 2 fills no cells by construction: a box spanning the entire gene axis cannot fit inside a single cell. HUMAnN and every profile-level rule fill exactly the cells whose carriers lie within one clade, illustrating Remark 2. The three families show why the joint frame matters. A family present in every species gives no information about which species contains it, and for a family unique to one species, taxonomy alone gives the answer. Between these extremes is *aadA*, which encodes an aminoglycoside adenylyltransferase that confers streptomycin and spectinomycin resistance [34]. It occurs in three of the four species, whereas its variant *aadA*1 occurs in one. Because *aadA* cassettes move on class 1 integrons and their plasmids [35], taxonomy alone cannot show which strains carry the gene. Only the joint frame can pose that question. Counting filled cells is misleading. The product of the marginals fills the most cells, because pairing every taxonomic call with every functional call spreads the mass of each read across all possible pairs; its belief reaches many cells but matches the realised share in none, and one cell receives no belief despite a non-zero realised share. Read-level fusion fills fewer cells but matches the realised share in nine, because pairing the two boxes of the same read preserves its full mass.

**Figure 6:**
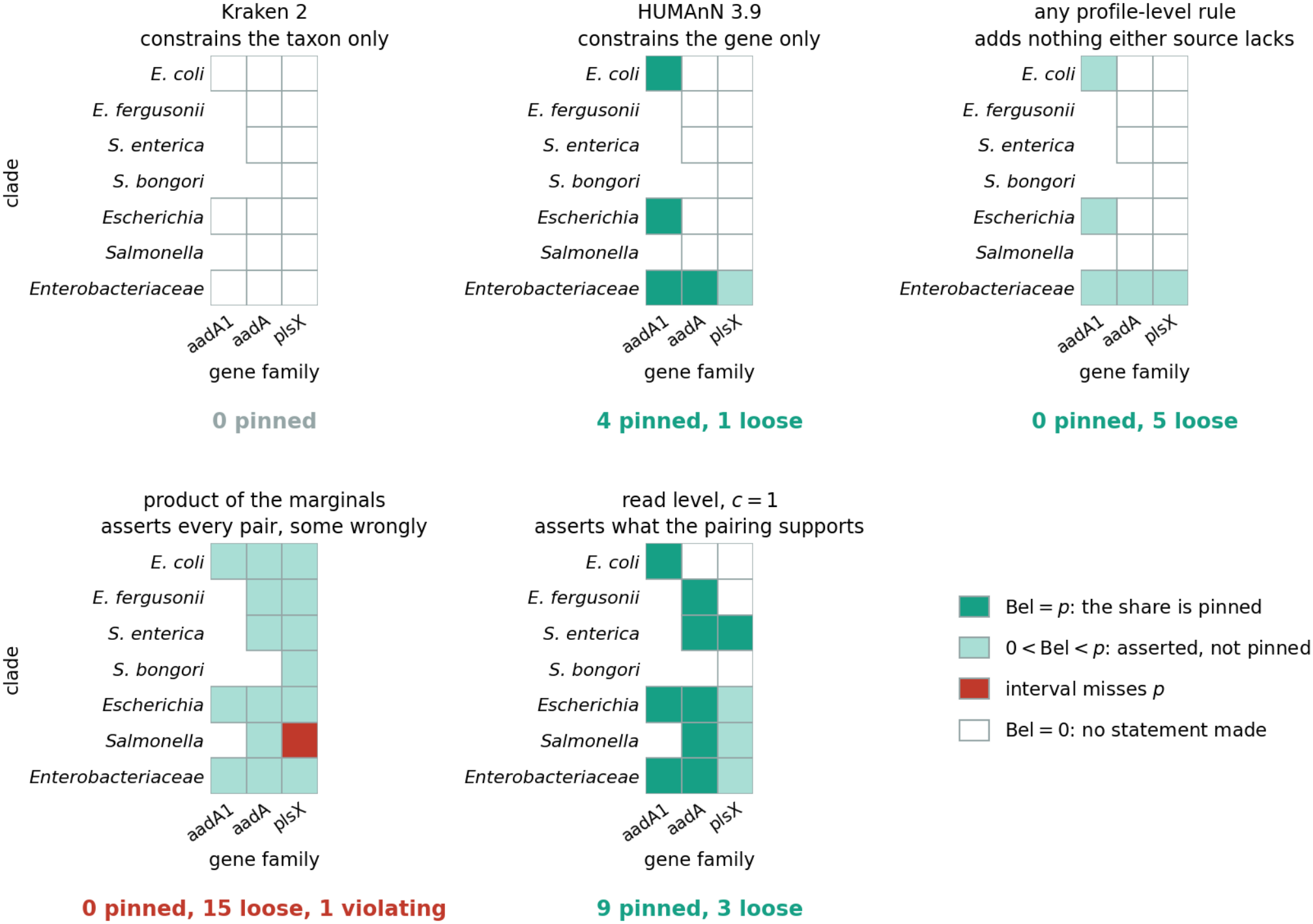
Which joint statements each rule can make, and how firmly. A cell is the proposition “gene family *Y* is present in clade *X*”: dark where belief reaches the realised share, pale where the rule assigns the pair some belief, but less than the realised share, red where the interval misses the share. Because a box spanning a whole axis is never contained in a cell, a source supports only the pairs that its own coordinate isolates, and every profile-level rule repeats HUMAnN’s cells with belief diluted by the averaging (Remark 2). The product of the marginals assigns belief to the most pairs, because it treats the coordinates as independent across reads, but matches the realised share in none. Gene presence is taken from the ChocoPhlAn pangenomes: *plsX* is present in all four species, the aminoglycoside adenylyltransferase *aadA* [34] in three, and the variant *aadA*1 in *E. coli* alone.

Across the 15 communities, the two tools jointly placed 269,817 reads, and 29.6% of them were resolved on both axes and could therefore support a joint statement. These reads give the (clade, gene) propositions described above, and the error budget transfers to them unchanged: Proposition 6 is stated for an arbitrary frame, and the bound that applies to the taxonomic intervals of Section 6.3 applies to these as well. Supplementary Material Section S4.3 reports the intervals themselves, by rank of support, with the phase compared with both of its endpoints. The circuit cost of this frame depends on the number of taxa that contain each gene family, not on the size of the frame. A family present in *s* taxa gives a coarse box *s* times as large as the fine one, hence 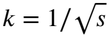 and a number of rounds given by Eq. (16). Across the 4,341 families here, the distribution of *s* is skewed enough that no family needs more than two rounds, and 36.0% need no phase. Supplementary Material Section S4.4 gives the schedule, the gate budget and the register width.

## 7. Conclusions and future work

We asked what can be said about the composition of a metagenomic sample when many reads are assigned only to a genus or a higher clade, and how two classifiers can be combined without losing that statement. Treating each classifier’s lowest-common-ancestor assignment as a set of possible origins for a read yields belief–plausibility intervals directly from standard classifier outputs. The intervals contain the realised taxonomic profile if every set contains the read’s true origin (Proposition 1); otherwise, the deviation from containment is at most the total mass of the sets that exclude the true origin (Proposition 6). With one genus withheld from the reference, the intervals contained the entire realised profile in 0.98 of replicates, whereas the probabilistic intervals contained it in none. On the ten CAMI II marine samples, per-taxon coverage was 0.90, against 0.48 for bootstrap intervals.

The fusion result is about where the interference is placed. Between whole profiles, the only admissible phase is discounting, and no profile-level rule, quantum-inspired or not, gave valid intervals narrower than those of the sharper source. Pairing the two assignments of each read changes this, because mass can then be moved from the coarser box to the finer one while containment is preserved, provided that both boxes contain the read’s true taxon. Over all reads of the ten CAMI II marine samples, the read-level interval was 12.6 times narrower than that of the sharper classifier, a width that no weighting or discounting of profiles attained, and the larger wrong-lineage mass remained within the bound of Proposition 6. On the 46.9% of reads that neither classifier misassigned, the interval was nine times narrower, with no clade violated. The same construction gives joint statements about which taxa contain which gene families, and such statements can be made only at the level of reads.

We implemented the phase as a rotation in a simulated circuit whose register indexes the leaves of the taxonomic tree, and the circuit reproduced the read-level rule to numerical precision. A coherence witness detected the interference with fewer than 200 shots per setting. With each shot decoded into one of the two boxes of its read, device noise widened the intervals but did not reduce coverage below that of the noise-free rule. All circuit quantities have closed-form classical expressions, and we claim no quantum computational speed-up.

The evaluation covered one classifier pair (Kraken 2 and Kaiju) and 20 samples across two CAMI II regimes. For other classifier pairs, the main effort lies in aligning the database taxonomies with the gold standard. The oracle phase *c*^*^ was selected with ground truth, whereas the settings *c* = 0 and *c* = 1, which give the CAMI II results above, require none. In simulation, amplification outperformed a single coherent step only at two-qubit error rates up to 3 × 10^−4^. Read-level interference is possible because boxes are encoded as states over the leaves of the frame, and nested or overlapping boxes are then non-orthogonal. Prior quantum and complex evidence theories instead assign each subset an orthogonal basis state or a separate complex coordinate [7, 36]. The closest related work reverses this mapping and interprets quantum probabilities as Dempster–Shafer probabilities on the lattice of subspaces [22].

The first direction for future work is theoretical. The operator mixes conjunctive and disjunctive rules for each read, a strategy previously interpreted as expressing uncertainty about source relevance [37]. For non-orthogonal frames, three questions remain: how the boxes’ Gram matrix governs interference among *n* sources, which axioms characterise containment-preserving operators, and whether truth-free measures, such as the conflict rate, can guide the choice of phase. The second direction is joint inference of antimicrobial resistance genes and their hosts. Resistance genes are catalogued in a non-tree ontology [38] and can move between hosts on plasmids and other mobile genetic elements [39]. Proximity ligation and long-read sequencing can establish gene–host associations for evaluation [40, 41]. Proposition 6 applies to arbitrary frames; the remaining task is to define a frame of hosts with an open leaf for hosts absent from the reference. The third direction is hardware testing. Decoding each run into a box of its read is a property of the readout, not of the simulator, and it can therefore be tested on small frames with current noisy quantum devices [42]. At present error rates, a single coherent step would be preferable to amplification for these tests.

## Data availability

All inputs are public. The 20 CAMI II samples, gold-standard read assignments, and 8 January 2019 taxonomy snapshot are at https://frl.publisso.de/data/frl:6425521. The released accession lists identify the reference genomes and proteins from RefSeq release 91 (https://ftp.ncbi.nlm.nih.gov/genomes/all/). We built Kaiju from commit 570830d (https://github.com/bioinformatics-centre/kaiju) and Kraken 2 from release v2.1.6.

We evaluated one classifier pair because rebuilding databases is costly. Both classifiers require the 2019 taxonomy because current databases include genomes CAMI II deliberately excluded. In Kaiju alone, 546 post-snapshot taxa account for 4.31% of indexed proteins; hits to those taxa would be counted as classifier rather than reference errors. From 44,962 candidate assemblies, we retained 17,339 genomes and their proteomes (121 GB), yielding 35,022 indexed sequences across 2,095,954 tree nodes. Kraken 2 needs at least 31.2 GiB to build its hash table; Kaiju’s FM-index and BWT occupy 26.1 and 18.2 GiB, respectively. Downloading, dereplicating, and building took over six days on a machine with 80 CPU cores and 128 GB of RAM. Classifying 2×10^7^ read pairs (73 GB compressed) produced 43.9 GB of per-read assignments.

The simulated product frame (Section 6.5) also uses fixed references. HUMAnN 3.9 requires ChocoPhlAn `v201901` (16 GB) and MetaPhlAn markers `vJun23` (23 GB), rejecting profiles from other versions. This keeps the gene and taxon axes aligned to the 2019 reference vintage. We scored the 15 simulated communities with these references, UniRef90 (2019_01; 34 GB), UniRef mapping tables (2.6 GB), MetaPhlAn 4.1.1, bowtie2 2.5.5, and DIAMOND 2.1.24. The nucleotide search retains all tied hits rather than assigning one gene family per read, as HUMAnN does by default. We resolve gene truth against the species pangenome instead of all of UniRef90: ChocoPhlAn pools strains, so one gene can have multiple centroids and direct identifier comparisons can falsely report mismatches.

The implementation is public at https://github.com/tungtokyo1108/QEFMeta.

## Declaration of generative AI and AI-assisted technologies in the writing process

During the preparation of this work the authors used Claude Pro to improve the readability and language of the manuscript. After using this tool, the authors reviewed and edited the content as needed and take full responsibility for the content of the publication.

## CRediT authorship contribution statement

**Tung Dang:** Conceptualization, Methodology, Software, Validation, Formal analysis, Visualization, Writing – original draft, Writing – review & editing. **Artem Lysenko:** Conceptualization, Methodology, Investigation, Supervision, Writing – review & editing. **Tatsuhiko Tsunoda:** Conceptualization, Methodology, Investigation, Supervision, Funding acquisition, Project administration, Writing – review & editing.

## Appendix A. Supporting material for Section 3

### Appendix A.1. Frame construction

A node with exactly one child denotes the same subset of Ω as that child. Monotypic genera and unranked intermediate clades produce many such nodes in standard taxonomies. Since a mass function is defined on subsets, Γ(*u*) = Γ(*v*) for *u* ≠ *v* would make Eq. (1) assign mass twice to one focal element. We contract every unary chain and sum the masses along it, and call the result a reduced frame.

Indexing Ω by a depth-first traversal of *T* makes every clade a contiguous interval of leaf indices, for a tree of any arity and shape. The consequence used later is that every clade state |*F*_*A*_⟩ is then a uniform superposition over an index range (Supplementary Material Section S2.4); Section 4.5 uses that property and nothing else about the taxonomy. The traversal fixes an arbitrary left–right order among siblings, and Supplementary Material Section S4.1 shows that no reported quantity depends on it.

Contraction changes depth, as does any binarisation of a multifurcating taxonomy; depth in the reduced frame is therefore not taxonomic rank.

### Appendix A.2. When the premise fails

A proposition whose premise does not hold for the software gives no guarantee for it, and we therefore parameterise the failure.

#### Corollary 3

(robust containment). *If* α *violates the LCA property on at most a fraction* ε *of reads, then* Bel(*A*) − ε ≤ *p*(*A*) ≤ Pl(*A*) + ε *for every A* ∈ F.

*Proof*. A read counted by Bel(*A*) but not by *p*(*A*) has Γ(α(*r*)) ⊆ *A* and *τ*(*r*) ∉ *A*, so it violates the LCA property, and there are at most ε |*R*| such reads. A read counted by *p*(*A*) but not by Pl(*A*) has *τ*(*r*) ∈ *A* and Γ(α(*r*)) ∩ *A* = ∅, and also violates.

The fraction of reads on which two classifiers return disjoint clades gives a lower bound on ε_1_+ε_2_ that is computable without knowledge of *τ*: a read with disjoint clades violates the LCA property in at least one source. Supplementary Material Section S4.2 reports it. Reporting [Bel −ε, Pl +ε], however, requires an upper bound: the observable disagreement between classifiers can show that the guarantee is at least this weak, but never that it is strong enough. An upper bound could be obtained from a spike-in mock community of known composition, for a given library preparation and database. We do not estimate one, and the intervals we report are therefore the raw [Bel, Pl] of Proposition 1.

The correction in Corollary 3 is additive on an absolute scale. Against complete databases, Kraken 2 violates the LCA property for 0.016%–0.207% of reads, mainly *E. coli* reads assigned to *Shigella*. With ε ≈ 0.002 and a relative abundance of 0.001, the robust lower endpoint is negative and the interval is uninformative. At genus level, where the width is about 0.055, the ratio of ε to the width is about 4%.

We therefore regard the widened interval as a genus-level tool and do not characterise its performance for rare taxa.

### Appendix A.3. Evidential quantities and admissible point estimates

On a reduced taxonomic frame, belief and plausibility are obtained by two traversals [8, 9]:

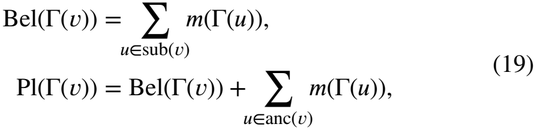

both at *O*(*n*). Their difference, the interval width or ignorance

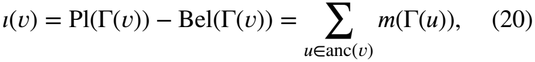

is the fraction of reads placed in a clade containing *v* without being resolved to *v*. Because that sum runs over ancestors, every child of a node has identical ignorance, and we therefore report read-weighted quantities and the full distribution of assignment ranks rather than a per-taxon summary of *ι*.

#### Remark 3

(admissibility). A probability distribution of the form *P* (ω) =∑_*A*_ *m*(*A*)*w*_*A*_(ω), with each *w*_*A*_ supported on *A* and summing to one, satisfies Bel({ω}) ≤ *P* (ω) ≤ Pl({ω}). This is the inclusion direction of the standard characterisation of the credal set of a belief function [5, 14, 43] and we claim no novelty for it.

Uniform weights give the pignistic transform BetP(ω) = ∑_*A*∋ω_ *m*(*A*)/ |*A*| [14], and Bracken’s weights give another instance provided its reassignment neither discards reads nor moves them across clades. Both are admissible by Remark 3, and the admissibility criterion therefore does not distinguish between them. We use Bracken, because uniform splitting ignores the sequence evidence that distinguishes the species under a clade and places mass on species that contributed no reads. Bracken applies a minimum read threshold and drops reads assigned at ranks with no species beneath them in the database. Discarding reads changes the denominator, and the hypothesis of Remark 3 is therefore a condition to be checked for each run, not a property of the software. In our communities the root mass was 0.00051 and no read was discarded, and the condition therefore held on these runs; we have not checked it in a regime in which the threshold discards reads.

### Appendix A.4. Interval intersection and its conflict test

#### Definition 4

(interval intersection). *L*(*A*) = max(Bel_1_(*A*), Bel_2_(*A*)) *and U*(*A*) = min(Pl_1_(*A*), Pl_2_(*A*)) *for every clade A*.

This is the probability-interval operation of De Campos et al. [33] restricted to a laminar family. The pair (*L, U*) is an interval-valued capacity, which is not in general a belief function: superadditivity can fail across a partition, and (*L, U*) should therefore not be described as a fused belief function. Containment is immediate since the realised composition lies in both credal sets, and the cost is *O*(*n*).

Two consequences follow, both measured in Supplementary Material Section S4.2. First, *L* takes its value from the source with the larger belief and therefore inherits the LCA violations of that source. The guarantee of Proposition 1 then transfers to (*L, U*) only when *both* sources satisfy the premise, whereas the pair-level operator requires it of one source and a condition on the other (Proposition 5). Second, (*L, U*) and the read-level profile are ordered, and only conflicting reads can break this order. No phase can be applied to (*L, U*), because there is no mass function for Eq. (11) to interpolate.

#### Remark 4

(nesting). Let *m*_∩_ be the read-level profile, Eq. (11) at *c* = 1. If no read has disjoint boxes, then *L*(*X*) ≤ Bel_∩_(*X*) and Pl_∩_(*X*) ≤ *U*(*X*) for every clade *X*.

*Proof*. If the two boxes of a read intersect, its fused box at *c* = 1 is *A*(*r*) ∩ *B*(*r*), which lies inside each. A read counted by Bel_*j*_(*X*) has its source-*j* box inside *X*, hence its fused box inside *X*, so Bel_∩_(*X*) ≥ Bel_*j*_(*X*) for *j* = 1, 2. A read counted by Pl_∩_(*X*) has its fused box meeting *X*, hence each source box meeting *X*, so Pl_∩_(*X*) ≤ Pl_*j*_(*X*) for *j* = 1, 2.

The remark does not require the LCA property. A read whose boxes are disjoint is reassigned by Eq. (10) to the smallest clade containing both, which can remove it from Bel_∩_(*X*) and add it to Pl_∩_(*X*). This is the only way in which the read-level interval can leave (*L, U*), and it occurs only on reads for which at least one source is wrong.

The per-clade conflict test of this operator is incomplete, and a tightening based on reachability corrects it. Supplementary Material Section S1.1 gives the counterexample, the tightening and its check against an exact linear-programming oracle.

## Appendix B. Supporting material for Section 4

This appendix contains the scope of the quantum claims (Appendix B.1), the frame condition and the proofs for the profile-level family (Appendix B.2), the derivation of the width law and the proofs for the pair-level operator (Appendix B.3), and the circuit proofs, the phases of the amplification rounds, the shot budget of the witness and the algorithm (Appendix B.4). Circuit construction, gate counts, noise and calibration are described in Supplementary Material Section S2.

### Appendix B.1. Scope of the quantum claims

Section 4.1 encodes *m*_*j*_ by 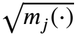 on a register indexed by focal elements, and the only modelling freedom added by the encoding is therefore the phase difference. Two separate points limit what can be claimed for this encoding.

The first is a limitation of pure-state encodings. For 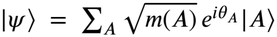 the relative-entropy coherence *C*_*r*_(*ρ*) = *S*(*ρ*_diag_)−*S*(*ρ*) [29], taken in the basis { |*A*⟩ }, equals *H*(*m*) for every choice of phases, and the phases therefore contain no information that this measure can detect. This is the observation of Zhou et al. [25, Remark 2], made exact by applying *C*_*r*_ to a pure state. It does not apply to the mixed-state construction of Deng et al. [7]. The value of our phase must therefore be shown by its effect on the fused interval, as in Sections 4.2 and 4.4, not by a resource measure on the state.

The second point is that every quantity we evaluate on a circuit has an exact classical algorithm. The circuit results therefore show that the encoding is implemented correctly and what it costs; they show nothing about the operator itself, whose validity is proved classically, and we claim no quantum computational speed-up. The witness of Proposition 7, *P*_0_ − *P*_*π*_ = *k*, detects coherence between the two prepared states, but it does not make the fused output non-classical, because that output is always a classical mass function. At *w* = 1 the amplified circuit outputs |*F*_fine_ ⟩, a state that can be prepared directly with *O*(*q*) gates (Supplementary Material Table S2). The amplified circuit is therefore a constructive realisation of Lemma 2, not a cheaper route to it; its contribution is the rest of the family, any *c* with *w* = (1 + *c*)/2 ≥ *k*^2^, from one construction.

### Appendix B.2. Frame condition and proofs for the profile-level family

Section 4.2 gives the admissible interval of a pair in closed form. This subsection proves the propositions of that section. Supplementary Material Section S2.2 converts the admissible interval into an angular window and gives its truth-free version.

#### Non-degenerate frames

Proposition 2 and Corollary 1 assume the following mild condition, which is needed only for negative phases.

##### Definition 5

(non-degenerate frame). *A laminar frame is* non-degenerate *if for every leaf a there exists a clade with at least two leaves that does not contain a*.

For example, a taxonomy whose root has two children, each with at least two leaves, is non-degenerate; all frames in this paper are.

##### Remark 5.

Non-degeneracy matters only for negative phases and is not a proof artefact: it is used in exactly one step of the proof below. On a flat frame (Ω and its singletons, as in benchmarks with unstructured labels), the negative-phase counterexample does not exist, and suppressive singleton schedules did not violate containment in 4,000 sampled pairs (Supplementary Material Section S2.7). The characterisation applies to structured frames.

*Proof of Proposition 2. Sufficiency*. If *c*_*A*_ = 0 for all proper clades, then the numerator of (6) is 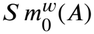 for *A* ≠ Ω and 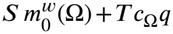 for Ω, with total *S* + *T c*_Ω_*q*, yielding (7). If *c*_Ω_ ≥ 0 then α ∈ (0, 1], so 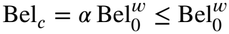 and 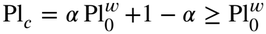 on every proper clade. Since 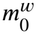 satisfies containment by Lemma 1, so does 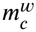.

#### Necessity

In both counterexamples, the sources share exactly one focal element; all other schedule values multiply zero and are irrelevant.

#### Positive phase on a proper clade

Let *c*_*A*_ > 0 with *A* ≠ Ω. Choose a leaf *r* ∉ *A* and *δ* ∈ (0, 1), and set *m*_1_ = (1 − *δ*)*δ*_*A*_ + *δδ*_Ω_, *m*_2_ = (1 − *δ*)*δ*_*A*_ + *δδ*_*r*_, with *p* placing 1 − *δ* on the leaves of *A* and *δ* on *r*. Then both satisfy containment for *p* and share only *A*, but

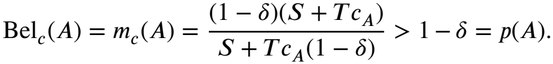

#### Negative phase anywhere

Let *c*_*A*_ < 0 for some clade *A* (possibly Ω). Take a leaf *a* ∈ *A* and, by non-degeneracy, clades *R*_1_ ⊊ *R*_2_ with *a* ∉ *R*_2_. Set 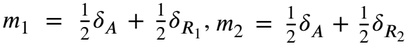, with *p* placing 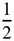 on *a* and 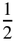 on a leaf of *R*_1_. Both satisfy containment for *p* and share only *A*, but since *A* is the only focal element meeting {*a*},

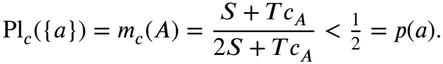

Non-degeneracy is used only in this negative-phase counterexample, as Remark 5 records.

*Proof of Corollary 1*. A uniform *c* > 0 places a positive phase on every proper clade, and a uniform *c* < 0 a negative phase on every clade; both are excluded above. At *c* = 0 the family is 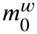, admissible by Lemma 1.

*Proof of Proposition 3*. (i) Summing Eq. (6) over focal elements contained in, or meeting, *X* gives 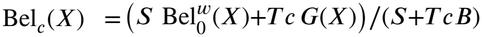 and 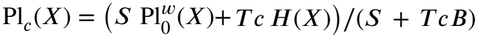 . Multiplying the containment inequalities by the positive denominator gives Eq. (8). At *c* = 0 they reduce to 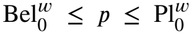, which holds by Lemma 1. (ii) Under the LCA property *p* ∈ *P*(*m*_1_) ∩ *P*(*m*_2_), so *L* ≤ *p* ≤ *U* [16]. The replaced constraints enforce Bel_*c*_ ≤ *L* ≤ *p* and Pl_*c*_ ≥ *U* ≥ *p*, and are therefore stronger. At *c* = 0, 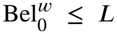 and 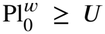 because a weighted average lies between its terms.

#### Sources with no shared proper clade

When the two sources share no proper clade, every constructive phase is admissible, and the lower end of the admissible interval has a closed form.

##### Corollary 4

(complementary sources). *If the two focal families share no proper clade, then c*_hi_ = 1: *every constructive phase preserves containment. The fused function is then Eq. (7) with c*_Ω_ = *c, and c*_lo_ *is the phase at which* α *reaches*

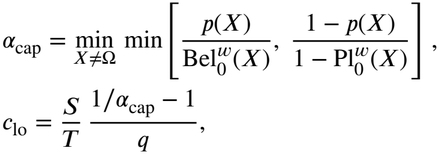

*the minimum running over proper clades and omitting terms with a zero denominator*.

*Proof of Corollary 4*. With no shared proper clade, *g* vanishes except at Ω, so *G*(*X*) = 0, *H*(*X*) = *B* = *q*, and the left-hand coefficients in Eq. (8) are −*T pq* ≤ 0 and *T q*(1 − *p*) ≥ 0. Neither constraint bounds *c* from above. The uniform phase then acts only through Ω, so the computation of Proposition 2 gives Eq. (7), and solving 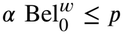 and 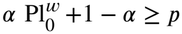 for α gives the stated edge.

### Appendix B.3. The width law and its conditions

Section 4.3 states Eq. (9), its monotonicity and the bound that follows from it. This subsection gives the derivations, two conditions of the law that are easily violated in an implementation and, at the end, the proofs for the pair-level operator.

The rescaled form *m*_*c*_(*S*) = *m*_0_(*S*) (1 +*c*χ(*S*))/(1 +*cB*) follows by dividing Eq. (5) at equal weights by 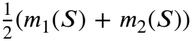,and the identity *B* =∑_*S*_ *m*_0_ (*S*)χ(*S*) by substituting 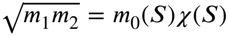 into the definition of *B*. On a laminar frame two focal elements either nest or are disjoint, and a focal element *S* therefore contributes to the width of a proposition *A* exactly when *A* ⊊ *S*, which gives Eq. (9).

The rescaled form also shows that a positive phase does not raise all masses. For any weights, 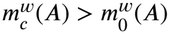 if and only if 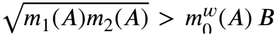, which at equal weights is χ(*A*) > *B*. Since *B* is the *m*_0_-weighted mean of χ, focal elements with above-average agreement receive more mass and the others less; the phase redistributes mass and does not inflate it.

Both the numerator and the denominator of Eq. (9) are linear in *c*, and the derivative is therefore [∑_*S*_ *m*_0_(*S*)*n*(*S*)(χ(*S*)− *B*)] / [(1 + *cB*)^2^ |𝒜|], whose numerator does not depend on *c*. The width is therefore monotone over the whole range, not merely near zero, and its direction is the sign of ∑_*S*_ *m*_0_(*S*)*n*(*S*)(χ(*S*) − *B*), which is 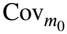 (*n*, χ) up to a positive factor. Monotonicity therefore provides a check on any implementation: a width that is not monotone in *c* over a sweep indicates an error, without reference to the criterion itself.

The law holds under two conditions, which should be checked in any reimplementation. First, *n*(*S*) must be counted over exactly the proposition set over which the width is averaged; otherwise the criterion is only approximate. Second, the weight is *m*_0_(*S*), the fused mass at *c* = 0, not the unnormalised average; because *n*(*S*) varies by orders of magnitude between the root and the leaves, the normalising constant does not cancel.

For the width ratio *r* = *W*_max_/*W*_min_, the bound *r* < 1 + 2*B* follows from width(*c*) = width 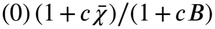with 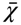 the *n*-weighted mean of χ: improving on the sharper source requires 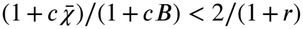, and the most favourable case 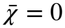 at *c* = 1 gives 1/(1 + *B*) < 2/(1 + *r*). The bound concerns constructive phases of the profile-level family only: it does not apply to *c* < 0, nor to the pair-level operator of Eq. (11).

*Proof of Proposition 5* . Let *m*^*F*^ and *m*^*C*^ be the profiles that give each read its fine and its coarse box. Since conflicting reads have fine_*r*_ = coarse_*r*_, Eq. (11) is 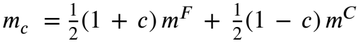. Under the hypothesis every fine and every coarse box contains its read’s true taxon: on agreement both are *A*(*r*); on refinement the coarse box is a superset of *A*(*r*) and the fine box is whichever source refines, correct by assumption; on conflict both are Λ_*r*_ ⊇ *A*(*r*). A profile in which every read’s box contains its true taxon satisfies Proposition 1, so *m*^*F*^ and *m*^*C*^ both do, and *m*_*c*_ does by Lemma 1. Because *m*_*c*_ is a convex combination of two profiles that are each valid, no *c* ∈ [−1, 1] can leave the admissible set once both endpoints are in it, and the phase can therefore be varied without loss of validity.

*Proof of Proposition 6*. Take one read with truth *t* and mass function *m*_*r*_. If *t* lies inside or above *X*, the read adds 1 to *p*_high_(*X*) and at most 1 to Bel(*X*). Otherwise *t* and *X* are disjoint, so on a laminar family every box *S* ⊆ *X* is disjoint from *t* and lies in the wrong lineage; the read adds at most its wrong-lineage mass to Bel(*X*) −*p*_high_(*X*). For the second inequality, a read with *t* inside *X* adds 1 to *p*_low_(*X*), and every box above or below *t* meets *X*, so the read’s shortfall in Pl(*X*) is at most its wrong-lineage mass; other reads add nothing to *p*_low_(*X*). Averaging over reads gives both bounds.

*Proof of Corollary 2* . On a coincident or nested pair, and on a read only one source classifies, which is a pair nested with the root, the read-level masses at *c* = 0 are 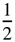 and 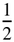 on the two boxes, which is the average. On a conflicting pair the average leaves at least 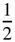 of the read on a wrong-lineage box, since one of the two boxes excludes the truth. The lowest common ancestor lies above any box that contains the truth, and it is therefore in the wrong lineage only when both boxes are. Since it also lies above both boxes, it is at least as wide as either.

#### Checking the budget

We checked the bound on every clade of every profile reported in Section 6.3, without sampling: the scorer compares the excess of each clade over the truth interval with *µ* and counts failures. A violation is counted above 10^−9^, a threshold that separates two populations about seven orders of magnitude apart on these data: rounding errors of up to 8 × 10^−12^ and genuine violations of at least 4 × 10^−5^. A threshold this loose is needed because Bel and Pl sum about 10^6^ terms, and accumulated rounding alone reaches 2 × 10^−10^.

### Appendix B.4. The circuits: proofs, shot budget and algorithm

This subsection holds the proofs of the circuit propositions of Section 4.5, the phases of the amplification rounds, the shot budget of the coherence witness and the algorithm. Supplementary Material Section S2 describes how the clade state is prepared and its cost, the gate accounting, the behaviour under noise and the calibration of *c*.

*Proof of Proposition 7* . After the phase, the Hadamard and the projection onto control 0, the register is left with 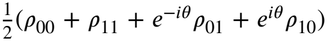 taking Tr(*P*_*F*_⋅) gives the expression, and | Tr(*P*_*F*_ *ρ*_01_) |≤‖ *P*_*F*_ ‖ ‖ *ρ*_01_‖_1_. For the ideal state, 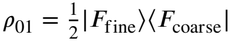, and its trace against *P*_*F*_ is *k*/2.

*Proof of Proposition 8*. (i) Each decoded box is *F*_*r*_ or *C*_*r*_ ⊇ *F*_*r*_, so the decoded profile is the *c* = 1 profile with some reads moved to a superset, which can only lower Bel and raise Pl [44]. (ii) Under the hypothesis both *F*_*r*_ and *C*_*r*_ contain the read’s true taxon, so the decoded assignment has the LCA property read by read. (iii) In expectation read *r* moves mass (1 − *w*_*r*_)/*R* to a superset.

#### The compilation statement

Section 4.5 uses the following result to send only the strictly nested cells to the device. It is stated here, with its proof, because it concerns the gate budget and not the guarantee.

##### Proposition 9

(compilation). *Let the distinct box pairs of the contingency table be* (*A*_*k*_, *B*_*k*_), *with overlaps* 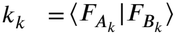 *as in Eq. (13). (i) Replacing any set of pairs by their coarse box can only widen* [Bel, Pl]; *if m*_*c*_ *satisfies Proposition 1, so does the reduced profile. (ii) A pair contributes to m*_*c*_ *in a phase-dependent way only when* 0 < *k*_*k*_ < 1. *Pairs with k*_*k*_ = 1, *where the two boxes coincide, and with k*_*k*_ = 0, *where they are disjoint, place their whole mass on one box at every phase; removing them from the circuit and adding that mass classically leaves m*_*c*_ *unchanged*.

*Proof of Proposition 9* . (i) A dropped cell moves mass from its fine box *F* to its coarse box *C* ⊇ *F* . This can remove a term from Bel(*X*) = ∑_*S*⊆*X*_ *m*(*S*), when *F* ⊆ *X* and *C* ⊈ *X*, but never add one; and it can add a term to Pl(*X*) = ∑_*S*∩*X*≠∅_ *m*(*S*) but never remove one, since *F* ∩*X* ≠ ∅ implies *C* ∩ *X* ≠ ∅. This is the specialisation ordering of Dubois and Prade [44]. (ii) By Eq. (10), agreement gives fine = coarse = *A*(*r*) and conflict gives fine = coarse = Λ_*r*_; in both, Eq. (11) assigns the whole cell to one box for every *c*. Only strict refinement gives two distinct boxes.

#### Phases of the amplification rounds

Let |*A*⟩ = |*F*_coarse_⟩, and let *S*_*F*_(ϕ) multiply the fine-box component by *e*^*i*ϕ^. A single round of Section 4.5 is then

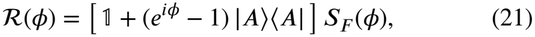

which is the Grover round at *ϕ* = *π*. With *J* = ⌈*τ*^*^⌉ rounds of equal phase

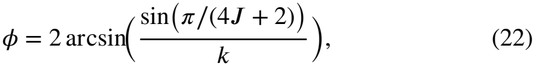

the weight reaches *w* = 1 exactly for every *k* [30]. Choosing the phases round by round reaches any prescribed *w* ∈ [*k*^2^, 1] [31]. Because the plane is invariant, the phases follow exactly from *k* by a 2 × 2 calculation.

#### Shot budget of the coherence witness

By Proposition 7, the ideal joint probability is 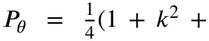 2*k* cos *θ*), so *P*_0_ − *P*_*π*_ = *k*. With *N* shots at each of the two settings, the standard error of the difference is 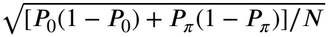, and five standard errors need *N* ≥ 25 [*P*_0_(1 − *P*_0_) + *P*_*π*_(1 − *P*_*π*_)]/*k*^2^ (Table B.1). No post-selection is involved, because the witness uses the joint outcome of control and register.

##### Algorithm 2

Amplified frame interference with box decoding

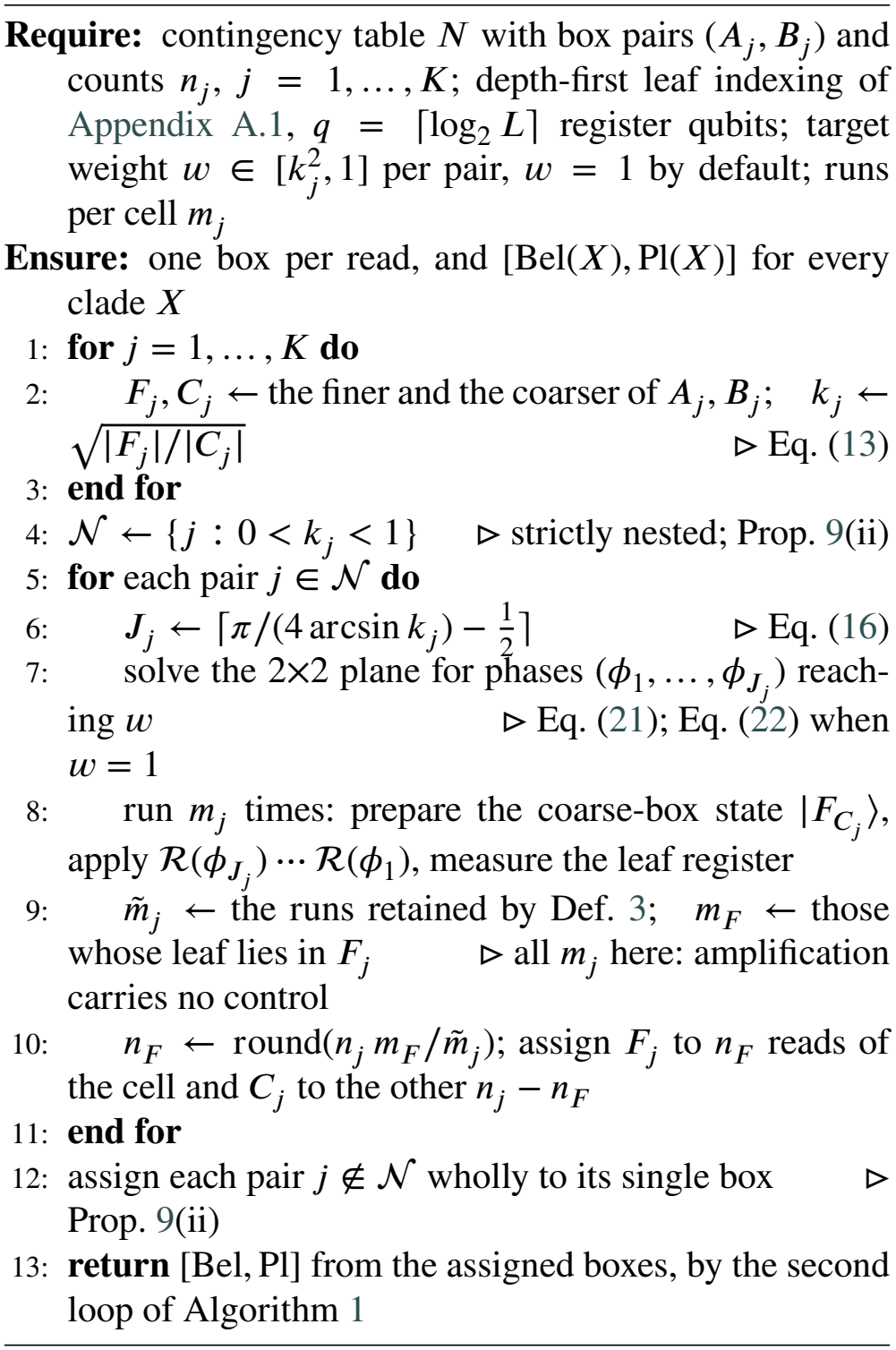

This count sets the error bar, not the detection probability. Because it solves 5 se = *k*, the threshold equals the quantity being measured, and the estimate falls below it about half the time: the exact binomial probability of observing 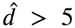 se with *N* shots is 0.45–0.59 for the five overlaps of this frame. Doubling the shots lowers the threshold to 0.71 *k* and raises the detection probability to 0.97–0.99, and quadrupling them raises it to 1.00. We therefore use 2*N* as the operating budget and *N* as the scale of the error bar.

## Appendix C. Supporting material for Section 5

### Appendix C.1. Methods compared

Table C.1 lists the methods compared in Section 6. The *Input* column gives the central distinction of this paper: a method that takes profiles as input has no information on which assignments fall on the same read, whatever rule it then applies.

**Table B.1.** Shots per phase setting for the coherence witness of Proposition 7, noise-free, at the five overlaps of this frame. *N* sets the error bar at 5 se = *k*, which detects the fringe only about half the time; 2*N* is the operating budget, at which detection is near certain. The last two columns are the exact binomial detection probability at each.

| *k* | pairs | amplitude *k*/2 | *P*<sub>0</sub> | *P*<sub>*π*</sub> | *N* per setting | 2*N*, operating | *P*<sub>det</sub>(*N*) | *P*<sub>det</sub>(2*N*) |
|---|---|---|---|---|---|---|---|---|
| 0.707 | 6 | 0.354 | 0.729 | 0.021 | 11 | 22 | 0.59 | 0.99 |
| 0.577 | 3 | 0.289 | 0.622 | 0.045 | 21 | 42 | 0.45 | 0.97 |
| 0.522 | 1 | 0.261 | 0.579 | 0.057 | 28 | 56 | 0.52 | 0.98 |
| 0.426 | 1 | 0.213 | 0.509 | 0.082 | 45 | 90 | 0.47 | 0.98 |
| 0.302 | 12 | 0.151 | 0.423 | 0.122 | 97 | 194 | 0.48 | 0.98 |

**Table C.1.** Methods compared in Section 6. *Input* gives the data that a method uses: the read-level clades (one per read and source), the profile of each source, or the read counts of one source. Settings of the five probabilistic baselines are in Appendix C.2.

| Method | Input | What it computes |
|---|---|---|
| *Benchmark 1: uncertainty for one profile*, one source |  |  |
| *Proposed in this work* |  |  |
| [Bel, Pl] | clades | the evidential interval of Section 3 |
| [Bel, Pl]⊕ binomial | clades | the same, widened by the sampling term of Eq. (3) |
| *Probabilistic baselines* |  |  |
| Bootstrap over reads | counts | percentile interval over resampled read sets |
| Dirichlet posterior, Kraken | counts | credible interval on proportions from Kraken counts |
| Dirichlet posterior, Bracken | counts | the same from Bracken’s reassigned counts [3] |
| Multiple imputation, Bracken | clades | each read above species drawn down to a species, Bracken’s estimate as prior |
| Multiple imputation, uniform | clades | the same with a uniform prior |
| *Benchmark 2: fusion of two sources* |  |  |
| *Reference and profile-level comparators* |  |  |
| Either source alone | clades | [Bel, Pl] of source *A* or of source *B*; the sharper one is the reference |
| Profile average | profiles | the classical evidential average, Eq. (5) at *c* = 0 |
| Interference rule | profiles | the amplitude-sum rule of Deng et al. [7], amplitudes on focal elements as in Eq. (5) |
| Interference effects rule | profiles | phase tied to the sources’ uncertainty [19] |
| Unnormalised conjunctive rule | profiles | intersection of focal elements, conflict left on ∅ |
| Quantum conflict fusion | profiles | the rule built on the conflict index of Dong et al. [20] |
| Weighted mixture | profiles | *λm*<sub>1</sub> + (1 − *λ*)*m*<sub>2</sub> over eleven weights; an adjustable setting of profile-level fusion |
| Shafer discounting | profile | *α* of either source’s mass moved to Ω, six levels; a second adjustable setting |
| *Proposed in this work* |  |  |
| Pair-level operator | clades | Eq. (11) at *c* = 0, *c* = *c*<sup>\*</sup> and *c* = 1; *c* = 1 is read-level intersection (Lemma 2) |

### Appendix C.2. Settings of the probabilistic baselines

The five probabilistic baselines of Table C.1 produce, for each taxon *k*, an equal-tailed interval at nominal level 95%. They are scored with exactly the measures of Section 5.3, against the same composition as the evidential interval in the same table.

#### Bootstrap over reads

Reads are resampled with replacement to the original depth, the species profile is recomputed on each resample, and *I*_*k*_ is the 2.5% to 97.5% percentile range over *B* = 1,000 resamples.

#### Dirichlet posterior

With species counts *n*_1_,…, *n*_*K*_ and a symmetric prior of concentration *a*_0_ = 0.5, the posterior on the proportions is Dir(*n*_1_ + *a*_0_,…, *n*_*K*_ + *a*_0_), and *I*_*k*_ is the equal-tailed 95% credible interval of its *k*-th marginal, taken from 2,000 posterior draws. The Kraken variant uses Kraken’s species-level counts; the Bracken variant uses the counts after Bracken’s reassignment [3].

#### Multiple imputation

In each replicate, the reads are resampled to the original depth, and every read assigned to a clade is then assigned to one species below it, drawn with probability proportional to a prior weight. The prior is Bracken’s abundance estimate in one variant and uniform over the descendant species in the other. The profile is recomputed on each of *M* = 1,000 imputed read sets, and *I*_*k*_ is the 2.5% to 97.5% percentile range over them, instead of a combination by Rubin’s rules, and the interval therefore reflects both the assignment ambiguity and the variation due to depth.

**Table D.1.** Ten marine samples, from 2 × 10^5^ to 10^6^ reads. Coverage is per-taxon; the last column is the factor by which the mean width contracts. Sampling theory predicts 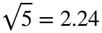 for a procedure whose width is set by read counts.

| Method | cov. at 2×10<sup>5</sup> | cov. at 10<sup>6</sup> | change | width contraction |
|---|---|---|---|---|
| **Bel–Pl** | 0.892 | 0.900 | +0.008 | 1.00× |
| **Bel–Pl ⊕ bin.** | 0.932 | 0.925 | -0.008 | 1.01× |
| Bootstrap | 0.554 | 0.482 | -0.072 | 2.23× |
| Dirichlet (Kraken) | 0.039 | 0.015 | -0.024 | 2.24× |
| Dirichlet (Bracken) | 0.001 | 0.000 | -0.001 | 1.00× |
| Imputation (Bracken) | 0.012 | 0.009 | -0.003 | 2.23× |
| Imputation (uniform) | 0.048 | 0.017 | -0.030 | 2.24× |

### Appendix C.3. Choices fixed in advance

Two things were fixed before any comparison was run: the proposition set over which containment is evaluated, which is the whole frame and not a sample of it; and the definition of the admissible phase *c*^*^, the width-minimising phase among those preserving containment, and zero if no non-zero phase preserves it. Because *c*^*^ is checked against the truth, it is an oracle upper bound on what a phase can achieve, and the truth-free settings are *c* = 0, *c* = 1 and the certificate of Proposition 3(ii). The width-ratio strata of Section 6.3 were not fixed in advance, and that stratification is therefore exploratory.

Supplementary Material Section S3.5 sets out what each level of validation can and cannot establish, and how the resolution of the truth limits scoring.

## Appendix D. Supporting tables for Section 6

Each subsection below supports one subsection of Section 6 and opens by naming it. Structural checks, the other withheld genera, interval intersection on the synthetic pair and the product frame are in Supplementary Material Section S4.

### Appendix D.1. The real-data baselines, by depth

Section 6.2 states that more data make the probabilistic intervals narrower but less often correct. Table D.1 shows both effects on the ten marine samples.

Four of the five probabilistic procedures contracted by factors of 2.23 to 2.24, which equals 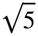 to two digits, and lost coverage. The Dirichlet posterior on Bracken counts is an exception only in form: its width did not contract, and its coverage was already almost zero.

#### Why the evidential width does not change

Its endpoints are sums over read assignments, and the interval can therefore become narrower only if fewer reads are ambiguous. Sequencing a sample five times more deeply does not make a read that matches six genera match one, and the contraction factor is therefore 1.00, not 2.24. The composite variant contracts by a factor of 1.01, because the binomial half-width that it adds is its only component that depends on depth.

#### Taxa absent from the reference

Of the 126 truth taxa above 0.1% abundance in one marine community, 26 have no genome at or below them in either database: fourteen bacterial species, nine archaeal species and three taxa outside both superkingdoms of the 2019 tree. Together they account for 15.96% of the reads. The test must be run over descendants and not over the sequence-to-taxon map, because that map is keyed by strain, and a species present only through one of its strains would otherwise be counted as absent. These taxa make CAMI II the harder of the two settings, although no genus was withheld; this incompleteness was measured, not imposed.

### Appendix D.2. Fusion on strain-madness and on nested pairs

#### The harder regime

Table D.2 repeats Table 5 on the ten strain-madness samples, for which no community strain is in the reference. The operators were ordered as on marine, and all differences were smaller.

Both profile-level settings again gave the width of the sharper source, to four decimals, and the phase again gave narrower intervals, by a factor of 1.4 instead of 12.6. Both settings attain this width at the values that return Kraken 2 unchanged, λ = 1 and α = 0, and the three rows are therefore the same profile, with the same depth. The informative depth was 55.9% at *c* = 1, against 6.2% for these rows, the only case in either dataset in which an operator other than the phase has a non-zero depth.

The smaller margins reflect the quality of the two sources, not the operator. Here the intervals of Kraken 2 already miss the realised composition on 31.3% of the frame and those of Kaiju on 68.0%, against 0.02% and 0.04% on marine; this is the consequence of a reference that contains no strain of any community. An operator that acts read by read cannot correct a box that already excludes the truth, and at *c* = 1 the share of missed clades was 31.5%, almost the same as for the better source, while the interval was 1.4 times narrower. The profile-level mixture, by contrast, missed 75.5%, more than either source alone, because averaging two mass functions spreads the errors of each source over the support of the other. This regime therefore shows that the ordering between the two levels also holds when the sources are poor, not only for a favourable pair.

**Table D.2.** Strain-madness, ten samples, 984,393 reads and 4,379 clades each, every entry a mean over samples. Columns as in Table 5. The budget bound held for all clades, profiles and samples.

|  | width | *m*(Ω) | *μ* | depth |
|---|---|---|---|---|
| *Sources* |  |  |  |  |
| Kraken 2 | 0.0574 | 0.0134 | 0.0565 | 6.2% |
| Kaiju | 0.2061 | 0.1546 | 0.0570 | 0.0% |
| *Profile-level settings* |  |  |  |  |
| best mixture *λ* | 0.0574 | 0.0134 | 0.0565 | 6.2% |
| best discount *α* | 0.0574 | 0.0134 | 0.0565 | 6.2% |
| *Read-level phase, Eq. (11)* |  |  |  |  |
| *c* = 0 | 0.1370 | 0.0840 | 0.0350 | 0.0% |
| *c* = 0.5 | 0.0893 | 0.0420 | 0.0496 | 0.0% |
| *c* = 1 | **0.0417** | **0.0000** | 0.0641 | **55.9%** |

#### Sources of the narrowing

Width is linear in the read masses, and the frame-averaged width of any read-decomposable profile therefore splits exactly into the contributions of four classes of read: those that only one source classifies, those whose two boxes coincide, those whose boxes nest and those whose boxes conflict. These classes contribute very differently. On marine, reads that only one source classifies are 22.6% of all reads but account for 97.8% of the width of Kraken 2, because the mass of a read that a source does not classify stays on Ω, which lies above every clade. Reads whose boxes coincide contribute width that no operator can reduce, and they contribute nothing to the difference between any two of these profiles. Reads whose boxes conflict make the interval at *c* = 1 *wider* than that of the source, by 0.0028 on marine and 0.0050 on strain-madness, because a conflicting pair is reassigned to a lowest common ancestor coarser than either box. Only reads whose boxes nest can be narrowed by the phase, and they are far more frequent on strain-madness: 36.8% of its reads, against 15.1% on marine, which is the main reason the two regimes differ.

#### The phase on nested pairs alone

The decomposition suggests a sharper test: restricting the comparison to reads that *both* tools classify into nested boxes removes, by construction, the unclassified mass that dominates the width of a single source. Table D.3 reports this test on the reads on which, in addition, both boxes contain the truth. Proposition 5 then applies, and *µ* is zero for every operator by construction, not by measurement.

Three results in this table hold on both datasets. First, none of the twenty-three profile-level settings was narrower than the sharper source, to six decimals, and the narrowest setting was α = 0; the best that a profile-level setting can do is therefore to leave the sharper source unchanged. The width limit (Proposition 4) explains the marine column directly: Kaiju is 7.3 times wider than Kraken 2 on this subset, well beyond the factor of three above which no admissible profile-level phase gives narrower intervals. On strain-madness the ratio is 2.7, within the bound, and the proposition allows a narrowing that none of the twenty-three settings achieved; the measurement is therefore the stronger result. Second, the phase gave narrower intervals than the sharper source on both datasets, by factors of 4.7 and 2.9, but at different points: on strain-madness between *c* = 0.4 and *c* = 0.6, and on marine only above *c* = 0.8, where the width still matched that of Kraken 2 to five decimals. A pair of nested boxes must be contracted almost completely before it is narrower than a source whose own boxes are already fine. Third, every operator here has *µ* = 0 and violates no clade, and the narrowing therefore involves no loss of validity: the width law and pair safety hold together on 55,582 and 272,090 reads per sample that were not selected for this purpose.

The intermediate settings distinguish a phase from a choice between the two boxes. At *c* = 0.4 on marine, each pair places 0.70 of its mass on the fine box and 0.30 on the coarse box, a mass function that no rule committing to one box per pair can produce, and such settings trace the continuous (*µ*, width) curve of Figure 4, not isolated points. The same continuity holds on the full read population: on marine, *c* = 0.6 gives a width of 0.0501 and *µ* = 0.0529, between the endpoints in both coordinates.

**Table D.3.** Operators on nested pairs that both contain the truth, ten samples of each dataset, means over samples. These reads have no mass on Ω and no conflicting boxes; *µ* = 0, no clade is violated at any setting, and width alone therefore separates the operators. *vs. sharper* is the sharper source’s width divided by the operator’s. The rows for profile-level settings are the narrowest of eleven mixture weights and six discount levels on each source.

|  | marine |  | strain-madness |  |
|  | width | vs. sharper | width | vs. sharper |
|---|---|---|---|---|
| reads per sample | 55,582 |  | 272,090 |  |
| clades | 419 |  | 49 |  |
| *Sources* |  |  |  |  |
| Kraken 2 | 0.003878 | 1.00× | 0.037113 | 1.00× |
| Kaiju | 0.028391 | 0.14× | 0.099952 | 0.37× |
| *Profile-level settings, narrowest of twenty-three* |  |  |  |  |
| best mixture *λ* | 0.003878 | 1.00× | 0.037113 | 1.00× |
| best discount *α* | 0.003878 | 1.00× | 0.037113 | 1.00× |
| *Read-level phase, Eq. (11)* |  |  |  |  |
| *c* = 0 | 0.016134 | 0.24× | 0.068533 | 0.54× |
| *c* = 0.4 | 0.010009 | 0.39× | 0.046224 | 0.80× |
| *c* = 0.8 | 0.003884 | 1.00× | 0.023915 | 1.55× |
| *c* = 1 | **0.000822** | **4.72**× | **0.012761** | **2.91**× |

