## Supplementary materials for "QEFMeta: quantum evidence fusion for metagenomics, with guaranteed bounds and a circuit realisation"

[b]Mathematical Drug Discovery Platform Project, Program for Drug Discovery and Medical Technology Platforms, RIKEN TRIP Headquarters, Yokohama, Japan.

[c]Laboratory for Medical Science Mathematics, Department of Computational Biology and Medical Sciences, Graduate School of Frontier Sciences, The University of Tokyo, Tokyo, Japan.

[*]Corresponding authors: Artem Lysenko (alysenko@g.ecc.u-tokyo.ac.jp) and Tatsuhiko Tsunoda (tsunoda@bs.s.u-tokyo.ac.jp).


#### S1 Supporting material for Section 3

##### S1.1 The conflict test of interval intersection

This continues Appendix A.4 of the article, where interval intersection (Definition 4) is defined.

The obvious conflict test, $L(A) > U(A)$ at some clade, is sound but incomplete. Take a root with four child clades and

$$m_1 = \{\Gamma_1\!: 0.3,\ \Gamma_2\!: 0.3,\ \Omega\!: 0.4\}, \qquad m_2 = \{\Gamma_3\!: 0.3,\ \Gamma_4\!: 0.3,\ \Omega\!: 0.4\}.$$

Then $L(\Gamma_i) = 0.3$ and $U(\Gamma_i) = 0.4$ for all four, and therefore the test flags no clade, yet $\sum_i L(\Gamma_i) = 1.2$ on a partition and no probability distribution satisfies the system: the credal set is empty and the per-clade test does not detect it.

The condition that makes the test complete is reachability in the sense of De Campos et al. [1], which on a laminar frame is a tightening applied until convergence: for every internal node $v$ with children $C_1 \ldots C_j$,

$$\begin{aligned}
L(v) &\leftarrow \max\Big(L(v), \textstyle\sum_i L(C_i)\Big), \\
U(v) &\leftarrow \min\Big(U(v), \textstyle\sum_i U(C_i)\Big), \\
L(C_i) &\leftarrow \max\Big(L(C_i), L(v) - \textstyle\sum_{j \neq i} U(C_j)\Big), \\
U(C_i) &\leftarrow \min\Big(U(C_i), U(v) - \textstyle\sum_{j \neq i} L(C_j)\Big),
\end{aligned} \tag{S1}$$

with $L(\Omega) = U(\Omega) = 1$. The credal sets are disjoint if and only if the tightening inverts an interval, and the node at which the inversion occurs localises the conflict. Each sweep is $O(n)$. In Supplementary Section S4.2 the repaired test is checked against an exact linear-programming oracle.

### S2 Supporting material for Section 4

#### S2.1 Amplitude estimation and why we do not claim it

Amplitude estimation could reduce the shot scaling of an estimated quantity from $O(1/\epsilon^2)$ to $O(1/\epsilon)$, at the cost of coherent preparation and deeper circuits. Whether that exchange is favourable depends on the device, not on the algorithm, because amplification iterations lengthen the circuit and infidelity accumulates with depth. We did not measure where the two costs cross, and the asymptotic statement is therefore not evidence about any device.

#### S2.2 From the admissible interval to an angle

This continues Appendix B.2 of the article.

**From the interval to an angle.** Proposition 3 is stated in terms of the cosine of the phase difference, and both endpoints are therefore converted by $\theta = \arccos c$, which is decreasing. The suppressive endpoint $c_{\text{lo}}$ therefore gives the *larger* angle and the constructive endpoint $c_{\text{hi}}$ the smaller,

$$\theta_c^+ = \arccos c_{\text{lo}} \in [\pi/2,\ \pi], \qquad \theta_c^- = \arccos c_{\text{hi}} \in [0,\ \pi/2],$$

with $\pi/2$ the classical evidential average in the parameterisation of Deng et al. [2]. The admissible set is the closed angular window $[\theta_c^-,\ \theta_c^+]$, which always contains $\pi/2$ by Lemma 1; its width is the quantity we report, and $\theta_c^- = 0$ means that every constructive phase is admissible on that community.

Evaluating Eq. (8) requires $G(X)$ and $H(X)$, which are the belief and plausibility of the pointwise geometric mean $g = \sqrt{m_1 m_2}$, an unnormalised set function to which Eq. (19) applies unchanged. On a laminar frame both are subtree and ancestor sums, and the whole window therefore requires one traversal per source and one over $g$, without enumerating propositions.

**The truth-free certificate.** Equation (8) contains $p(X)$, which a mock community supplies and a clinical sample does not. Part (ii) of Proposition 3 replaces it by the credal intersection: $L(X) = \max_i \text{Bel}_i(X)$ in the lower constraint and $U(X) = \min_i \text{Pl}_i(X)$ in the upper, giving $\theta_{\text{adm}}^{\pm} = \arccos \hat{c}_{\text{lo,hi}}$.

#### S2.3 The two screens on real profile pairs

Section 4.3 states that the width screen of Proposition 4 and the admissible interval of Proposition 3 answer different questions. Here we test that statement on real profiles. Both profiles come from Kraken 2 on the same library. Therefore, no cross-tool calibration is involved, and the two pairs differ in one respect only, their overlap in focal elements. The *overlapping* pair is the two raw profiles, which share 19 of 20 focal elements. The *complementary* pair is the same two profiles after coarsening each to a different subtree, moving all mass outside that subtree onto $\Omega$; coarsening in this direction only enlarges the credal set, and hence a profile that contained the truth still does. The operator, the phase grid (21 values of $c \in [0, 1]$) and the communities are identical across the two. Both pairs pass the width screen, yet they behave in opposite ways under the phase.

Table S1 shows that the overlapping pair lies exactly on the boundary at $c = 0$: its slack is zero, and the smallest constructive phase we tried, $c = 0.05$, already breaks containment on 12 clades, rising to 29 at $c = 0.20$. The two sources agree with each other and with the truth closely enough that $\text{Bel} = p$ on the binding clade, and hence any reinforcement pushes Bel above $p$. The width screen does not detect this, because it concerns width, not containment.

The complementary pair shows the opposite trend: slack *increases* with the phase, by 11.8% from $c = 0$ to $c = 1$. Here the phase moves mass towards $\Omega$, and therefore belief on every specific

Table S1: Containment under a constructive phase, 21 phases per community. Slack is $\min_A \min(p(A) - \mathrm{Bel}_c(A),\ \mathrm{Pl}_c(A) - p(A))$ over the clades the phase reaches; positive slack means containment holds, and its magnitude gives the margin.

| | complementary | overlapping |
|---|---|---|
| violations | 0/315 | 238/252 |
| slack at $c = 0$ | 0.005133 | 0.000000 |
| slack at $c = 1$ | 0.005741 | $< 0$ |
| trend in $c$ | +11.8% | decreasing |
| admissible interval | $[-1, 1]$ | $\{0\}$ |

Table S2: Two-qubit gates to prepare $|F_A\rangle$ for a general contiguous range at worst case $M = 2^q - 1$, transpiled to $(\mathrm{u3}, \mathrm{cx})$ and minimised over optimisation levels. The dyadic column is zero because such a clade is a product state. Every prepared state was verified against the exact $|F_A\rangle$ before a gate was counted.

| $q$ | dyadic range | generic preparation | Shukla and Vedula [3] | ratio |
|---|---|---|---|---|
| 3 | 0 | 4 | 3 | 1.3× |
| 4 | 0 | 11 | 5 | 2.2× |
| 5 | 0 | 26 | 7 | 3.7× |
| 6 | 0 | 57 | 9 | 6.3× |
| 7 | 0 | 120 | 11 | 10.9× |

proposition falls (from 0.213 to 0.128 on *Enterobacteriaceae*, with $m_c(\Omega)$ rising 16%) and the containment slack increases. This is Proposition 2 observed on real profiles: on the vacuous proposition, constructive interference is equivalent to discounting.

Had we applied the width screen alone and set a phase on the strength of it, the overlapping pair would have violated containment in 94.4% of trials; the two screens are therefore not interchangeable. The failing pair is the raw one; the complementary pair is obtained by coarsening, which raises $m(\Omega)$ from 0.0006 to 0.81 and 0.59, and it serves as a control in which overlap is the only variable.

##### S2.4 Preparation of the clade state and its cost

In Section 4.5, every focal element of a laminar frame occupies a contiguous index range, and $|F_A\rangle$ is therefore a uniform superposition over a range, not over an arbitrary subset. The construction is not ours and we claim no novelty for it; the laminar structure contributes only the fact that the state to be prepared is a contiguous range.

The cost depends on whether the range is dyadic. A clade aligned to a dyadic block gives $|F_A\rangle = |b_1 \ldots b_k\rangle \otimes |+\rangle^{\otimes(q-k)}$, a product state preparable with X and H gates alone. Real NCBI taxonomies are irregular: on our reduced frame 9 of 29 clades have an index range that is not an aligned dyadic block, and for those $|F_A\rangle$ is a uniform superposition over a contiguous range of length $M$ with $M$ not a power of two, which is an entangled state. Preparation therefore needs no two-qubit gate only for dyadic clades.

Two circuits can prepare the state, and their costs differ greatly. Generic state preparation treats $|F_A\rangle$ as an arbitrary real amplitude vector and costs $\Theta(2^q)$ two-qubit gates. The construction of Shukla and Vedula [3] is specific to uniform superpositions and costs $O(\log_2 M)$ gates and depth, deterministically, with no ancilla and no multiply-controlled gates. Table S2 lists the measured counts for both.

The generic counts fit $2^q - (q + 1)$ exactly and are therefore not an artefact of transpiler settings; they reflect a construction that does not use the fact that a clade is an interval. The uniform-superposition counts fit $2q-3$, and the infidelity against the exact state was $6.7 \times 10^{-16}$ in the worst case over all 29 clades of the reduced NCBI frame. We report both columns because the $O(q)$ cost of $|F_A\rangle$ for a contiguous range is a property of the uniform-superposition construction, not of state preparation in general. The generic route requires $\Theta(2^q)$ gates for the same state, and the two differ by a factor of 10.9 already at $q = 7$.

##### S2.5 Gate accounting, noise and the data-oblivious schedule

This continues Appendix B.4 of the article. Parts (i) and (ii) below are those of Proposition 9.

**Why the two parts cannot be merged.** Agreeing and conflicting cells are not contiguous at the head of the table ordered by size; therefore, truncating to the largest cells does not remove them as a set: that truncation is lossy and is covered by part (i), while removing them as a set is exact and is covered by part (ii). Applying (i) alone therefore discards nesting information that (ii) would have retained without loss, and applying (ii) alone leaves a table that may still be larger than the register allows.

**Gate accounting.** Gate counts in Section 6.4 are post-transpilation two-qubit counts in a common basis, following the accounting of Zhou et al. [4]; they are logical-gate counts and not execution times. Every count in that subsection comes from the same settings as the simulations it accompanies, and therefore a gate count and a noise figure in the same row describe one circuit: optimisation level 3 on a linear coupling map for the width and noise rows, and level 1 without a coupling map for the coherence witness, which needs no routing because it is read from a single pair of settings. Counts taken without a coupling map are lower, because the transpiler then needs no SWAP, and the two must not be mixed: on this frame a matched pair requires 143 to 881 CZ gates with the linear map and 60 to 359 without one.

**The label-register interferometer.** This is the same Ramsey interferometer as Section 4.5, run on the label register instead of the leaf register; the two can be compared because the arms differ only in the state each one loads. The circuit of Eq. (12) succeeds with probability $\frac{1}{2}(1 + B\cos\theta)$. Therefore, comparing the observed rate with this value checks the admissible phase $\theta_c = \arccos c_{\mathrm{lo}}$ of Proposition 3 against circuit statistics. As $\theta \to \pi$ the success probability approaches $\frac{1}{2}(1 - B)$. The suppressive edge is therefore the most expensive phase to resolve: two profiles from one classifier overlap heavily, $B$ is close to one, and the raw shot count grows as the reciprocal of that rate.

**Compilation, and the direction of noise.** Part (i) of Proposition 9 is the specialisation ordering, and Proposition 8(i) is its realisation-by-realisation form. Stating part (ii) in terms of $k_k$ instead of the intersection indicator $\chi_k$ matters, because $\chi_k = 1$ covers both coincidence and strict nesting, which a circuit must treat differently. Noise does not necessarily lower the fine-box probability of a run; the direction of the change depends on where the noise is applied, not on the channel. We measured this on the one-step circuit at $\theta = \pi$, where $w = (1 - k)/2$ is the lowest value of the family: 0.349 at $k = 0.302$ and 0.239 at $k = 0.522$. Noise on the control raises $w$ toward the incoherent value $(1 + k^2)/2$, reaching 0.376 and 0.314 at $p = 0.1$. Dephasing and depolarising give the same $w$ there, to $6 \times 10^{-17}$, because conditioning on control 0 after the closing Hadamard removes what distinguishes them. Noise on the leaf register instead spreads the measured leaf toward the uniform distribution and lowers $w$ toward $|F|/2^q$, to 0.317 and 0.224 at the same rate. Proposition 8(i) bounds either direction by the $c = 1$ profile, and no channel approached that bound at any rate we simulated. A noise-induced shift can therefore sharpen an interval only up to that profile, not beyond it.

**Decay of the witness amplitude.** The witness is simulated at optimisation level 1 without a coupling map, because it is read from a single pair of settings and needs no routing; the width and noise simulations of Section 6.4 use level 3 on a linear coupling map, where the same 17 pairs need 279 to 569 CZ instead of 207 to 422. The settings affect the decay law, not the witness itself. Multiplying each pair's half-amplitude rate by its CZ count gives 0.53 across the seventeen with a coefficient of variation of 0.9% at the witness settings, and 0.72 with 7.7% at the others, and hence the product is constant only when rate and gate count are taken from the same circuit. We therefore quote both with the settings they were measured at. The six dyadically aligned pairs fall outside the law: they need at most four CZ gates and have not lost half their amplitude at $p = 5 \times 10^{-3}$, and therefore no half-amplitude rate can be defined for them.

**A coherent offset on every phase.** Adding the same offset $\epsilon$ to each phase of the matched schedule keeps the form of the schedule but changes its values; this isolates a calibration error from the stochastic noise above.

| $\epsilon$ (rad) | $w$ | $1 - w$ | width | coverage |
| --- | --- | --- | --- | --- |
| 0 | 1.000000 | – | 0.001625 | 26/30 |
| 0.01 | 0.999955 | $4.50 \times 10^{-5}$ | 0.001625 | 26/30 |
| 0.03 | 0.999598 | $4.02 \times 10^{-4}$ | 0.001628 | 26/30 |
| 0.1 | 0.995636 | $4.36 \times 10^{-3}$ | 0.001660 | 26/30 |

Here $w$ is the mean over the 23 pairs and the width the mean over the 30 communities, and therefore the two columns are not two views of one number. The departure grows by 9.0 and 97.8 times across the three offsets, against 9 and 100 for a quadratic law, and $w$ did not increase at any offset. Therefore, in these runs an offset only widened the interval. Width changes far less than $w$ because strictly nested cells contain 5.5% of the reads: the 0.44% lost at $\epsilon = 0.1$ moves width by $3.5 \times 10^{-5}$. The $\epsilon = 0$ row reproduces the width of the $c = 1$ row of Table 6 exactly, which confirms that this sweep uses the same decoding path as the rest of the subsection.

**A data-oblivious schedule.** The matched schedule computes its phases from each pair's $k$. Fixed-point amplitude amplification [5] uses one sequence for every pair instead. With $L = 2l+1$, $\gamma^{-1} = T_{1/L}(1/\delta)$ and phases $\alpha_j = -\beta_{l-j+1} = 2\cot^{-1}\bigl(\tan(2\pi j/L)\sqrt{1-\gamma^2}\bigr)$, applied as selective phase shifts about $|F_{\text{coarse}}\rangle$ and about the fine box, the fine-box weight is

$$w_{l,\delta}(k) = 1 - \delta^2 \, T_L\Bigl(T_{1/L}(1/\delta)\,\sqrt{1-k^2}\Bigr)^2, \tag{S2}$$

at least $1 - \delta^2$ whenever $k \geq \ln(2/\delta)/L$.

**Corollary S1** (uniform approximation of the read-level endpoint)**.** *Let $\nu$ be the fraction of reads in strictly nested pairs, $k_{\min}$ the smallest overlap among them, and $L \geq \ln(2/\delta)/k_{\min}$. For every clade $X$ and every realisation, $\mathrm{Bel}(X) \leq \mathrm{Bel}_1(X)$ and $\mathrm{Pl}(X) \geq \mathrm{Pl}_1(X)$; in expectation, $\mathbb{E}\,\mathrm{Bel}(X) \geq \mathrm{Bel}_1(X) - \delta^2\nu$ and $\mathbb{E}\,\mathrm{Pl}(X) \leq \mathrm{Pl}_1(X) + \delta^2\nu$.*

*Proof.* The realisation bounds are Proposition 8(i). Each nested read is assigned its fine box with probability at least $1 - \delta^2$, so the expected mass moved to coarse boxes is at most $\delta^2\nu$. □

No quantity computed from the pair enters this circuit beyond its two boxes. The cost is depth: covering $k_{\min}$ takes about $\ln(2/\delta)/(2k_{\min})$ rounds against $\pi/(4k_{\min})$ for the matched schedule, roughly twice as many at $\delta = 0.1$.

Table S3: Each quantity the circuit is designed to realise, against the closed form of Section 4.5, on the frame of 29 nodes and 18 leaves (5 register qubits and one control); noise-free statevector simulation in Qiskit. These are checks of the implementation.

| Measured on the circuit | Closed form | Max. error |
| --- | --- | --- |
| post-selection rate | $\frac{1}{2}(1 + k\cos\theta)$ | $2.1 \times 10^{-15}$ |
| $w(\theta)$, mass on the fine box | Eq. (14) | $3.2 \times 10^{-15}$ |
| $P_0 - P_\pi$ of Proposition 7 | $k = \sqrt{\lvert F\rvert/\lvert C\rvert}$ | $1.3 \times 10^{-15}$ |
| amplitude of the $\theta$-dependence | $k/2$, and $\leq \lVert\rho_{01}\rVert_1$ | $6.7 \times 10^{-16}$ |
| common phase of Eq. (22), $2{\times}2$ model | $w = 1$ | 0 |
| common phase, full circuit | $w = 1$, and the $2{\times}2$ model | $3.8 \times 10^{-14}$ |
| phases solved round by round, to $w = (1{+}c)/2$ | Eq. (11) at $c$ | $2.3 \times 10^{-14}$ |
| width at $\epsilon = 0$ of the offset sweep | width of the $c = 1$ row, 0.001625 | 0 |

**Interval states and gate budget.** On the depth-first indexing, $|F_A\rangle$ is the uniform superposition over a contiguous range of leaf indices, and the fine-box marker is an interval comparator. A matched pair requires 143 to 881 CZ gates on a linear coupling map at optimisation level 3, and its position in that range is set by the coarse box, which is prepared $2J + 1$ times: the six pairs whose coarse box is a dyadically aligned block need no two-qubit gate for its preparation and require 143, while the ten pairs at $k = 0.302$, which need $J = 3$ rounds of a general preparation, reach 881. Splitting that count by layer would not be meaningful: transpiling the layers separately optimises each in isolation, and their sum does not reconstruct the circuit. Table S2 gives the cost of the range state at $M = 2^q - 1$, where the range starts at zero. A clade of this frame starts wherever depth-first indexing puts it. Therefore, we measured two preparations for the ranges that actually occur: a generic one, and a structured one that uses $X$ and $H$ alone when the range is dyadically aligned, and otherwise prepares $[0, M)$ by Shukla and Vedula [3] and shifts it to $lo$ with a constant adder in the Fourier basis. Both reach the intended state, to an infidelity of $4 \times 10^{-15}$, and leave the circuit's $w$ unchanged ($8 \times 10^{-14}$).

The shift accounts for the difference from Table S2. With the shift included, the structured route is cheaper only where the range is already aligned. Of the 23 distinct ranges that occur, nineteen are aligned and need no CZ gate, against 1 to 55 for the generic route; the four that are not include three coarse boxes, which cost 8–16% more to prepare. Those three coarse boxes are shared: a matched pair prepares only its coarse box, and only six of the 23 pairs have an aligned one, and therefore six pairs require 143 CZ gates and the other seventeen account for the rest of the range. The reason is the small width of this register, not the method: generic preparation is exponential in $q$ and the structured route polynomial. Therefore, with the shift included they cross at six qubits, where the structured route is 15% cheaper, reaching 63% at $q = 8$ and 86% at $q = 10$. This frame needs five qubits, one below the crossing, and the comparison would be reversed for a frame with more than 32 leaves. The linear coupling map is the least favourable common topology, and therefore a device with richer connectivity would need fewer gates.

Table S3 lists the implementation checks: each quantity the circuit is designed to realise, compared with its closed form on a noise-free simulator.

#### S2.6 Calibrating the evidential parameter

The matched schedule reaches any target $w = (1 + c)/2$ of Eq. (11), so $c$ is a free parameter, and the question is how to set it without the test truth. We calibrated on ten communities drawn with seeds disjoint from the test set, decoding each with $w$ measured from the circuit (Aer, 4096 shots per box pair and per $c$; worst shot error 0.025 against a four-sigma bound of 0.063). Table S4 is the whole grid. We apply two selection criteria in parallel, the largest $c$ keeping calibration coverage at 0.95 and the smallest $c$ that gives a win on at least one calibration community, and report both.

Table S4: Calibrating $c$ on ten held-out communities, with $w$ measured from the circuit. Coverage is the smallest over 20 decodings, as everywhere else. Neither criterion improves on $c = 1$: the coverage criterion selects 0.5, which gives no win, and the win criterion selects 0.9, which $c = 1$ dominates.

| $c$ | Coverage | Width | Wins |
| --- | --- | --- | --- |
| 0.0 | 10/10 | 0.0058 | 0/10 |
| 0.1 | 10/10 | 0.0053 | 0/10 |
| 0.2 | 10/10 | 0.0050 | 0/10 |
| 0.3 | 10/10 | 0.0045 | 0/10 |
| 0.4 | 10/10 | 0.0041 | 0/10 |
| 0.5 | 10/10 | 0.0037 | 0/10 |
| 0.6 | 9/10 | 0.0033 | 0/10 |
| 0.7 | 9/10 | 0.0027 | 0/10 |
| 0.8 | 9/10 | 0.0024 | 0/10 |
| 0.9 | 8/10 | 0.0020 | 2/10 |
| 1.0 | 8/10 | 0.0016 | 4/10 |

The outcome follows from two features of the grid. Coverage drops below 10/10 at $c = 0.6$, well before any $c$ gives a win, and the smallest $c$ with a win is 0.9, where coverage has already fallen to 8/10. A criterion that maximises $c$ subject to coverage therefore cannot reach the region where wins occur, and returns $c_{\text{cal}} = 0.5$ with no wins. The win criterion selects $c_{\text{cal}} = 0.9$, but on the test set this value fails to preserve containment on the same four communities as $c = 1$, while giving wider intervals and fewer wins; it is therefore dominated, not merely worse on average. We therefore read the experiment as showing that neither truth-free criterion improves on $c = 1$ on this design, while the oracle phase $c^*$ of Table 4 indicates that a better selector could improve on $c = 1$. The experiment does not provide a calibration recipe. The circuit realises whichever value is chosen.

##### S2.7 Couplings that were ruled out

Table 4 reports the operators that we retained. Here we record the couplings that we tested and discarded; three of the four below are our own constructions, and none of those three appears in the table.

**Couplings that read the taxonomy.** By Remark 2, Eq. (5) cannot create focal elements. A weaker objection is that its coupling $2c\sqrt{m_1(A)m_2(A)}$ acts only on identical labels, and so scores a genus statement from one source against a species statement inside it, by the other, as complete disagreement. On our data this relation covers 2.7% of reads, and therefore the objection is not merely hypothetical.

We tested four couplings that read the nesting relation, each reducing to the classical average at $c = 0$: the commonality coupling $c[\sqrt{m_1(A)Q_2(A)} + \sqrt{m_2(A)Q_1(A)}]$ with $Q_j(A) = \sum_{T \supseteq A} m_j(T)$; the same with $m_j(A)$ subtracted from $Q_j(A)$, which isolates the strictly nested part that Eq. (5) misses; that part added to the identical-label coupling; and the interference-effect rule of Gao and Pan [6], which distributes an interference magnitude derived from an entropy measure across focal elements by rank. The last of the four is the one included in Table 4; the three variants we built are reported here instead, because they are not published baselines, and including them in the table would have counted our own constructions among the operators against which the level claim is tested. None improves on the sharper single source on any community. The commonality coupling is the informative case: it preserves containment on all 30 communities and is therefore admissible, but it is still wider than the sharper source on all 30, by a median 137% (range +23% to +584%).

The reason can be measured. Of the mass entering the coupling, the strictly nested part that the identical-label term misses accounts for 0.4%; and $Q_j(A) \geq m_j(A)$ at every clade, and hence a commonality coupling increases the coupling at every clade and dilutes the mass instead of concentrating it. The rule of Gao and Pan [6] distributes by rank within a local-support measure, and therefore two propositions of equal rank receive equal interference whatever their geometric relation, which leaves it frame-agnostic in the same sense as Eq. (5). We reproduce their worked example to $10^{-4}$ before comparing, so that the baseline is their operator, not an approximation of it.

On flat frames, where the negative-phase counterexample of Proposition 2 does not exist, suppressive singleton schedules did not violate containment in 4,000 sampled pairs, as recorded in Remark 5.

### S3 Supporting material for Section 5

#### S3.1 Software stack and transpilation settings

Circuits were written in Qiskit 1.2.4 and simulated on the statevector for the agreement checks and on Aer for the noise sweeps. They were transpiled with a fixed seed to the basis $(\mathrm{rz}, \mathrm{sx}, \mathrm{x}, \mathrm{cz})$ on a linear coupling map at optimisation level 3, so that gate counts are reproducible. Counts reported in Section 6.4 and Supplementary Section S2.4 are post-transpilation; pre-transpilation Toffoli counts do not constrain what a device executes and we do not report them.

No circuit in this paper was executed on quantum hardware. Every circuit result is a simulation, and every noise figure comes from a depolarising channel we impose, rate $p$ on two-qubit gates and $p/10$ on one-qubit gates swept over $p$, not from the calibration data of any particular device. A uniform depolarising model omits the correlated, coherent and non-Markovian error that dominates on real hardware; therefore, the noise sweeps show how the construction degrades under the error that the model represents; they do not predict the output of a device.

Two settings affect the results. First, the linear coupling map is the least favourable common topology and inflates two-qubit counts through routing, and therefore a device with richer connectivity would report lower counts for the same circuits. Second, the counts in Table S2 are minimised over optimisation levels 0 to 3; they are therefore the best counts the transpiler achieved, not the level-3 counts.

On the taxonomic axis we use Kraken 2 v2.1.6, built from source, and Bracken at default settings. On the functional axis we use HUMAnN 3.9, which pins the ChocoPhlAn pangenome release `v201901_v31`.

#### S3.2 Reference database composition

The panel has 29 RefSeq assemblies across 10 genera; each community contains the same 11 genomes from 6 genera, and the other 18 serve only as database confounders. The assembly listed in the source manifest as *Lactobacillus johnsonii* is *L. acidophilus* NCFM, and we use the correct identifier throughout. The taxonomic axis is unaffected by the manifest error, because the Kraken 2 database was built under the same taxon identifier that defines the ground truth; only the functional axis needed the correct organism's pangenome.

The two confounder databases do not nest and are not intended to. Each contains the eleven community genomes plus a disjoint confounder set. `db_varA` adds eight Enterobacteriaceae (three *Shigella*, *Klebsiella*, *Citrobacter*, *Enterobacter*, *E. marmotae*, *S. diarizonae*) and therefore blurs Enterobacteriaceae while resolving Bacteroidetes to species. `db_varB` adds ten members of Bacteroidetes, Actinobacteria and Firmicutes (four *Bacteroides*, three *Bifidobacterium*, three *Staphylococcus*) and does the reverse. The disagreement between the two profiles is therefore genuine and localised in different parts of the tree, which is the property the interference measurement requires.

Because `db_varA` contains *Shigella*, *E. coli* reads assigned to *Shigella* violate the LCA property for that source. This explains why its whole-profile coverage in Table 4 is 0.700 at $n = 20$ and 0.600 at $n = 30$, not 1, and why the two sources are not symmetric in validity even though both contain every community genome.

##### S3.3 Source pairings

Three pairings are used in Section 6, for different questions. Treating them as one would make the fusion results appear inconsistent.

*Two Kraken 2 databases, for the interference edge.* Both contain all eleven community genomes and differ only in their confounders (Supplementary Section S3.2), and each resolves to species where the other assigns reads to a higher clade. Containment is not symmetric between them: `db_varA` violates the LCA property through its *Shigella* confounders on 12 of the 30 communities, and therefore the edge $\theta_c$ is measured on the communities where both sources are valid.

*Two Kraken 2 databases, for the fusion comparison.* The operators of Section 4 are compared on pairs of database variants across a panel of communities. This design makes the width ratio of the two sources vary across communities, and the exploratory analysis in Supplementary Section S4.2 suggests that the ratio is associated with the outcome. On a typical community about 95% of reads receive the same clade from both sources; the remaining reads are either nested, with one source assigning a higher clade than the other, or in conflict. Only nested reads depend on the phase (Eq. (11)).

*Kraken 2 with HUMAnN, for the joint frame.* The two sources constrain different axes instead of overlapping, the case addressed by Remark 2, and they are therefore reported separately. The functional side is described in Supplementary Section S3.6.

##### S3.4 What a classification benchmark would have supplied

A fusion benchmark in classification starts from components that shotgun metagenomics does not supply directly. Table S5 lists them, with what this evaluation used instead.

Table S5: What a classification benchmark supplies, and what this evaluation had to build instead.

| | Classification benchmark | This evaluation |
|---|---|---|
| Frame | a label set | a taxonomy, restricted to the observed taxa and reduced (Section 3.1) |
| Evidence | a score vector over labels | one clade per read, with no distribution attached |
| Sample | one feature vector | $6 \times 10^4$ to $10^6$ reads, which a profile summarises |
| Ground truth | a column | the genome each read came from, known only because the reads were simulated |
| Independence | distinct classifiers, treated as distinct evidence | the two classifiers may differ in algorithm and reference, but they read one library, so their errors are not independent |

#### S3.5 Levels of validation, and the resolution of the truth

**Levels of validation.** Results are reported at three levels, and each can establish something the others cannot. *Analytic and synthetic checks* use no reads. They verify the propositions and the $O(n)$ computation against brute force, and provide no information about data. *Synthetic communities* with known per-read origin are used for every endpoint of Section 5.3. They establish validity and sharpness under a controlled premise, including controlled violations of it (Section 5.1), but not behaviour under the error profile of a real library. *Circuit results* verify that an implementation reproduces the classical operator and report its cost; they do not establish anything about the operator itself. For that reason, circuits are scored by deviation from the closed form instead of by a containment test: containment is a property of the operator, already established classically, and a containment test on shot estimates would measure the sampling budget instead.

**Resolution of the truth.** One further limit is easy to overlook. A reference manifest records an assembly at the rank its curator chose, and a classifier may return a finer rank than that. When it does, the truth cannot decide the case: the assignment is neither confirmed nor refuted by a label that stops higher in the tree. This occurs once in our panel, at *Salmonella enterica*, which the taxonomy places at an internal node with a confounder beneath it. We handle it by restricting the scope, not by correction: the per-taxon measures of Section 5.3 run over the ten leaves that carry reads, as Section 5.1 states, and therefore no reported quantity is scored against a label the truth cannot resolve.

#### S3.6 The functional axis

**The functional frame.** UniRef is nested: every UniRef90 cluster lies in exactly one UniRef50 cluster. With unmapped reads at the root this gives a three-level tree,

$$\Omega_{\text{gene}} \supset \text{UniRef50 cluster} \supset \text{UniRef90 cluster},$$

to which we add an explicit leaf for non-coding and intergenic origin. The leaf is necessary. Without it a read from an intergenic region has no true value in the frame, the realised composition is undefined there, and the guarantee does not apply. Laminarity was checked rather than assumed, over every UniRef90 family appearing in the data, with no violations.

**Replacement of the functional assignment.** HUMAnN's default output distributes a read's abundance across the families it matches, weighted by alignment quality. This is a point redistribution, the functional-axis analogue of the reallocation that Section 3 avoids on the taxonomic axis: if one read is split across three families, no set is guaranteed to contain the true one and Proposition 1 does not apply. We therefore do not use `genefamilies.tsv`. Instead the hit set $H(r)$ is read from the intermediate alignments and

$$C_{\text{gene}}(r) = \begin{cases} \text{smallest UniRef node} & \\ \quad \text{containing } H(r), & H(r) \neq \emptyset, \\ \Omega_{\text{gene}}, & H(r) = \emptyset, \end{cases}$$

which is the lowest-common-ancestor rule of Definition 2 applied to the gene tree.

The change is substantive. A tool's default output is a point estimate because its users need one, and the conservative set required by the theory can be recovered only from an intermediate file that is not part of the tool's standard output. This is a general obstacle to putting belief functions on existing pipelines, and we report it as such.

**Ground truth and the endpoint used instead.** The true gene family of a read is the UniRef90 cluster of the coding sequence it came from, and we could not construct an absolute per-read gene ground truth that is both unbiased and of adequate coverage: the best of the three constructions we tried resolves 7.66% of coding sequences, because most accessions are not pangenome representatives, while the alternatives either tie-break arbitrarily among near-identical copies (Supplementary Section S3.7) or measure the distance between two UniRef releases. The endpoint on this axis is therefore the containment of the fused interval against the composition each source is itself consistent with, reported in Table S8 together with the fraction of the axis the statement covers. The violations reported there are scored against that per-source composition, not against an absolute truth. This is why Supplementary Section S4.3 can report HUMAnN violating containment on 22 to 179 propositions even though no absolute ground truth exists on this axis.

#### S3.7 Why the reference redundancy defeats a hierarchy

The vacuity of the functional assignment has a structural cause that is worth separating from the software. ChocoPhlAn pangenomes pool strains, and therefore a single gene appears many times: the *Escherichia coli* pangenome holds 215,827 centroids for a genome of roughly 4,300 genes, about fifty UniRef90 clusters per gene. These clusters represent the same gene, and where a gene name is available on both sides they agree: among the tied sets on which the question can be decided, 95.2% name one gene.

UniRef clusters sequences by identity, not by evidence, and near identical paralogs fall into different UniRef90 clusters with no shared UniRef50 parent. A read's ambiguity set therefore spreads across the tree instead of lying under a single node, and the conservative rule therefore assigns the read to the root. Of the tied sets, 96.5% span several UniRef50 clusters and 3.5% lie within one.

This also explains why replacing the hierarchy does not help. In addition to UniRef50, we tested three candidate hierarchies; by coverage of the families involved, they were Pfam 79.5%, EC 32.6% and eggNOG 13.7%. A family that cannot be mapped places the common ancestor at the root, and hence low coverage leads directly to vacuous assignments, and the ordering by coverage is not the ordering by database size: eggNOG is the largest of the three yet covers the least here, because the families in tied sets are not the ones it annotates. The main limitation is that 82% of the families in tied sets are TrEMBL or UniParc entries, which have no manual annotation to which a hierarchy could be attached.

### S4 Supporting tables for Section 6

#### S4.1 Validity: structural checks and localisation

Table S6 covers the two withheld genera that Table 2 does not, on the same design. Whole-profile coverage of the raw interval falls with depth on both, as the dagger indicates, because a single LCA-violating read is enough to violate containment at a clade whose belief equals its realised share, and more reads make such a read more likely. Corollary 3 gives a remedy when an upper bound on $\varepsilon$ is available; Appendix A.2 of the article explains why we do not estimate one.

**Structural checks.** Skipping the unary contraction of Appendix A.1 of the article leaves two distinct nodes carrying the same leaf set, and hence Eq. (1) assigns mass twice to one focal element and the profile is no longer well defined; this is the reduction hypothesis of Section 3.1, not a tuning choice. Reordering siblings left Bel, Pl and $\iota$ unchanged to $4.4 \times 10^{-16}$, confirming that none of the reported quantities depends on the arbitrary left–right order imposed by the depth-first traversal.

Table S6: The two withheld genera not shown in Table 2, same design and same averaging over three depths; columns as there, coverage *per taxon* being $\frac{1}{K}\sum_k P(p_k \in I_k)$ and coverage of the *whole profile* being $P(p_k \in I_k\ \forall k)$. *Bifidobacterium* repeats the pattern of *Bacteroides*: the evidential interval widens and holds its coverage, every probabilistic method retains its width and loses all of its coverage. *Escherichia* is the exception, and it shows the mechanism. There the evidential interval also fails, because reads from the withheld genus are assigned to *Shigella* instead of the parent clade, and therefore the assigned box no longer contains the true taxon and the premise of Proposition 1 is violated at the read level.

| Method | per taxon | **whole profile** | width | IS |
| --- | --- | --- | --- | --- |
| *Escherichia* withheld | | | | |
| **Bel–Pl (assignment)** | 0.839 | **0.040** | 0.1672 | 0.208 |
| **Bel–Pl $\oplus$ binomial** | 0.927 | **0.400**[†] | 0.1796 | 0.202 |
| Bootstrap over reads | 0.738 | **0.000** | 0.0083 | 0.787 |
| Dirichlet posterior (Kraken) | 0.075 | **0.000** | 0.0116 | 1.677 |
| Dirichlet posterior (Bracken) | 0.180 | **0.000** | 0.0101 | 1.211 |
| Multiple imputation (Bracken) | 0.172 | **0.000** | 0.0090 | 1.232 |
| Multiple imputation (uniform) | 0.217 | **0.000** | 0.0096 | 0.894 |
| *Bifidobacterium* withheld | | | | |
| **Bel–Pl (assignment)** | 0.935 | **0.557**[†] | 0.1763 | 0.201 |
| **Bel–Pl $\oplus$ binomial** | 0.992 | **0.985** | 0.1887 | 0.212 |
| Bootstrap over reads | 0.706 | **0.000** | 0.0083 | 0.748 |
| Dirichlet posterior (Kraken) | 0.089 | **0.000** | 0.0115 | 1.575 |
| Dirichlet posterior (Bracken) | 0.181 | **0.000** | 0.0102 | 1.178 |
| Multiple imputation (Bracken) | 0.173 | **0.000** | 0.0090 | 1.200 |
| Multiple imputation (uniform) | 0.228 | **0.000** | 0.0097 | 0.826 |

[†]Whole-profile coverage changes by more than 0.25 across the three depths, from $2{\times}10^3$ to $2{\times}10^5$ reads: Bel–Pl (assignment) on *Bifidobacterium* moves from 0.760 to 0.427, and Bel–Pl $\oplus$ binomial on *Escherichia* from 0.748 to 0.125.

#### S4.2 The conflict diagnostic of interval intersection

Section 6.3 compares interval intersection with the read-level intersection. Here we report three measurements that are not shown there: when interval intersection helps and how much coverage it loses, what the empty-intersection rate of Corollary 3 bounds (a read-level quantity, since it needs the two boxes of one read), and how often the per-clade conflict test of Definition 4 misses an empty credal set.

**Benefit and cost of interval intersection.** The operator improves on both sources only where their intervals overlap without nesting, and two designs separate the two regimes. Two operating points of one profiler gave nested intervals in 99 of 100 trials; therefore, the intersection returned the tighter source and added nothing. Two classifiers constructed to have disjoint blind spots gave strictly narrower intervals across 1,487 clades, with containment 1.0, and there the read-level intersection was narrower still in every trial.

Table S7 reports the results on the database pair of Table 4. The operator is narrower than the sharper source on every community, yet its coverage matches source $A$ exactly at both sample sizes, and the per-clade conflict test is triggered on only one of the 30 communities; most failures are therefore not detected by the operator's own diagnostic. Scored by the win criterion of Table 4, it has 18 wins, against 16 for the read-level rule at $c = 1$, which also uses no ground truth, and 17 at the oracle phase $c^*$; Section 6.3 reports the last two numbers together with the coverage that qualifies them. The operator is not included in Table 4 because it returns $(L, U)$, not a mass function, and is therefore not a member of the family for which the level claim is made.

Table S7: Clade-wise interval intersection on the communities and sources of Table 4. Columns as there, except that the operator returns $(L, U)$, not a mass function, so it has no phase setting and is not included in that table. Read-level rows are repeated from Table 4 for comparison; $c^*$ is selected with ground truth, $c = 1$ is not.

| | $n = 20$ | $n = 30$ |
| --- | --- | --- |
| whole-profile coverage | 0.700 | 0.600 |
| source $A$, for comparison | 0.700 | 0.600 |
| source $B$, for comparison | 1.000 | 1.000 |
| read-level, $c = 1$, for comparison | 0.800 | 0.867 |
| width | 0.0014 | 0.0014 |
| vs. sharper source (median) | $-14.56\%$ | $-14.83\%$ |
| range over communities | $[-32, -9]$ | $[-32, -5]$ |
| wins (criterion of Table 4) | 14/20 | 18/30 |
| read-level, $c = 1$, for comparison | 14/20 | 16/30 |
| read-level, $c = c^*$ (oracle), for comparison | 15/20 | 17/30 |
| communities with $L > U$ somewhere | 0/20 | 1/30 |

The read-level interval is not nested inside $(L, U)$ on any of the 30 communities and is wider on all of them. This is the case excluded by the hypothesis of Remark 4. On this pair, source $A$'s *Shigella* confounders produce reads whose two boxes are disjoint; Eq. (10) reassigns those reads to their lowest common ancestor, and these reassignments widen the read-level interval exactly where $(L, U)$ adopts $A$'s assignment. With classifiers whose blind spots are disjoint and whose assignments never conflict, the remark gives the opposite order, as in the 120 trials of Section 6.3. Because the read-level profile is a mass function, a phase can be applied to it; no phase can be applied to $(L, U)$.

**What the empty-intersection rate bounds.** The rate bounds $\varepsilon_1 + \varepsilon_2$, not either rate separately. Its ratio to that sum was 0.552, 0.544, 0.401 and 0.320 at dropout 0.10 to 0.50, while its ratio to $\max(\varepsilon_1, \varepsilon_2)$ reached 1.093. A lower bound on the maximum could not exceed one, and therefore the measurement identifies which quantity the diagnostic actually constrains.

**The per-clade conflict test is incomplete, and the tightening repairs it.** Checked against a linear-programming oracle over 800 random pairs on each of three frames, credal sets were empty in 702, 767 and 773 pairs, and the naive per-clade test of Definition 4 missed 7, 22 and 46 of those, or 1.0%, 2.9% and 6.0%. The reachability tightening of Supplementary Section S1.1 missed none and raised no false alarm. The miss rate grows with frame size, and hence the incompleteness is not a small-frame artefact.

**Effect of the continuous parameter, community by community.** Table 4 reports the pair-level phase at $c^*$ and the read-level intersection separately; Fig. S1 shows the sweep those two entries summarise, on the four communities where they differ. Width decreases monotonically in $c$ on every community, as Eq. (11) implies: raising $c$ moves mass from each coarse box to the fine box inside it. The sweep is therefore also an implementation check that needs no ground truth. With ground truth, the crosses mark the phases at which containment fails. On these four communities the first failure occurs below $c = 1$; the operator is therefore set to $c^*$, which gives an interval that still contains the truth. The read-level intersection, which is the phase at $c = 1$ (Lemma 2), not the clade-wise operator of Appendix A.4 of the article, has no intermediate setting.

The width cost of setting $c$ below 1 varied across the four communities. On community 19 the cost was small: the read-level interval was 30.6% narrower than the sharper source and

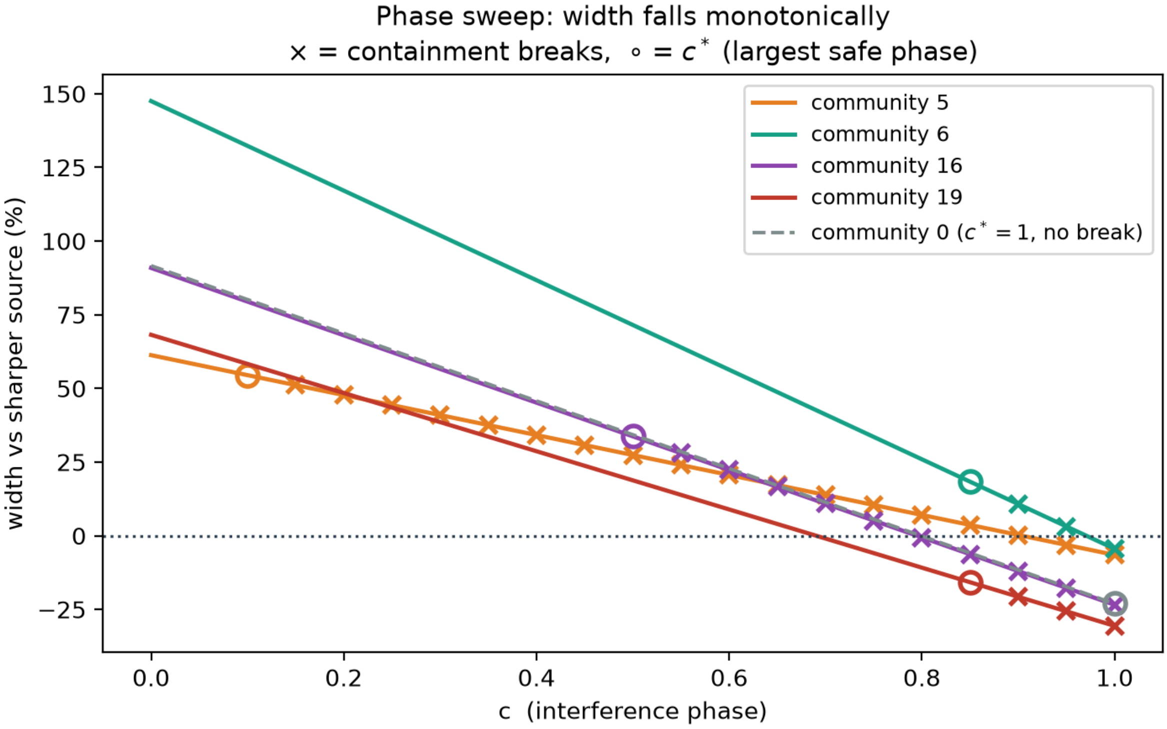


Figure S1: Width of the pair-level interval against the interference phase $c$, relative to the sharper of the two sources, on the four communities of Table 4 where $c^* < 1$, with community 0 ($c^* = 1$) drawn dashed for contrast. Crosses mark phases at which containment fails; circles mark $c^*$, the largest phase that preserves it. Width is monotone in $c$ on every curve, as Eq. (11) implies, whether or not the truth is known; where a curve crosses zero, the operator becomes narrower than either source.

violated containment, whereas $c^* = 0.85$ remained 15.8% narrower and preserved it. On the other three, the interval at $c^*$ was 54.5%, 18.3% and 33.7% *wider* than the sharper source, whereas the read-level intervals were 6.5%, 4.5% and 23.4% narrower but violated containment. At $c^*$, containment is therefore preserved at the expense of width, by an amount that depends on the data, and the coverage column of Table 4 summarises this trade-off over all 30 communities.

**Clade-wise interval intersection against the read-level rule.** The level claim of Section 6.3 concerns rules that return a mass function, and clade-wise interval intersection [1] is therefore compared here, using the results of Table S7. The interval is narrower than the sharper source on all 30 communities (median 14.8%), but whole-profile coverage at $n = 30$ is 0.600, exactly matching source $A$. This equality is structural: source $B$ preserves containment on every community, and since $L \geq \mathrm{Bel}_A$ and $U \leq \mathrm{Pl}_A$ at every clade, any clade where $A$ misses $p$ is also missed by $[L, U]$; where both sources are valid, Remark 1 applies.

The win count of 18 does not show where the losses occur. On the other 12 communities, $[L, U]$ excludes the realised composition, yet its per-clade conflict test triggers on only one (Table S7), and therefore without ground truth the 12 failures cannot be identified. The truth-free read-level rule fails on 4. The difference follows from Remark 4: if an *E. coli* read is placed by $A$ in *Shigella* (Supplementary Section S3.2) and by $B$ in *Escherichia*, their boxes are disjoint, and therefore Eq. (10) reassigns that read to its lowest common ancestor; clade-wise intervals cannot localise the error and instead adopt $A$'s belief in *Shigella*. The same reassignment makes the read-level interval wider than $[L, U]$ (not nested) on these communities. The 4 read-level failures arise when the finer box is wrong without conflicting with the other source, or when both sources are wrong; only a phase below 1 can address these. At $c^*$ coverage is 1.000, at the width cost reported above.

The difference between the width and vs. sharper columns of Table 4 reflects the dispersion of relative widths around their median. For $n = 30$, the pair-level phase has the same mean width as source $B$ (to four decimals) but a median 2.56% lower, because community-level relative widths range from $-23.1\%$ to $+54.5\%$. A few communities with much wider intervals raise the mean but have little effect on the median. The three worst cases are the communities in which $c^*$ is farthest below 1, where preserving containment requires a more conservative phase and gives intervals wider than the sharper source. We therefore report both statistics: the median describes a typical community, and the mean includes the width cost of preserving containment. For the same reason, we state the result as a trend across strata of a quantity measurable before fusion, not as an average improvement.

The last two rows of Table 4 ($c = c^*$ and $c = 1$) show what the continuous parameter adds beyond its endpoint. The two differ only when $c = 1$ would violate containment: the phase is then reduced to the largest admissible $c$, whereas read-level intersection has no such parameter. This reduction occurred on four communities and accounts for the difference in coverage: the phase at $c^*$ reached 1.000 at both sample sizes, whereas read-level intersection reached 0.800 and 0.867, while being only 0.0001 narrower on average. The continuous parameter therefore mainly improves coverage, not width. In three of the four communities, the reduction is large enough that the interval at $c^*$ is wider than the sharper source, as reported above.

The benefit of the phase appears to depend on a quantity available before fusion. When we stratified communities by the width ratio of the two sources, which can be computed from the profiles alone, the win rate decreased monotonically across four strata: 8/10 for ratios $< 3\times$, 6/8 for 3–5$\times$, 3/6 for 5–8$\times$, and 0/6 for $\geq 8\times$ (Cochran–Armitage $z = -3.126$, $p = 0.0018$; the strata were not fixed in advance, and the analysis is exploratory). With a split at $5\times$, the operator won on 14 of 18 communities below the threshold ($p = 0.0309$, sign test) but on only 3 of 12 above it. For profile-level fusion, Proposition 4 excludes any gain when one source is more than three times wider than the other. The pair-level operator is not subject to that bound, and in these data its win rate fell mainly above a ratio of $5\times$. A regression of relative width on log(ratio) was not significant ($R^2 = 0.097$, $t = 1.74$), and the threshold is therefore based on the ordered stratification only.

Across sample sizes, two patterns in Table 4 were stable and one was not. The coverage pattern and the ordering by level were the same at $n = 20$ and $n = 30$: no profile-level rule that returns a mass function dominated on either criterion, whereas two of the three pair-level operators dominated on both. The win rate was not stable (15/20 at $n = 20$, 17/30 at $n = 30$), because the ten added communities extend the range of width ratios sampled, including more high-ratio communities, in which wins were rare.

#### S4.3 Intervals on the product frame

This subsection supports Section 6.5, which describes what can be stated on the product frame Taxon $\times$ Gene; here we report the intervals themselves. Table S8 evaluates the 15 communities over nested domains, each keeping the propositions supported by at least a given number of reads, because a proposition supported by one or two reads is decided by a single assignment, and studies draw conclusions from propositions with higher support.

**Effect of the continuous parameter on the product frame.** On every thresholded domain, whole-profile coverage was 1.000 at $c^*$ and 0.867 to 0.933 for read-level intersection at $c = 1$; the width at $c^*$ was 1.4% to 2.8% above that of the sharper source, against about 35% above for Kraken 2 alone. This is the same trade-off as on the taxonomic axis (Table 4), on a frame where the two operators no longer coincide (Section 6.5). On the 300 most frequent propositions $c^* = 1$ in all 15 communities, and therefore the phase and the intersection coincide,

Table S8: The product frame Taxon × Gene on 15 communities of 60,000 reads, fusing Kraken 2 with HUMAnN 3.9. A proposition is a (clade, gene) pair. Therefore, whole-profile coverage is the fraction of communities in which $[\mathrm{Bel}, \mathrm{Pl}]$ contains the true mass of every pair in the domain. Rows are nested domains, each keeping the propositions supported by at least that many reads; the three size columns are means over the 15 communities, which differ in how many genes their reads reach.

| | domain size (mean) | | | width, sources | | **whole-profile** | | width vs. sharper | |
|---|---|---|---|---|---|---|---|---|---|
| Domain | props | clades | genes | Kraken | HUMAnN | $c = c^*$ | $c = 1$ | $c = c^*$ | $c = 1$ |
| all propositions | 38,947 | 42 | 3,175 | 0.518 | 0.372 | **0.333** | 0.000 | +20.09% | -0.28% |
| $\geq 10$ reads | 3,449 | 40 | 406 | 0.662 | 0.486 | **1.000** | 0.867 | +2.77% | -0.17% |
| $\geq 13$ reads | 2,060 | 40 | 255 | 0.669 | 0.493 | **1.000** | 0.867 | +2.78% | -0.17% |
| $\geq 20$ reads | 818 | 39 | 106 | 0.660 | 0.487 | **1.000** | 0.933 | +1.43% | -0.19% |
| 300 most frequent | 300 | 37 | 45 | 0.637 | 0.471 | 1.000 | 1.000 | -0.20% | -0.20% |

$c^*$ is the largest phase no less containment-preserving than the sharper source. HUMAnN leaves the gene coordinate vacuous on 73.4% of reads (Supplementary Section S3.6).

and both are 0.20% narrower than HUMAnN at coverage 1.000. The width margins on this frame depend on how often HUMAnN assigns a read to a gene family, which it does for 26.6% of reads.

**The unthresholded domain.** The first row measures a different quantity and is discussed separately. There every proposition counts, including those carried by a single read, and whole-profile coverage requires all 38,947 to hold at once. HUMAnN's own intervals miss 61.7 of them on average, so $c^* = 0$ in all 15 communities: no read is refined beyond what both inputs support, and coverage is 0.333. The general observation is that the LCA property (Definition 2) on each axis separately does not imply it on the product, since a read can be right about its taxon and right about its gene and still be wrong about the pair. For this reason Proposition 6 is stated for an arbitrary frame, and its bound held for every joint proposition in every community.

#### S4.4 The circuit on the product frame

Table S9 repeats the checks of Table 6 on the product frame Taxon × Gene of the 300-proposition domain of Table S8, and reports the measured content of Proposition 9. Three details of the construction affect how the numbers should be interpreted.

The leaf register is indexed taxon-major, and therefore a single-taxon box is a contiguous interval and a single-gene box is a stride-spaced set. This asymmetry follows from the sources, not from a modelling choice: Kraken 2 constrains the taxon and never the gene, and therefore most boxes that occur are contiguous under this indexing. Under the opposite ordering, the gate budget would be set by the gene axis instead. The 21.37% of pairs whose coarse box is not an interval add to the cost: each is decomposed into sub-boxes, and each sub-box requires its own circuit, and therefore the measured cost below is the cost of the contiguous branch alone and the stride-spaced branch would add to it.

The gene axis is padded from 38 to a stride of 64 so that a box's lower endpoint is a multiple of a power of two, so that the clade state can be prepared by the interval construction of Supplementary Section S2.4 without multi-controlled gates. The padding has a cost: it lowers the overlap of the pairs in the circuit from $k = 0.162$ to $k = 0.125$ and therefore adds one amplification round. We report the padded figure because it is the one that applies to the circuit.

Finally, the last branch of Table S9 resolves to a single box shape, not a range, and therefore, unlike Table 6, the residual is verified at one value of $k$ repeated at twelve positions. This follows

Table S9: The same circuit checks as Table 6, now on the product frame Taxon × Gene of the 300-proposition domain: 18 taxa and 38 genes, padded to 1,152 leaves in 11 register qubits. **These are noiseless statevector simulations in Qiskit Aer, not executions on quantum hardware.** The lower block is the measured content of Proposition 9 and classifies all 16,125 box pairs of the domain. The two degenerate branches, $k = 1$ and not nested, do not depend on $c$ and are added classically; the other two require gates.

| Measured on the circuit | Closed form | Max. error |
| --- | --- | --- |
| $k$ read from the post-selection rate | $\sqrt{\lvert F\rvert/\lvert C\rvert}$, Eq. (13) | $4.4 \times 10^{-16}$ |
| phase-matched schedule, $2{\times}2$ model | $w = 1$ | 0 |
| phase-matched schedule, full circuit | the $2{\times}2$ model | $7.2 \times 10^{-13}$ |
| *Proposition 9 on the* 16,125 *pairs* | | share |
| $k = 1$: the two boxes coincide | no phase can act (Prop. 9(ii)) | 72.74% |
| the coarse box is not an interval | no single $S_F$ reflection; decomposes into sub-boxes | 21.37% |
| the fine box is not inside the coarse one | $\langle F_A \vert F_B \rangle$ is not $\sqrt{\lvert F\rvert/\lvert C\rvert}$ | 2.47% |
| $0 < k < 1$ and nested | **the circuit runs** | 3.42% |

The last branch resolves to a single box shape, $|F| = 1$ inside $|C| = 64$, realised at 12 positions of the frame, so, unlike Table 6, this is one circuit verified at twelve positions, not a range of $k$. It requires $\tau = 6$ rounds, 73,625 CZ and depth 154,724–155,205 transpiled to the IBM native basis ($\sqrt{X}$, $R_Z$, CZ) over a linear nearest-neighbour coupling map, which is more restrictive than current devices and therefore gives an upper bound on the routing overhead.

from the two previous paragraphs: with the gene axis padded to a stride, every single-gene box is one leaf and every single-taxon box is 64, and therefore Kraken 2 and HUMAnN produce no intermediate nesting. A domain whose sources constrained the gene axis at more than one granularity would test more of the schedule; we have not measured such a domain.

**Determinants of the schedule length.** Figure S2 shows the quantity behind the statement in Section 6.5 that no gene family needs more than two rounds. A family present in $s$ taxa gives a coarse box $s$ times the fine one, and hence $k = 1/\sqrt{s}$ and $\tau^*$ follows from Eq. (16); the distribution of $s$ is therefore the distribution of circuit depth. It is skewed: 36.0% of the 4,341 families are present in one taxon, for which $k = 1$ and no phase is needed (Proposition 9), 89.7% need at most one round, and the core families present in all ten taxa, such as *rpsL* and *zwf*, have $k = 0.316$ and $\tau^* = 1.9$. No family therefore needs more than two rounds. Because $s$ is a property of the pangenomes and not of the number of leaves, adding gene families to the frame does not lengthen the schedule beyond two rounds as long as the set of taxa is unchanged.

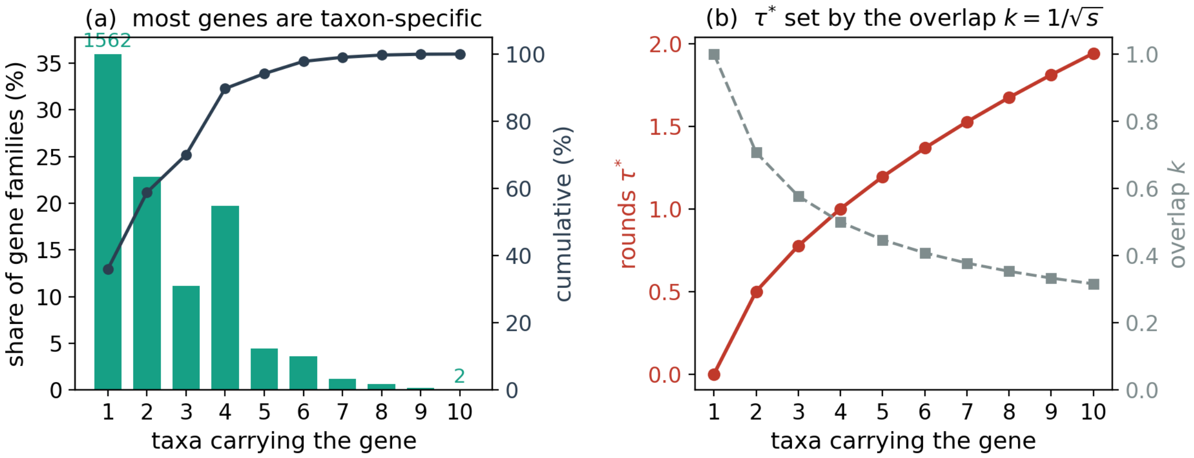


Figure S2: The number of taxa that contain a gene family determines the number of amplification rounds it needs. (a) The 4,341 families of the 15 communities, by the number of taxa in whose true reads they are present, with the cumulative share on the right axis. (b) A family present in $s$ taxa gives a coarse box $s$ times the fine one, and hence $k = 1/\sqrt{s}$ by Eq. (13) and $\tau^*$ follows from Eq. (16); the two curves are one quantity read in opposite directions.


[5] T. J. Yoder, G. H. Low, and I. L. Chuang, Fixed-point quantum search with an optimal number of queries, Phys. Rev. Lett. 113 (2014) 210501. doi:10.1103/PhysRevLett.113.210501.

[6] X. Gao and L. Pan, An information fusion model of mutual influence between focal elements: a perspective on interference effects in Dempster–Shafer evidence theory, Inf. Fusion 124 (2025) 103286. doi:10.1016/j.inffus.2025.103286.
